# APOE4 and α-synuclein fibrils drive epigenomic and transcriptomic dysregulation of neuron–astrocyte metabolic and synaptic coupling in the hippocampus

**DOI:** 10.64898/2026.12.26.776901

**Authors:** Iris Grgurina, Stephanie Le Gras, Isabel Paiva, Johanne Gambi, Anaelle Burgard, Brigitte Cosquer, Damien Plassard, Gaetan Ternier, Soki Bradel Ngonza Nito, Chantal Mathis, Pierre-Eric Lutz, Sarah Marzi, Ronald Melki, Paolo Giacobini, Karine Merienne, Anne-Laurence Boutillier

**Author notes:** Co-corresponding authors: Iris Grgurina and Anne-Laurence Boutillier.

## Abstract

The APOE4 allele is the major genetic risk factor for Alzheimer’s disease and dementia with Lewy bodies (DLB). How APOE4 drives cell type-specific alterations across the neuron-astrocyte axis in DLB remains poorly understood. Here, transcriptomic and epigenomic profiling (H3K27ac, H3K9ac, H3K27me3) of hippocampal astrocytes and neurons from humanized APOE3 and APOE4 knock-in mice revealed a progressive, non-cell-autonomous cascade in response to α-synuclein fibril challenge. While APOE3 astrocytes engaged adaptive bioenergetic and autophagic responses to α-synuclein fibril exposure, APOE4 astrocytes exhibited prominent metabolic dysfunction, increased chemokine expression and an aberrant pro-excitatory glutamatergic phenotype. Driven by impaired astrocytic lipid supply, APOE4 neurons engaged an energetically costly upregulation of *de novo* cholesterol biosynthesis genes that collapsed under α-synuclein fibril challenge. In the context of α-synuclein pathology, mature synaptic loci exhibited pronounced H3K27ac loss in APOE4 neurons, alongside widespread heterochromatin erosion. This was marked by H3K27me3 depletion with concomitant H3K27ac selective gain at genes involved in neuronal development, structural organization and excitability – directly driving their transcriptional reactivation. Together, these data demonstrate how interconnected astrocytic and neuronal metabolic dysfunction, including that of early cholesterol biosynthesis, converges on chromatin remodelling at developmental and excitability-related genomic regions, highlighting a novel mechanism through which APOE4 fuels hippocampal vulnerability.

**Graphical abstract:** 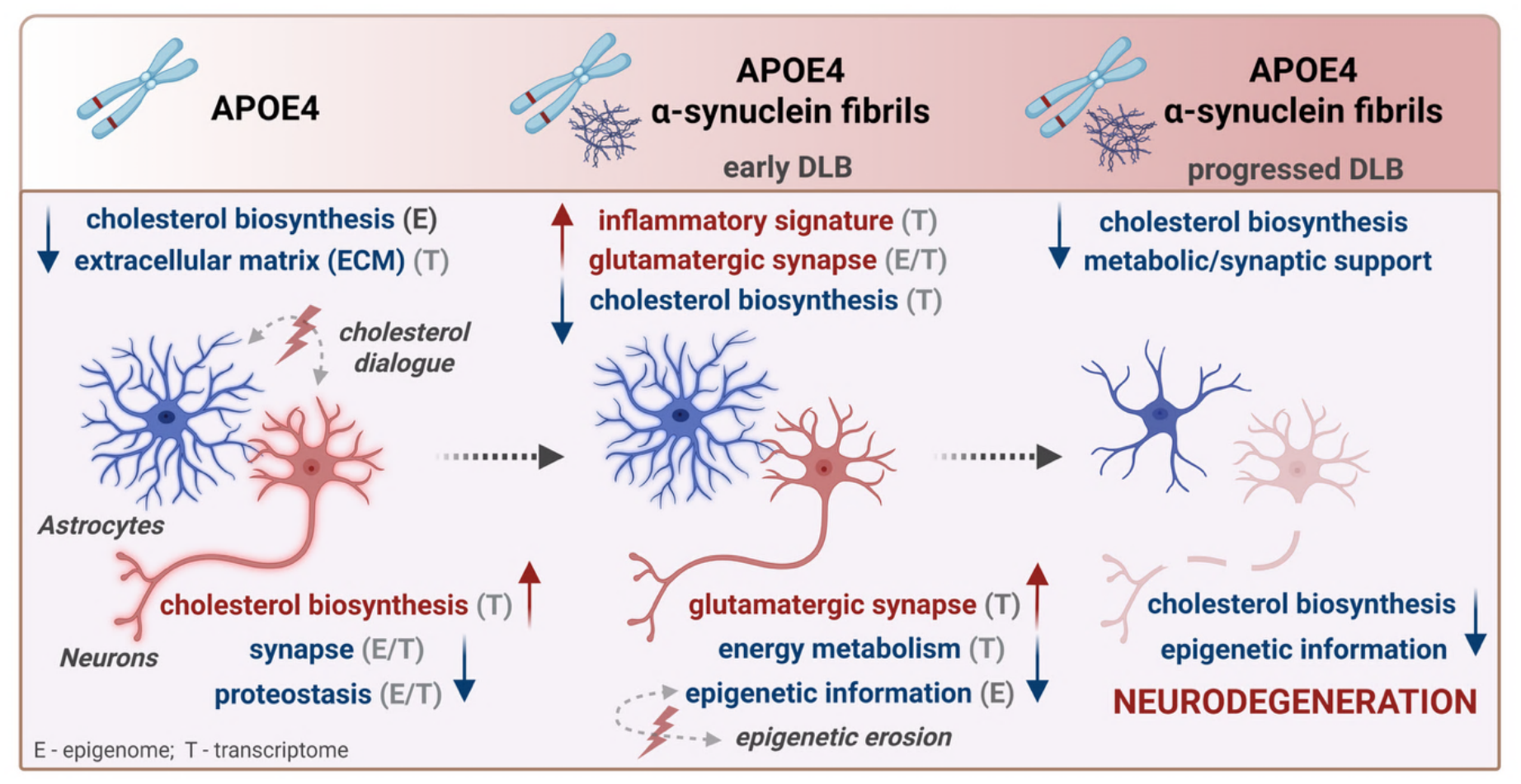

- APOE4 cell type-specific epigenomic and transcriptomic signatures in the hippocampus
- APOE4 alters neuron-astrocyte cholesterol axis
- Euchromatinization and activation of glutamatergic genes in APOE4 astrocytes in DLB
- Loss of epigenetic information in APOE4 neurons in DLB

## Introduction

Dementia with Lewy bodies (DLB) is the second most prevalent neurocognitive pathology following Alzheimer’s disease (AD)^1^, with higher incidence reported in men^2–4^. Clinically, DLB lies at the intersection of AD and Parkinson’s disease (PD), presenting with both cognitive and motor impairments, with cognitive impairment being a defining feature of the diagnosis^5^. The neuropathological hallmarks of DLB are Lewy bodies and neurites, aberrant inclusions of the α-synuclein protein^6^, following a diffuse pattern across the brain^7^. Besides the clinical manifestation of dementia, sporadic AD and DLB also share a common genetic risk factor – the ε4 allele of the apolipoprotein E gene (APOE4)^8–12^, which confers up to a 15-fold increase in AD risk and up to a 6-fold increase in DLB risk in homozygous carriers^13,14^. While APOE4 is the strongest risk factor for sporadic AD, the ε3 variant of the gene is considered risk neutral and ε2 neuroprotective^15^, whereas the APOE2 variant confers protection^14^. APOE is the major constituent of apolipoprotein particles, playing a key role in intercellular cholesterol transport and lipid homeostasis in the central nervous system (CNS)^16^. Besides this primary role, APOE also contributes to other cellular functions – such as preservation of blood-brain barrier (BBB) and synaptic integrity, inflammation and energy metabolism^17^. In the CNS APOE is principally expressed in astrocytes^18^, with selective upregulation by microglia and neurons under compromised homeostatic conditions^19,20^. Even though the exact mechanisms through which APOE4 promotes neurodegeneration remain elusive, consistent reports show reduced cholesterol transport efficiency of APOE4-containing lipoprotein particles^21,22^, a particularly relevant feature given that astrocytes are the primary cholesterol producers in the mature brain. However, the exact impact of this impairment on neuron-astrocyte cholesterol coupling and individual rates of cholesterol synthesis and export remains inconclusive^23–26^.

Li and colleagues^27^ demonstrated that astrocytic APOE can reprogram neuronal cholesterol metabolism and histone-acetylation mediated memory, an ability compromised in APOE4 carriers. Epigenetic modifications, including histone-acetylation, regulate both basal gene expression that is essential for cell-type identity and function, as well as dynamic chromatin changes following neuronal activity that are underlying synaptic integrity and degeneration^28^. Histone acetylation has also been widely implicated in AD-related cognitive decline^29–31^. In particular, H3K27ac, which marks active enhancers and promoters, has been found to be dysregulated in brains of individuals with AD^32–34^. Cell type-specific and single-cell approaches have highlighted the relevance of cellular heterogeneity and underlying regulatory mechanisms that become compromised in neuropathological environments^35–38^. Recently, widespread chromatin compartmentalization deficits and cellular identity loss, stemming from epigenomic erosion, have been reported in AD individuals relative to disease progression and across various cell types – including oligodendrocytes, microglia, excitatory and inhibitory neurons^39,40^.

Despite recent advances, the cell type-specific transcriptomic, and particularly epigenomic, effects of APOE4 and their contribution to disease onset and progression remain incompletely understood. Thus far, research on APOE genotype-dependent molecular profiles has focused predominantly on AD, with an increasing number of studies characterizing transcriptomic alterations across distinct cell populations^20,39,41–45^. However, relatively few studies have explored their associated epigenomic profiles or specifically focused on the hippocampus (HC). By comparison, studies investigating the molecular consequences of APOE4 in DLB are considerably scarcer. Transcriptomic and epigenomic studies are limited^46,47^, with only two having examined the genome-wide transcriptomic effect of APOE4 genotype in the context of α-synuclein pathology in vivo^48,49^. Neither, however, addressed the HC or concomitant epigenomic alterations.

To address these questions, we first show that human α-synuclein–expressing mice exhibit greater hippocampal dysfunction on an APOE4 versus APOE3 background, establishing APOE4 as an aggravating factor in α-synuclein–associated hippocampal vulnerability. Second, we adopted a more controlled experimental approach to dissect APOE4–α-synuclein interactions, using a APOE4 knock-in (KI) mouse model subjected to bilateral hippocampal injections of PBS or pathological α-synuclein fibrils (FIB), latter eliciting pathological features characteristic of DLB. Our results reveal that APOE4 alone disrupts the epigenomic and transcriptomic regulation of neuron–astrocyte cholesterol crosstalk, alongside a cell-autonomous elevation in neuronal cholesterol biosynthesis that may have broader consequences for long-term neuronal homeostasis and disease progression. In a DLB-like pathological context, the combined effects of APOE4 and α-synuclein fibrils were more pronounced than those of APOE4 alone, with energy metabolism and glutamatergic synapse pathways predominantly dysregulated in both astrocytes and neurons. Notably, APOE4 was associated with chromatin alterations and neuronal identity/excitability signatures in response to α-synuclein fibrils. Concomitantly, astrocytes exhibited marked epigenomic and transcriptomic shifts towards a glutamatergic phenotype, potentially contributing to maladaptive excitatory states within hippocampal circuitry in synucleinopathy. Overall, our study identifies cell type-specific epigenomic and transcriptomic mechanisms that may underlie APOE4–mediated hippocampal vulnerability and DLB pathogenesis.

## Methods

### Animals

Hemizygous mThy1-hSNCA mice (herein the SNCA model) were obtained from the Jackson Laboratory (C57BL/6 N-*Slc4a7^Tg (Thy1–SNCA)12Mjff^*/J, strain #016936) and had been previously phenotyped by our group^50^. APOE3 KI (B6. Cg-Apoe*^em^*^2*(APOE*)*^ *^Adiuj^*/J, strain #029018) and APOE4 KI (B6(SJL)-Apoe*^tm^*^1.1*(APOE*4)*^ *^Adiuj^*/J, strain #027894) animals, herein APOE3 and APOE4, were also sourced from the Jackson Laboratory and bred to establish homozygous lines. Heterozygous SNCA males were crossed with homozygous APOE3 or APOE4 KI females to generate male animals carrying a single humanized SNCA allele on either homozygous APOE3 (herein the APOE3/SNCA model) or APOE4 (herein the APOE4/SNCA model) background. Genotypes were validated by PCR, using ear-skin DNA and primers listed in Table 1. Mice were housed with a 12h light cycle, regulated temperature (23°C ± 1°C) and humidity (50% ± 10%), food and drink ad libitum and constant background noise (50 dB). All animal experimentation carried out in this study was in strict compliance with current European directives (EU Directive 2010/63/UE–French Act Rural Code R 214-87 to 126, laboratory authorization No. E67-482-13) and was approved by local ethics committee (CREMEAS) and French Research Ministry.

**Table 1.**
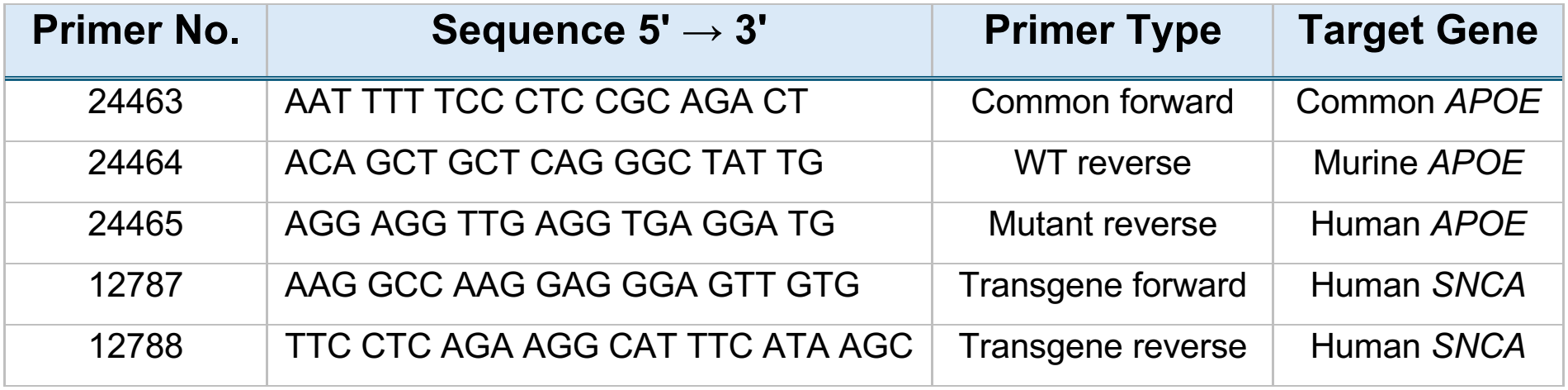
List of primer sequences (Jackson Laboratory) used for genotyping experimental models in the study.

### Behavioural testing

To phenotype the newly generated APOE-SNCA models, 12- to 14-month-old male mice of APOE3/SNCA, APOE4/SNCA and APOE3 KI genotypes, latter serving as a control, were subjected to a battery of behavioural tests assessing episodic-like memory with object-based tasks and spatial reference memory using the Morris Water Maze (MWM) paradigm. The same testing parameters were applied as previously described by our group for the phenotyping of the SNCA model^50^. Briefly, the episodic-like memory–assessing tasks are based on the rodent’s spontaneous tendency to preferentially explore a new object (Novel Object Recognition; NOR), a familiar object displaced to a new location (Object Location; OL), or a familiar object in a location previously occupied by a different object (Object-in-Place; OiP). A day prior to testing, animals underwent a 15-minute habituation trial during which they were allowed to explore the empty open-field arena in which the testing took place. The object-based tests were conducted in a serial manner beginning with NOR, followed by OiP and concluding with OL – each spanning two days. A total of 36 animals, n=12/per genotype, were subjected to each task. The MWM task relies on animals’ aversion to cold water (21 °C ± 1 °C), driving their motivation to avert it by finding the hidden platform in an open-field circular tank divided into four virtual quadrants – North-East (NE), North-West (NW), South-West (SW) and South-East (SE). During the five-day acquisition, with four discrete learning trials per day, an automated hydraulic platform is hidden in the target SE quadrant, and the animals are encouraged to locate it relying on distal spatial cues surrounding the tank. Recent long-term memory was tested 24h following the fourth day, while remote long-term memory was tested 21 days after the fifth day of acquisition. An automated animal tracking system (Any-Maze, UgoBasile) was used to record, analyse and visualize the acquired data.

### Stereotaxic surgery

Homozygous APOE3 and APOE4 males, 3–4 months of age, were injected with either fragmented wild-type murine α-synuclein preformed fibrils (FIB) or phosphate-buffered saline (PBS) as injection control. The study design resulted in four experimental groups: APOE3 PBS, APOE4 PBS, APOE3 FIB and APOE4 FIB. Injections were performed bilaterally in the hippocampi (anteroposterior +2.1 mm, mediolateral ±1.9 mm, and dorsoventral −2.1 mm), introducing 1 μl of fibril or PBS solution at 2 μg/μL per hemisphere at a rate of 0.4 μl/min. The syringe (2 μl, Hamilton® Neuros™) was held in place for 150s following injection, then raised 0.2 mm and left in place for another 150s before being withdrawn from the parenchyma. The preformed fibrils used throughout this study were assembled de novo from recombinant murine wild-type α-synuclein, as described in greater detail elsewhere^51,52^. Mice undergoing surgery were anesthetized with Isoflurane (IsoFlo^®^, Zoetis France; 3% for induction and 1.5% for maintenance), the scalp was disinfected with 70% ethanol, and local aesthetic (Xylovet^®^, Ceva Santé Animale) and analgesic (Métacam^®^, Boehringer Ingelheim; 0,002 μl/g) were subcutaneously administered. Injected animals were sacrificed 2 months post-injection (p.i) by either cervical dislocation followed by brain dissection, or by intracardiac perfusion followed by brain fixation. A total of five stereotaxic cohorts were generated for this study, with 6-8 animals per experimental group within each.

### iDISCO+ whole-mount brain immunolabeling and imaging

Whole brains of APOE animals strereotaxically injected with either PBS or α-synuclein FIB (APOE4 PBS n=1; APOE3 FIB and APOE4 FIB n=2) were dissected following tissue perfusion 2 months p.i, postfixed in 4% PFA and stored in 70% ethanol until further processing. An adapted iDISCO+ protocol from Renier and colleagues^53^ was used for this study (Dr. Paolo Giacobini group; Lille Neuroscience & Cognition). Briefly, the samples were dehydrated in increasing concentrations of ethanol in PBS (70%, 75%, 80%, 90%, and twice 100% ethanol, 1h each) and incubated in a mixture of dichloromethane and ethanol under agitation (4°C; overnight). They were bleached in hydrogen peroxide and rehydrated through incubation in decreasing concentrations of ethanol in PBS (100%, 80%, 60%, 40%, 20%, and twice PBS, 1h each). Samples were transferred to a PBS-based blocking solution (PBS-GT) containing primary antibody against phosphorylated (pS129) α-synuclein (1:2000 dilution; Abcam, Ab51253) (37 °C, two weeks), followed with fluorescently labelled secondary antibody Alexa Fluor 647 donkey anti-mouse IgG (1:500 dilution; Invitrogen, A-31571) (37 °C, five days). Finally, the clearing step was carried out through incubation in benzyl ether (Sigma-Aldrich, #108014). 3D Imaging was performed on the Ultramicroscope I (LaVision BioTec) equipped with a 1.1×/0.1 NA and 4×/0.3 NA objectives and an Andor Neo 5.5 sCMOS camera, as previously described^54^. Acquired files were processed with Imaris Converter before analysis in Imaris 9.8 (Oxford Instruments).

### Immunohistochemistry

After intracardiac perfusion and fixation, brains were cryosectioned into 30 µm frontal sections using a frozen microtome (Microm HM560, Thermo Scientific). To evaluate the extent of α-synuclein pathology in the APOE-SNCA transgenic models (APOE3; APOE4; APOE3/SNCA and APOE4/SNCA males; n=2/per genotype), DAB immunohistochemistry against phosphorylated (pS129) α-synuclein (1:1000 dilution; Abcam, Ab51253) was performed on floating sections as previously described^50^. Immunofluorescent staining was performed on 6-month-old stereotaxically injected mice (n=4/per experimental group) following the standard protocol as described^55^, against the E2 component of the Pyruvate Dehydrogenase Complex (PDC-E2) protein (1:300 dilution; Invitrogen, MA5-24863) and class III β-tubulin (TUJ1) (1:300 dilution; Cell Signalling, 5568S). The following day, the brain sections were incubated (1h) with fluorescent anti-mouse (Alexa Fluor 488; InVitrogen, #A21206) and anti-rabbit (Alexa Fluor 594; InVitrogen, #A21207) secondary antibodies diluted at 1:1000. Once dry, the immunostained slices were observed using the Zeiss Apotome and representative images were acquired with the ZEN 3.3 (Blue edition) software (ZEISS).

### Protein preparation and analysis

Proteins were extracted from frozen dorsal hippocampi of 6-months-old stereotaxic models (n=6/per experimental group, except n=4 for APOE4 PBS) as described previously^50^, using 4X Laemmli buffer (Bio-Rad, #1610747) with addition of 1/10 β-mercaptoethanol (Sigma-Aldrich, #444203). Protein concentration was measured using the Qubit™ Protein Assay Kit (ThermoFisher Scientific, #Q33211). Western blotting was performed following the previously reported protocol^55^ with the primary antibody against PDC-E2 (1:1000 dilution; Invitrogen, MA5-24863) and secondary anti-mouse HRP (1:2000 dilution; Jackson ImmunoResearch, 115035003). The antibody-tagged proteins were revealed using an Electro chemiluminescence kit (ECL) (Bio-Rad, #1705060) and visualized in a ChemiDoc molecular imager (Bio-Rad). Protein intensity was quantified using ImageLab software (Bio-Rad). Since blotting was performed with stain-free gels (Midi-PROTEAN TGX Stain-Free™ Precast Gels, Bio-Rad), the protein level was quantified and normalized to total protein levels transferred onto the nitrocellulose membrane.

### RNA extraction and quantitative real-time PCR analysis (RT-qPCR)

RNA was extracted from snap frozen dorsal hippocampi of 6-months-old stereotaxic models (n=6/per experimental group, except n=4 for APOE4 PBS) as described previously^50^, using the RNeasy Lipid Tissue Mini Kit (Qiagen; #74804) following manufacturer’s instructions. Next, cDNA synthesis and real-time PCR were carried out as described^50^ and data were analysed using the 2-DDCT method^56^ and normalized the *Polr2a* and *36b4 (Rplp0)* housekeeping gene levels. Gene expression values are expressed as relative to control, which is set at 1. Primers were designed using the Primer-BLAST tool (NCBI) and can be found in Table 2.

**Table 2.**
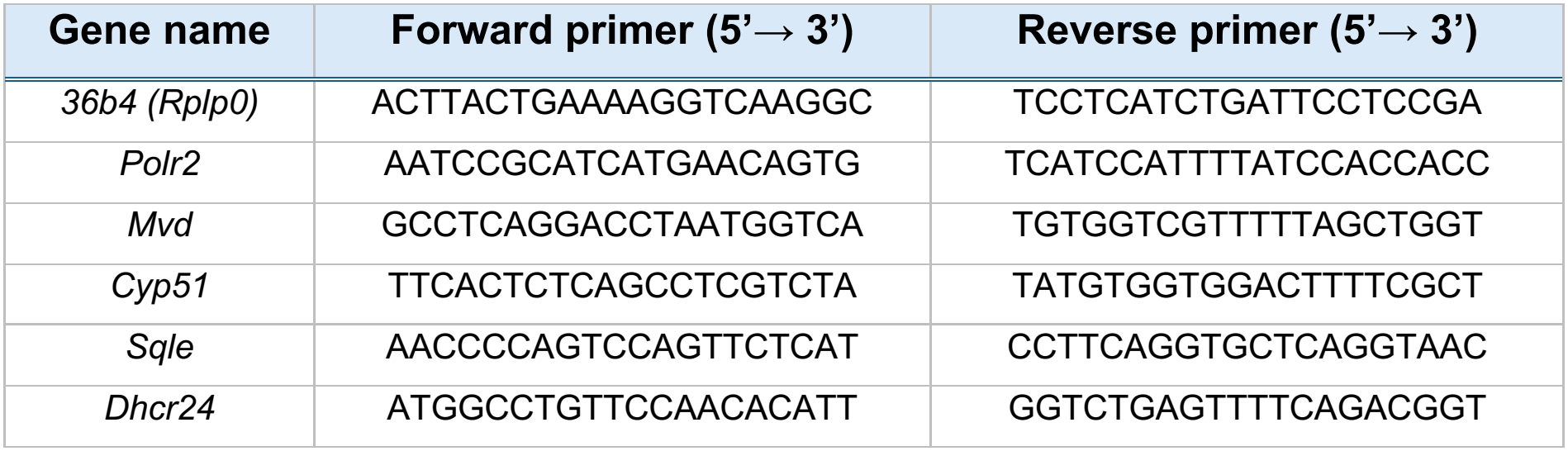
List of oligonucleotides used in the study (Eurogentec).

### RNA sequencing experimental protocol and analyses (whole hippocampus)

RNA was extracted from dorsal hippocampi as described in the previous paragraph, with all samples (n=4 per experimental group) achieving RNA integration number (RIN) greater than 9. Sequencing libraries were generated from 600 ng of total RNA using the Illumina® TruSeq® Stranded mRNA Library Prep Kit v2 and IDT for Illumina - TruSeq RNA UD Indexes (Illumina, San Diego) according to the manufacturer’s instructions. The protocol is described in detail elsewhere^57^. Sequencing was performed on the Illumina® Genome Hiseq4000 sequencer as single-end 50 base reads following Illumina’s instructions. We obtained approximately 40 million reads per sample, with a minimum of 85% uniquely mapped reads for each. Reads were mapped onto the mm10 assembly of the Mus musculus genome using STAR v2.5.3a^58^. Transcript counts were quantified using HTSeq-count v0.6.1p1, with annotations from union mode Ensembl release 90^59^. Read counts were normalized across libraries with the method proposed by Anders & Huber^60^. The DESeq2 Bioconductor package (v1.16.1) was used to identify significantly differentially expressed genes (DEG) between experimental groups, and resulting p-values were adjusted for multiple testing using the Benjamini and Hochberg method^61^.

### Magnetic-Activated Cell Sorting (MACS) of hippocampal astrocytes

MACS-based astrocyte isolation was performed on stereotaxic models 2 months p.i, with tissue from two animals per genotype pooled to form a single biological replicate for downstream application. The MACS protocol used in this study is described in greater detail elsewhere^62^ and is based on the commercially available Neural Tissue Dissociation (Miltenyi Biotec, #130-092-628), Myelin Removal Beads II (Miltenyi Biotec, # 130-096-733) and Anti-ACSA-2 MicroBead kits (Miltenyi Biotec, #130-097-678) – the latter targeting ATP1B2-positive astrocytes. The ACSA-2–labelled cell suspension was loaded onto an MS Column (Miltenyi Biotec, #130-042-201) and placed in the magnetic field of a MiniMACS separator (Miltenyi Biotec), where the magnetically labelled ACSA-2+ cells were retained within the column. Finally, the column was removed from the magnetic field, ACSA-2+ cells eluted from the column and quantified using the TC20 Automated Cell Counter (Bio-Rad) to obtain a total of around 300,000 cells per sample for RNA-seq and 50,000 cells per sample for CUT&Tag-seq studies.

### RNA sequencing experimental protocol and analyses (astrocytes)

Astrocytic RNA was extracted using the RNeasy Plus Micro Kit (Qiagen) following manufacturer’s instructions. RNA quality control, libraries and sequencing were performed at the GenomEast platform at the Institute of Genetics and Molecular and Cellular Biology (IGBMC). Library preparation was performed using Takara Bio USA, Inc., SMART-Seq mRNA User Manual - PN 062223 + Illumina Nextera XT DNA Library Prep Kit Reference Guide - PN 15031942. Full length cDNA was generated from 4ng of total RNA using SMART-Seq mRNA Kit (Takara Bio Europe, Saint Germain en Laye, France) according to manufacturer’s instructions with 9 cycles of PCR amplification by Seq-Amp polymerase. Six hundreds pg of pre-amplified cDNA were then used as input for Tn5 transposon tagmentation followed by 12 cycles of library amplification using Nextera XT DNA Library Preparation Kit and IDT for Illumina DNA/RNA UD Indexes (Illumina, San Diego, USA). Following purification with SPRIselect beads (Beckman-Coulter, Villepinte, France), the size and concentration of libraries were assessed using Bioanalyzer 2100 system (Agilent technologies, Les Ulis, France). Libraries were sequenced on an Illumina NextSeq 2000 sequencer as paired-end 50 base reads. Image analysis and base calling were performed using RTA version 4.12.2 and BCL Convert version 4.2.7. Data were analysed as described for whole-hippocampus RNA-seq. Two samples were removed (APOE3 PBS and APOE3 FIB), resulting in APOE3 PBS and APOE3 FIB, n=3/group; APOE4 PBS and APOE4 FIB, n=4/group, due to poor quantity / quality of extracted RNA (RIN<1.8).

### Fluorescence activated nuclear sorting (FANS) of hippocampal neurons

FANS-based neuronal nuclei isolation was performed on stereotaxic models 2 months p.i, with tissue from two animals per genotype pooled to form a single biological replicate for downstream applications. Snap frozen hippocampi were first mechanically dissociated in dry ice using a loose dounce (Kimble chase), resuspended in 1 mL PBS with addition of Protease Inhibitor Coctail (PIC; Roche, cOmplete) and centrifuged at 4°C (1,000g; 3min). The cell suspension was then incubated in lysis buffer (5% HEPES pH 7.5, 2.8% 5M NaCl, 0.2% 0.5 EDTA pH 8.0, 20% of 50% Glycerol, 5% of 10% NP-40, 2.5% of 10% Triton X-100 in ddH20 with PIC) with gentle rotation (4°C; 10 min). Next, the samples were dounced (loose dounce; 5x), centrifuged (1,000g; 5min), resuspended in PBS PIC (with 0.25g BSA and 25 µl Tween), filtered (50 µm CellTrics®) and incubated with recombinant Alexa Fluor® 647 Anti-NeuN antibody (Abcam, Ab190565) at 1:200 dilution (4°C, 30 min). Finally, the nuclear suspension was washed with 5 µl Tween in PBS PIC, centrifuged, resuspended in PBS PIC and sorted using either a BD Aria Fusion (85 µM nozzle; 45 PSI sheath pressure; 4°C) or BD Aria Fusion 2022 (100 µM nozzle; 20 PSI sheath pressure; 4°C) flow cytometer (IGBMC, Flow cytometry platform). Depending on the downstream application, sorted nuclei were recovered in either ice-cold PBS PIC (50,000 per sample; CUT&Tag) or in RLT Plus Buffer (Qiagen; # 1053393) (200,000 per sample; RNA-seq), with the latter immediately frozen in dry ice upon sorting. If the isolated nuclei were intended for RNA-seq the buffers used for nuclear isolation and immunolabeling were enriched with ribonuclease inhibitors, RNAsin (40 U/µL; Promega) and SUPERase-In (20 U/µl; Promega), to secure inhibition of RNases.

### RNA sequencing experimental protocol and analyses (NeuN^+^ nuclei)

RNA was extracted from the sorted nuclei using the RNeasy Plus Micro Kit (Qiagen, #74034), according to the manufacturer’s instructions. Concentrations were determined using the Qubit RNA High Sensitivity Assay Kit (ThermoFisher Scientific, #Q32852). Libraries were prepared from 5 ng RNA using Illumina Stranded Total RNA Prep Ligation with Ribo-Zero Plus (Illumina, San Diego), amplified (15 cycle PCR) and purified with SPRIselect beads (Beckman Coulter, #B23317). Each library pool was assessed for integrity and concentration on an Agilent 2100 Bioanalyzer system. Libraries were sequenced as single-end 50-base reads on an Illumina NextSeq 2000 sequencer. A total of four samples per experimental group were sequenced. Following quality control all but the APOE3 PBS group were left with three replicates for further analyses. Two samples were removed due to poor quantity of the material, and one was a clear outlier within its group. Data were analysed as described for whole-hippocampus RNA-seq while additionally using the svaseq method from the sva Bioconductor package (3.20.0)^63^.

### CUT&Tag sequencing experimental protocol and analyses

MACS-isolated astrocytes and FANS-sorted neuronal nuclei (n=2 per experimental group; 50.000 each) were freshly collected. Genome-wide chromatin profiles of histone modifications H3K27ac (Abcam, Ab4729), H3K27me3 (Diagenode, C15410195) and H3K9ac (39017, Active Motif; only for astrocytes) were assessed using the CUT&Tag technique – adapted from Kaya Okur et al^64^. Briefly, cells (astrocytes) or nuclei (neurons) were immobilized on concanavalin A-coated magnetic beads (Cell Signaling Technology, #93569S) and astrocytes were permeabilized by digitonin (Sigma, #30041-250MG). This was followed by overnight incubation with primary, and 1h incubation with secondary antibody (Antibodies-online, ABIN101961), with rabbit IgG (Diagenode, C15410206) used as control. The preloaded proteinA-Transposase5 complex was then introduced (Diagenode, C01070001) and activated by 1h MgCl2 incubation. Cleaved DNA was extracted using a MinElute PCR Purification Kit (QIAGEN, #28004). Libraries were prepared with Nextera indexes (Illumina, FC-131-2001) and purified with 1.2x SPRIselect beads (Beckman Coulter, B23317). Quality control and quantification were performed using a 2100 Bioanalyzer (High sensitivity DNA, Agilent) and libraries were sequenced on an Illumina NextSeq 2000 sequencer using paired-end 50 base reads. We obtained between 10–20 million reads per sample that were mapped to the mm10 assembly of the Mus musculus genome using Bowtie2 v2.2.8^65^. Biological replicates were pooled using SAMtools merge v1.13^66^ and peaks were called with SICER v1.1^67^ setting the gap size at 600, 800 and 1200 bps for H3K9ac, H3K27ac and H3K27me3, respectively. Differentially bound regions were detected used SICER v1.1 and annotated relative to genomic features using Homer v4.11.1^68^.

### Gene ontology analyses and data visualization

Genome browser views of CUT&Tag peaks were visualized using the Integrated Genomics Viewer (IGV; broadinstitute.org/igv). PCA, volcano plots, correlative heatmaps, UpSet plots and diverging bar chart were performed in R v.4.5.3, using the relevant R packages. RNA-seq gene ontology (GO) analyses were performed using the ClusterProfiler Bioconductor package^69^ and EnrichR, with the corresponding databases specified in the figure legends, and visualized with ggplot2 v3.5.0 in R^70^. Significant biological processes were plotted with a dot size proportional to the gene ratio identified for each term and colour scale according to its statistical significance. GO analyses of CUT&Tag data were performed using GREAT^71^, SynGO^72^, DAVID^73^ and EnrichR tools, with the corresponding databases specified in the figure legend, while protein network analyses and visualization were done with STRING^74^. Violin plots and their corresponding statistical analyses, bar plots and heatmaps were generated in Prism 10 (GraphPad Software, San Diego), unless stated otherwise. Astrocyte cluster enrichment (data from Sadick et al.^75^) was assessed using a hypergeometric over-representation test in R v.4.5.3. Overlaps between genomic regions were quantified using the GenomicRanges package in R^76^. Meta-profiles of genomic regions associated with histone modifications of interest were generated with Galaxy using the computeMatrix and plotProfile tools^76^. Genomic regions corresponding to euchromatin and heterochromatin were annotated to genes using the GREAT basal plus extension method with default parameters. Differential expression of neuronal and housekeeping genes across length quantiles (data from Jeffries et al.^77^) was assessed by stratifying genes according to length and summarising differential expression metrics within each quantile in R v.4.5.3. Data processing and visualisation were performed using the *tidyverse* collection of packages^78^. Experimental design schematics (Figure S2) and schematic representation of the TCA cycle functional context (Figure S3F) was created in BioRender by Grgurina, I.

### Pathway z-score calculation and analysis

Normalized counts were log2-transformed (log2[count + 1]) and z-scored per gene across all included samples (z = (x − μ)/σ), and z-scores were averaged within each experimental group. Genes with zero variance across the samples being compared (σ = 0), for which z-scores are undefined, were excluded.Treating genes as matched units, group differences were tested with the Friedman test followed by Dunn’s post-hoc test with Holm correction; two-group comparisons used the two-sided Wilcoxon signed-rank test on z-scores calculated across those two groups. p < 0.05 was considered significant. Analyses were performed in R (version 4.5.3).

### Gene Set Enrichment Analysis (GSEA)

To evaluate coordinated transcriptomic changes across predefined functional gene sets, Gene Set Enrichment Analysis (GSEA) was performed on the ranked transcriptomes derived from the differential expression analyses across all four experimental conditions (APOE3 PBS, APOE3 FIB, APOE4 PBS, and APOE4 FIB). For each pairwise comparison (APOE4 PBS vs. APOE3 PBS, APOE4 FIB vs. APOE3 FIB, APOE4 FIB vs. APOE4 PBS, and APOE3 FIB vs. APOE3 PBS), all expressed transcripts (35,000-42,000 genes) were globally ranked in descending order based on their log2 fold change (log2(FC)). Functional enrichment analysis (GSEA) was performed using R v4.5.2 with clusterProfiler v4.18.4^69^ and msigdbr v25.1.1 packages and MsigDB v2025.1.Hs database^79^ with the following parameters: fgsea method, exponent=0, pvalueCutoff=0.05, seed=123456789.

### Enrichment plots generation

For comparison purposes across all experimental conditions, unnormalized Enrichment Scores (ES) were recalculated by walking down the ranked gene list to generate enrichment plots: the score was incremented when a gene belonged to the target set (weighted by the magnitude of its Log2FC and decremented when a gene was absent from the set. The final ES represents the maximum deviation of the running score from zero and is bounded between −1.0 and +1.0. Statistical significance (p-value) was evaluated using an empirical gene-set permutation test (500 random phenotype-label permutations). The nominal p-value was calculated as the proportion of permutation-derived enrichment scores that equated or exceeded the observed ES for positive enrichment (or were less than or equal to the observed ES for negative enrichment). Pathways with p < 0.05 were considered statistically significant. To ensure direct visual comparability across all pathways and conditions, GSEA running enrichment profiles were rendered with standardized, fixed Y-axis scales (ES in −0.95, +0.95). Individual gene hits were overlaid directly on the enrichment profiles as vertical barcode lines. The global ranked transcriptome metric log2(FC) was plotted at the base of each panel, fully aligned along the shared gene rank X-axis.

### GSEA-associated heatmap generation

To visualize condition-specific expression dynamics across selected functional pathways, normalized gene expression values (RPK / counts) were extracted for target gene sets (cholesterol biosynthesis, hippocampal mossy fiber-to-CA3 transmission, and TCA cycle). For each individual gene, raw expression values across the four experimental groups (APOE3 PBS, APOE3 FIB, APOE4 PBS, and APOE4 FIB) were transformed into standardized z-scores. Heatmaps were constructed using custom Python scripts utilizing matplotlib and seaborn libraries.

### Statistics

Data normality was assessed using the Shapiro–Wilk test, followed by either an unpaired two-tailed Student’s t-test or a Mann–Whitney U test for two-group comparisons, depending on whether samples met normality (GraphPad Software, San Diego). For comparisons involving three or more datasets, one- or two-way ANOVA was performed, followed by Tukey’s or Bonferroni post hoc multiple-comparison tests, respectively, if the data followed normality. Regarding behavioural test results, sample groups were tested for outliers using the ROUT method (Q=2–10%), and if detected the outliers were excluded from further analysis. When necessary, a one-sample t-test was performed. Where a different statistical approach was used, it is described in the corresponding Methods section and figure legend.

## Results

### APOE4 promotes hippocampal-dependent cognitive deficits in a mouse model of prodromal DLB

We previously characterized a Thy1-hSNCA-expressing mouse model (Jackson Laboratory, #016936) as a prodromal model of DLB (SNCA)^50,80^. To assess whether the APOE4 risk factor exacerbates cognitive impairment in a DLB context, we generated two experimental cohorts by crossing heterozygous Thy1-hSNCA mice with homozygous APOE3 or APOE4 KI mice (Jackson Laboratory, #029018 and #027894). We then performed a battery of behavioural tests in 12-month-old mice **(Figure 1A).** α-synuclein pathology was confirmed in APOE4 and APOE3-SNCA animals and was predominately located in the CA2/CA3 region of the hippocampus (HC) **(Figure 1B),** which is concordant with the histopathology observed in DLB patients^80^. The Morris Water Maze (MWM) paradigm revealed impaired recent long-term spatial memory (24h probe test) and precision in APOE4-SNCA mice, as indicated by below chance levels of time spent in the target quadrant during the probe trial (p=0.08) **(Figure 1C)** and no significant preference for the target quadrant over others during the probe trial (p = 0.06) **(Figure 1D).** Further, although overall reference memory was preserved during the assessment of remote long-term memory (21-day probe test; **Figure 1E),** APOE4-SNCA mice exhibited impaired spatial precision, failing to discriminate between the target (SE) and adjacent (SW) quadrants (p=0.9; **Figure 1F).** APOE4-SNCA mice showed significantly impaired performance in episodic-like memory compared to APOE3 KI and APOE3-SNCA mice in the Novel Object Recognition and Object-in-Place paradigms **(Figure 1G, H)**. This indicates impaired function of the perirhinal/medial prefrontal cortex and lateral entorhinal cortex/hippocampus, respectively. Finally, the APOE4-SNCA mice were unable to recognize the displaced object in the Object Location task, evidenced by below chance levels of exploration during the probe trial **(Figure 1I),** supporting hippocampal dysfunction in the model.

**Figure 1.**
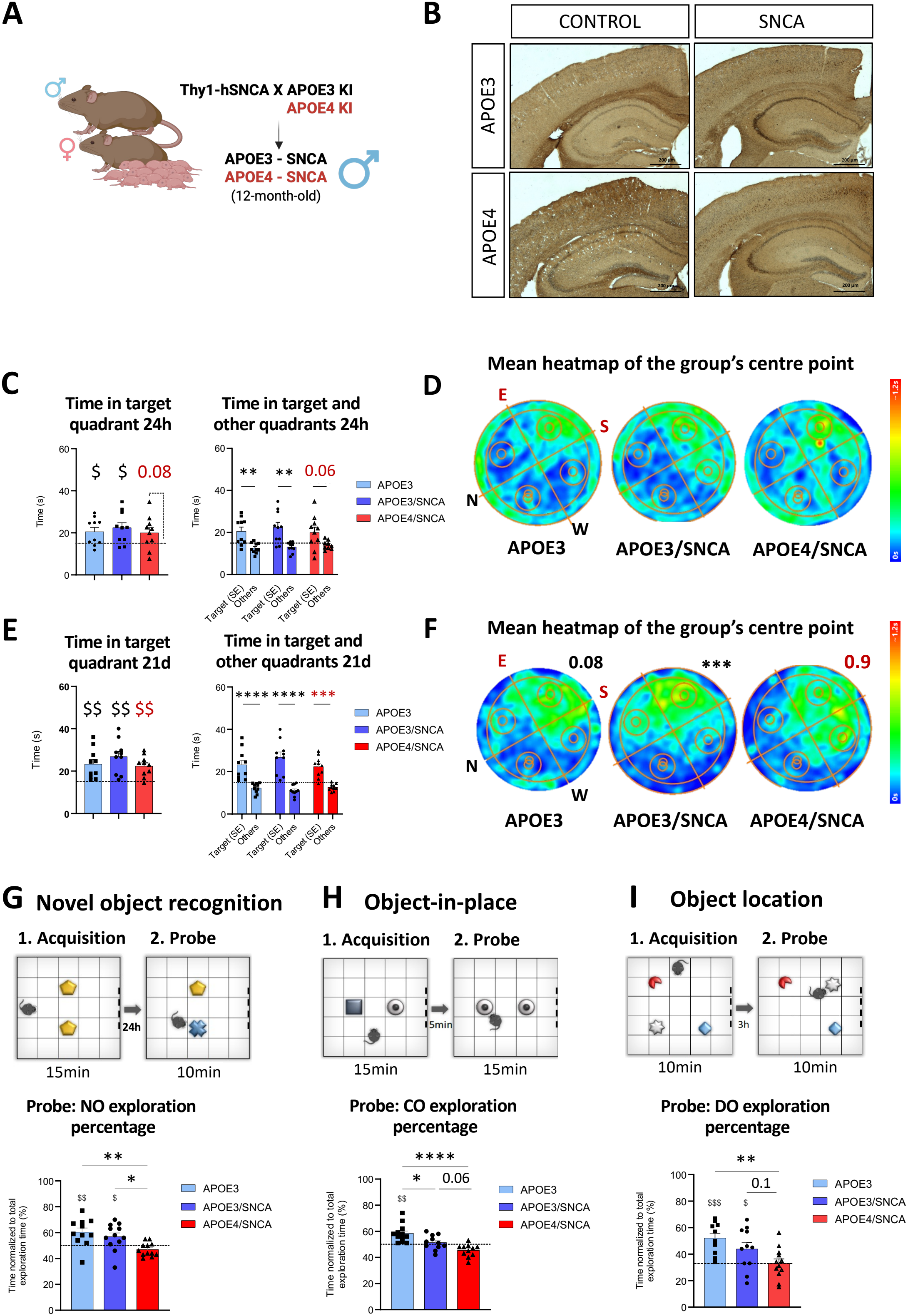
APOE4 promotes hippocampal-dependent cognitive deficits in a SNCA-overexpressing mouse model at 12 months of age. **(A)** Experimental design used to assess neuropathological and cognitive alterations in the APOE4-SNCA mouse model. **(B)** Representative DAB immunostaining of pSyn129 on coronal brain sections from 12-month-old APOE4/SNCA and APOE3/SNCA mice, and their respective controls. Scale bar 200 μm. *PSyn129; Anti-alpha-synuclein (phospho S129) antibody*. **(C)** Results from the MWM test conducted on 12–14-month-old APOE3, APOE3/SNCA and APOE4/SNCA male mice (n = 10 per group). **Left panel:** Time spent in the target quadrant (SE) compared to chance (dashed line, 15s) during the 24h probe test. $ p ≤ 0.05, one sample t-test. **Right panel:** Time spent in the target quadrant compared to all others during the 24h probe test. ** p ≤ 0.01 two-way ANOVA with Bonferroni post hoc test. **(D)** Heatmaps of the individual group’s centre movement point during the 24h probe test in the MWM. Legend on the right (blue-red; 0-1.2s). **(E) Left panel:** Time spent in the target quadrant (SE) compared to chance (dashed line, 15s) during the 21 day probe test. $$ p ≤ 0.01, one sample t-test. **Right panel:** Time spent in the target quadrant compared to others during the 21 day probe test. *** p ≤ 0.001, **** p ≤ 0.0001 two-way ANOVA with Bonferroni post hoc test. **(F)** Heatmaps of the individual group’s centre movement point during the 21 day probe test in the MWM. Legend on the right (blue-red; 0-1.2s). Spatial precision of each group is reported in the time difference spent between the target quadrant (SE) and adjacent SW quadrant. *** p ≤ 0.001 two-way ANOVA with Bonferroni post hoc test. **(G)** Schematic representation of the Novel Object Recognition (NOR) task conducted on 12– 13-month-old APOE3, APOE3/SNCA and APOE4/SNCA mice (n = 11-12 per group). Percentage of time spent exploring the novel object (NO) during probe test compared to chance (dashed line, 50% of exploration time) and familiar object. $ p ≤ 0.05; $$ p ≤ 0.01 one sample t-test. *p ≤ 0.05; ** p ≤ 0.01 one-way ANOVA with Tukey post hoc test. **(H)** Schematic representation of the Object in Place (OiP) task conducted on 12–13-month-old APOE3, APOE3/SNCA and APOE4/SNCA mice (n = 11-12 per group). Percentage of time spent exploring the changed object (CO) during probe test compared to chance (dashed line, 50% of exploration time) and unchanged object. $$ p ≤ 0.01 one sample t-test. *p ≤ 0.05; **** p ≤ 0.0001 one-way ANOVA with Tukey post hoc test. **(I)** Schematic representation of the Object Location (OL) task conducted on 12–13-month-old APOE3, APOE3/SNCA and APOE4/SNCA mice (n = 11-12 per group). Percentage of time spent exploring the displaced object (DO) during probe test compared to chance and undisplaced objects (dashed line, 33% of exploration time). $ p ≤ 0.05; $$$ p ≤ 0.001 one sample t-test. **p ≤ 0.01 one-way ANOVA with Tukey post hoc test.

### An in vivo model to dissect cell type-specific responses to APOE4–α-synuclein interaction in the hippocampus

To specifically investigate the interaction between APOE4 and α-synuclein pathology, we used APOE3 and APOE4 KI mouse models in which pathology was induced by bilateral stereotaxic injection of α-synuclein fibrils (FIB)^51^, or PBS as a control, directly into the hippocampus. APOE3 and APOE4 KI mice were injected at 3 months of age and pathology was allowed to propagate for 2 months before mice were euthanized at 5 months of age. This approach provides a controlled, region-specific induction of α-synuclein pathology, while avoiding potential neurodevelopmental effects associated with constitutive α-synuclein expression and limiting broader circuit alterations during the 2-month period of pathology propagation. Yet, it retains the complexity of the native hippocampal microenvironment, preserving interactions among neuronal and non-neuronal cell types *in vivo*. Notably, the injected fibrils consisted of WT murine α-synuclein, matching the host species. Immunohistochemistry and iDISCO-based 3D immunolabeling identified important α-synuclein pathology in the CA2/CA3 hippocampal regions of FIB-injected groups, which was absent in PBS-injected controls **(Figure S1A, B)**. This is in line with regional distributions reported by Dues and colleagues following α-synuclein fibril injection in mice^81^, as well as in patients diagnosed with DLB^80,82^. To characterize the molecular alterations in this model, several complementary analyses were performed **(Figure S2)**. First, bulk hippocampal RNA sequencing was conducted to capture global transcriptomic changes across all experimental conditions **(Figure S2A)**. To delineate cell type-specific epigenomic and transcriptomic signatures, we applied magnetic-activated cell sorting (MACS) and fluorescence-activated nuclei sorting (FANS) to isolate hippocampal astrocytes **(Figure S2C)** and neurons **(Figure S2D)**, respectively. In these isolated cellular populations, we profiled the epigenomic landscape using CUT&Tag sequencing, assessing H3K27ac and H3K9ac as histone marks associated with active transcription in astrocytes, H3K27ac in neurons, and H3K27me3 as a mark of repressive chromatin in both cell types. These analyses were complemented by RNA-sequencing to characterize the associated transcriptional changes in each population. Additionally, astrocyte-specific CUT&Tag-seq was performed in 10-month-old APOE3 and APOE4 KI mice in the absence of α-synuclein fibril exposure **(Figure 2B)**, to characterize genotype-associated differences in astrocytic epigenetic signatures at an advanced age, when alterations may be more pronounced.

**Figure 2.**
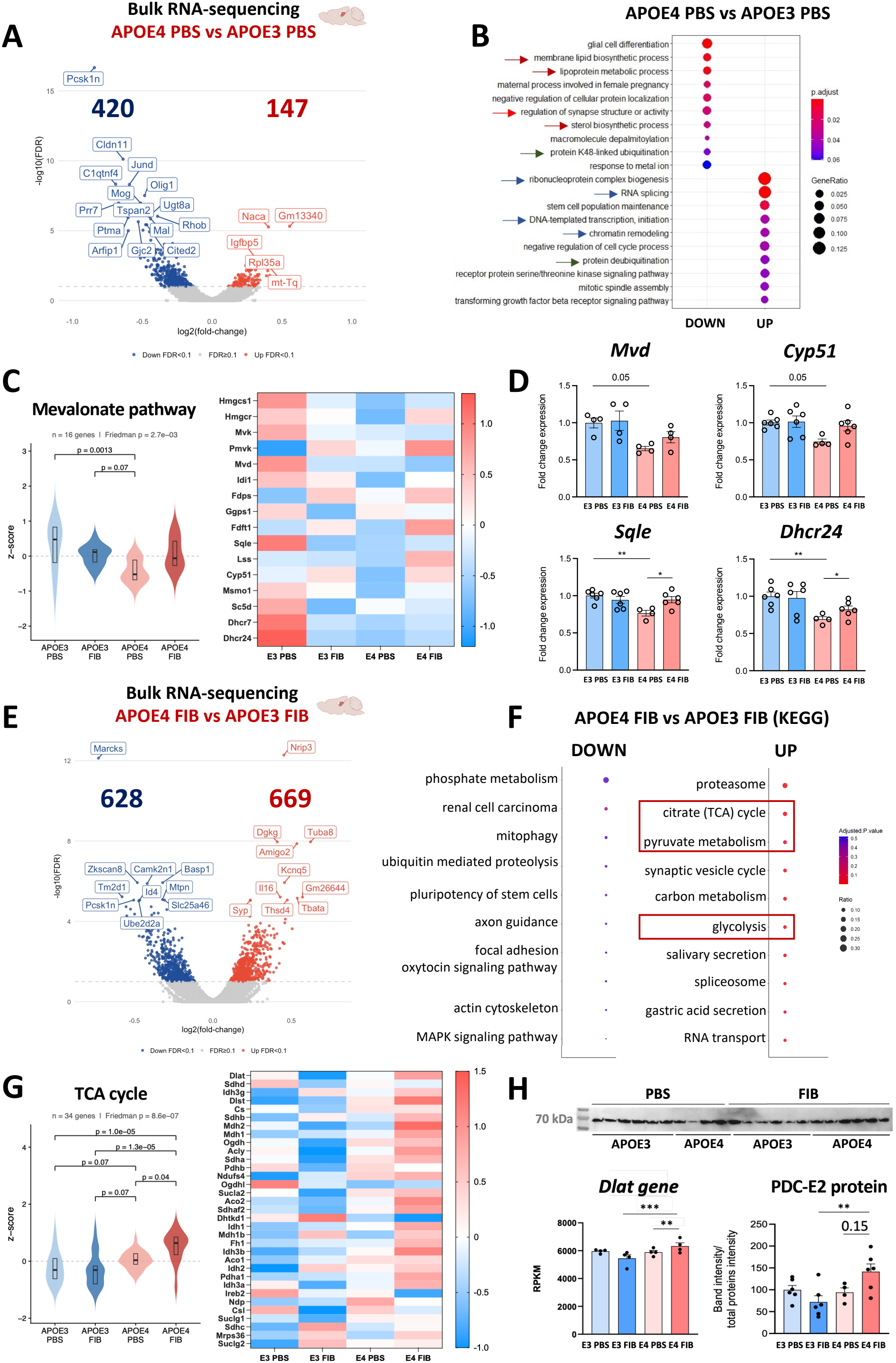
Transcriptional changes induced by APOE4 in the hippocampus at baseline (PBS) and following α-synuclein fibril (FIB) exposure in APOE KI mice. **(A)** Volcano plot showing downregulated (420) and upregulated (147) genes in the HC of 5–6-month-old APOE4 PBS mice (adj. P value < 0.1; n = 4 per group). **(B)** Pathway analysis (GO: Biological processes) of down- and upregulated genes in the HC of APOE4 PBS mice. Downregulated pathways include lipoprotein metabolism (dark red arrows) and synaptic activity (red arrow). Ubiquitination and deubiquitination are down- and upregulated, respectively (green arrows), while RNA splicing, chromatin remodeling and transcription are upregulated (blue arrows). **(C) Left panel:** Violin plot of the RNA-seq mean z-score values for 16 genes defining the mevalonate pathway in the HC of APOE3 and APOE4 mice injected with PBS or FIB. Friedman test with Dunn’s post-hoc test (Holm-corrected); adjusted p-values ≤ 0.1 are shown. **Right panel:** Heatmap showing RNA-seq mean z-score values for genes defining the mevalonate pathway in the HC of APOE3 and APOE4 mice injected with PBS or FIB. Z-score scale is shown on the right (blue, downregulated; red, upregulated). **(D)** Fold-change expression of individual genes defining the mevalonate pathway in the HC of APOE3 and APOE4 mice injected with PBS or FIB, measured by RT-qPCR (n = 4-6 per group). *p ≤ 0.05; ** p ≤ 0.01 one-way ANOVA with Tukey post hoc test. **(E)** Volcano plot showing downregulated (628) and upregulated (669) genes in the HC of APOE4 FIB mice (adj. P value < 0.1; n=4 per group). **(F)** Pathway analysis (KEGG) of down- and upregulated genes in the HC of APOE4 FIB mice. Upregulated pathways are predominately associated with energy metabolism, including the TCA cycle, pyruvate metabolism and glycolysis/gluconeogenesis (red squares). **(G) Left panel:** Violin plot of the RNA-seq mean z-score values for 34 genes defining the TCA cycle in the HC of APOE3 and APOE4 mice injected with PBS or FIB. Friedman test with Dunn’s post-hoc test (Holm-corrected); adjusted p-values ≤ 0.1 are shown. **Right panel:** Heatmap showing RNA-seq mean z-score values for genes defining the TCA cycle in the HC of APOE3 and APOE4 mice injected with PBS or FIB. Z-score scale is shown on the right (blue, downregulated; red, upregulated). **(H) Upper panel:** PDC-E2 protein expression detected by Western blotting in the HC of APOE3 and APOE4 mice injected with PBS or FIB (n=4-6 per group). **Lower left panel:** Expression levels (RPKM) of the TCA cycle–related gene *Dlat,* encoding PDC-E2, in the HC of APOE3 and APOE4 mice injected with PBS or FIB, as determined by RNA-seq (n = 4 per group). ** p ≤ 0.01; *** p ≤ 0.001 Wald test, DESeq2. **Lower right panel:** Quantification of PDC-E2 protein levels. **p ≤ 0.01; one-way ANOVA with Tukey post hoc test.

### Transcriptomic dysregulation of cholesterol, lipid, and energy metabolism in the APOE4 hippocampus in the absence or presence of α-synuclein pathology

Following assessment of sample distribution by principal component analysis (PCA) of bulk HC RNA-seq data **(Figure S3A)**, the effect of APOE4 was analysed under physiological (APOE4 PBS vs. APOE3 PBS) and DLB-mimicking (APOE4 FIB vs. APOE3 FIB) conditions. We first examined the effect under physiological conditions and found that differentially expressed genes (DEGs) in APOE4 carriers were predominantly downregulated **(Figure 2A)**. APOE4 upregulated genes (147) were linked to RNA splicing, transcription and chromatin remodelling **(Figure 2B)**, while APOE4 downregulated genes (420) were enriched for cholesterol biosynthesis, lipoprotein metabolic processes, and regulation of synapse structure and activity **(Figure 2B; S3B, C)**. Notably, expression of 16 genes comprising the Mevalonate (MVA) pathway, converting acetyl-CoA into cholesterol, was strongly downregulated in APOE4 carriers **(Figure 2C)**. This included reduced expression of genes encoding key enzymes of the pathway, such as rate-limiting Hydroxy-3-methyl-glutaryl-coenzyme A reductase (*Hmgcr*) and squalene epoxidase *(Sqle)*, as well as terminal cholesterol biosynthesis enzyme 24-dehydrocholesterol reductase *(Dhcr24)* **(Figure S3D)**. RT-qPCR analyses confirmed significant down-regulation of *Mvd*, *Cyp51*, *Sqle* and *Dhcr24* in APOE4 versus APOE3 HC, and significant up-regulation of *Sqle* and *Dhcr24* following fibril injection in APOE4 mice **(Figure 2D)**.

In the context of α-synuclein pathology, we examined DEGs in FIB injected animals (APOE4 FIB vs. APOE3 FIB) to characterize the APOE4 transcriptome in a DLB-like environment. More than twice as many DEGs were detected (1297; **Figure 2E)** compared to the physiological environment (567; **Figure 2A)**, with comparable numbers of up- and down-regulated genes **(Figure 2E)**. Pathway analysis revealed an enrichment of energy metabolism-related processes, such as the tricarboxylic acid (TCA) cycle, as well as pyruvate metabolism and glycolysis, among the APOE4-upregulated genes **(Figure 2F)**. Notably, the glycolytic pathway and TCA cycle were markedly upregulated in the APOE4 FIB animals relative to all other experimental groups **(Figure 2G, S3E)**, indicating that these transcriptional responses arise from the combinatorial effect of APOE4 and α-synuclein FIB. We further examined the E2 component of the pyruvate dehydrogenase complex (PDC), encoded by the *Dlat* gene, given its role in connecting glycolysis to the TCA cycle by catalysing the formation of acetyl-CoA **(Figure S3F)**. We observed increased *Dlat* gene expression **(Figure 2H)**, accompanied by elevated PDC-E2 protein levels **(Figure 2H; S3G, H)** in the HC of APOE4 mice injected with α-synuclein FIB, confirming energy metabolism dysregulation beyond the transcriptomic level.

### Astrocyte-specific epigenomic regulation in the hippocampus of APOE4 carriers

To understand upstream epigenetic regulatory mechanisms underlying metabolic gene dysregulation in the HC of APOE4 mice, we first sought to investigate genome-wide histone acetylation signatures in astrocytes **(Figures S2B, C)**. We started by examining the APOE genotype effect in the HC of 10-month-old APOE3 and APOE4 KI mice. Hippocampal astrocytes were isolated as described and subjected to CUT&Tag-sequencing to profile H3K27ac and H3K9ac **(Figure S2B)**. We observed a predominance of hypoacetylated over hyperacetylated genomic regions for both H3K27ac (4,700 vs 2,244) and H3K9ac (8,950 vs 5,474) (FDR=10^−4^) in APOE4 mice **(Figure S4A, B)**. Gene ontology analysis of H3K27ac-depleted genomic regions revealed significant enrichment for biological processes related to response to misfolded and unfolded proteins **(Figure S4C, D)**, while H3K9ac-depleted genomic regions were associated with protein acylation/acetylation, fatty acid and lipoprotein metabolic processes **(FigureS4E)**, and apolipoprotein binding **(Figure S4F)**. Several H3K9c-depleted genomic regions in APOE4 astrocytes were related to the MVA pathway and to Sterol Regulatory Element-Binding Transcription Factor 2 *(Srebf2)*, a key regulator of cholesterol homeostasis **(Figure S4G)**. In contrast, hyperacetylated genomic regions in APOE4 astrocytes were associated with structural remodelling and extracellular matrix (ECM)-related processes for both H3K27ac and H3K9ac **(Figure S4H, I)**.

We next applied the same experimental approach to 5-month-old APOE3 and APOE4 KI mice injected with either PBS or α-synuclein fibrils **(Figure S2C)**. In astrocytes from APOE4 PBS mice, the number of deacetylated genomic regions exceeded that of hyperacetylated for both H3K27ac (8,216 vs. 1,209) and H3K9ac (8,871 vs. 2,598) (FDR=10^−4^) **(Figure S5A, 3A)**, consistent with the pattern observed in 10-month-old animals. H3K9ac-depleted genomic regions in astrocytes from APOE4 PBS mice uncovered pathways involved in endoplasmic reticulum and endosome to Golgi transport, as well as regulation of lipid catabolic process **(Figure 3B)**. Conversely, H3K9ac-enriched regions associated with phagocytosis and immune responses **(Figure 3C)**, and the immune-related terms became more prominent with a stricter cut-off (FDR<10^−5^; 1,599 regions) **(Figure S5B)**. By comparison, H3K27ac-enriched and depleted genomic regions in astrocytes from APOE4 PBS animals associated with proteostasis and morphogenesis-related pathways, respectively **(Figure S5C, D)**. Given that lipid catabolic process and cholesterol biosynthesis were affected by H3K9ac-depletion in 5-month-old APOE4 PBS and 10-month-old APOE4 KI animals, respectively, we compared H3K9ac-depleted regions across both models with a focus on these pathways. Beyond the significant overlap of genome-wide H3K9ac-depleted regions (2,130; p=1E-18), reinforcing the APOE4 effect on H3K9ac landscape in astrocytes, both models showed comparable numbers of H3K9ac-depleted regions associated to these pathways. Specifically, approximately 80 regions were associated with lipid catabolic process and 15 with cholesterol biosynthesis, among which *Lss, Fgf1* and *Msmo1* were commonly deacetylated in both models **(Figure 3D)**. Similarly to H3K9ac, there was a significant overlap of genome-wide H3K27ac-depleted loci (1,093; p= 4E-3) between 10- and 5-month-old APOE4 mice **(Figure S5E)**. Overall, genes of the MVA pathway and cholesterol biosynthesis at large exhibited marked H3K9ac **(Figure 3E, F)** and H3K27ac **(Figure S5F)** depletion in astrocytes from APOE4 PBS animals, supported by acetylation profiles at individual gene loci **(Figure 3G, S5G)**. Together, the astrocyte-specific epigenomic signatures were consistent with the transcriptional dysregulations identified in the bulk HC **(Figure 2A-D)**.

**Figure 3.**
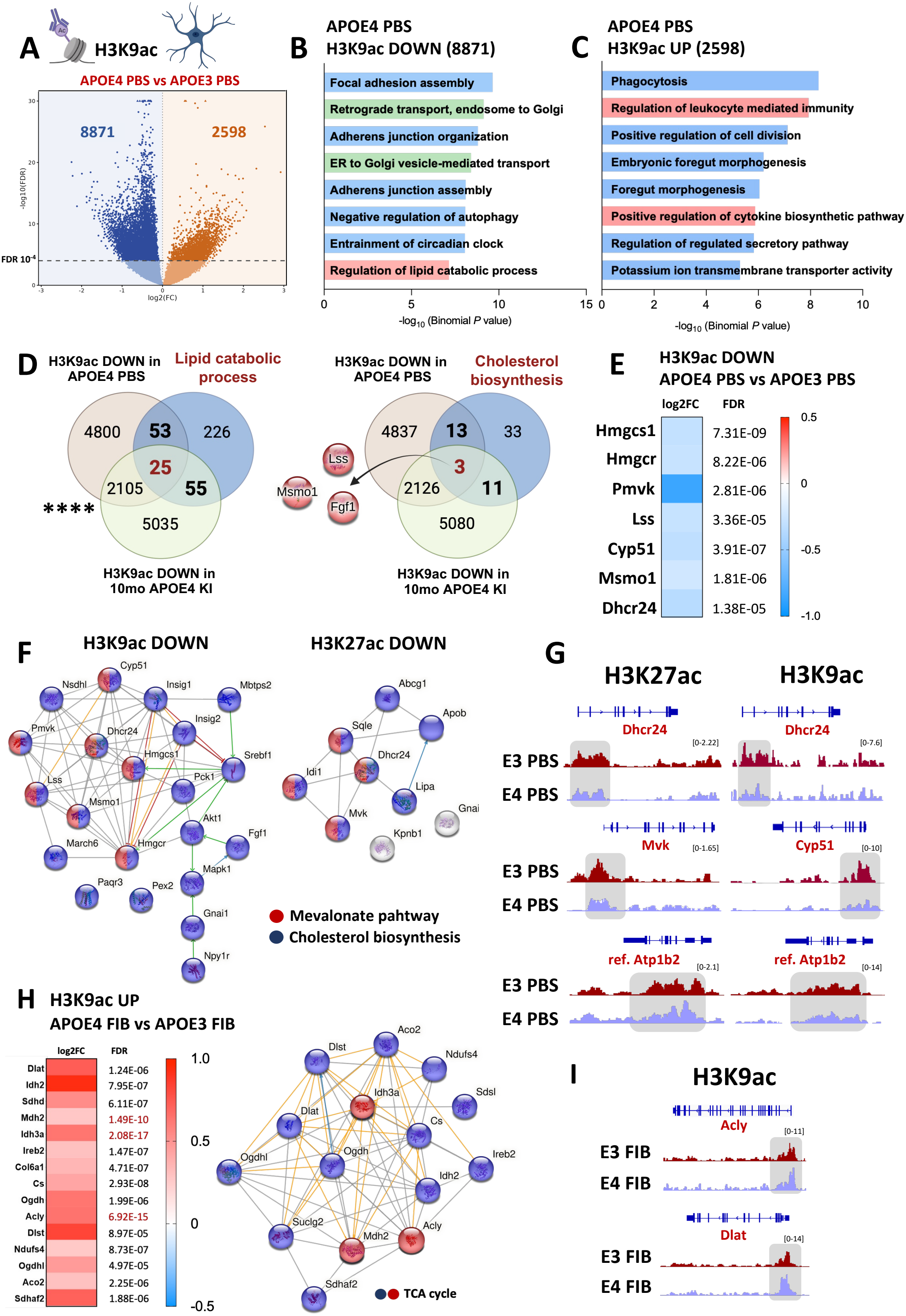
APOE4 astrocytes exhibit hypoacetylation of cholesterogenic genes at baseline and hyperacetylation of TCA cycle/glycolytic genes following α-synuclein fibril exposure. **(A)** Volcano plot showing H3K9ac-dysregulated genomic loci in astrocytes from 5–6-month-old APOE4 PBS injected mice (FDR 10^−4^; n=2 per group). **(B)** GO biological processes (GREAT) associated with H3K9ac-depleted genomic regions in hippocampal astrocytes of APOE4 PBS mice, including regulation of lipid catabolic process (red bar) and ER/endosome to Golgi transport (green bars). **(C)** GO biological processes (GREAT) associated with H3K9ac-enriched genomic regions in astrocytes of APOE4 PBS mice, including inflammatiory and immune-related pathways (red bars). **(D)** Venn diagrams of H3K9ac-depleted genes in hippocampal astrocytes of APOE4 KI (vs APOE3 KI) and APOE4 PBS (vs APOE3 PBS) mice. They comprise similar numbers of genes related to lipid catabolic process and cholesterol biosynthesis, with 25 and 3 overlapping, respectively. Hypergeometric testing revealed a significant overlap between H3K9ac-depleted genes in APOE4 KI and APOE4 PBS mice. **** p= 1E-18. **(E)** Heatmap of log_2_FC and FDR values for H3K9ac-depleted mevalonate pathway genes in astrocytes of APOE4 PBS mice. Log2FC scale is shown on the right. **(F) Left panel:** STRING gene network of 21 H39ac-depleted cholesterol biosynthesis genes in astrocytes of APOE4 PBS mice (blue), of which 7 are part of the mevalonate pathway (red). **Right panel:** STRING gene network of 9 H3K27ac-depleted cholesterol biosynthesis genes in astrocytes from APOE4 PBS mice (blue), of which 4 are part of the mevalonate pathway (red). **(G)** IGV genome browser tracks of representative H3K27ac and H3K9ac profiles of mevalonate pathway genes and astrocyte reference gene *Atp1b2*, in hippocampal astrocytes of APOE3 and APOE4 PBS mice. H3K27ac tracks are shown for *Dhcr24* and *Mvk*, while H3K9ac tracks are shown for *Dhcr24* and *Cyp51* corresponding genomic regions. **(H)** Heatmap of log_2_FC and FDR values for 15 H3K9ac-enriched TCA cycle genes in astrocytes of APOE4 FIB mice and their STRING gene network (blue FDR 10^−4^; red FDR 10^−10^). **(I)** IGV genome browser tracks showing representative H3K9ac profiles of TCA cycle-related genes in hippocampal astrocytes of APOE3 and APOE4 FIB mice. Shown are genomic regions corresponding to *Acly* and *Dlat*. *Acly; ATP Citrate Lyase*.

Given that genes involved in glycolysis and the TCA cycle were among the most prominently dysregulated in the bulk HC transcriptome following fibril injection, we next examined their epigenomic profiles. Overall, we found widespread APOE4-associated hyperacetylation of H3K9ac-enriched genomic regions in APOE4 FIB astrocytes compared to those from APOE3 FIB (14,693 vs. 1,748) and APOE4 PBS (15,014 vs. 2,865) mice **(Figure S5H)**. This hyperacetylation was also evident across genomic regions associated with the TCA cycle, relative to APOE3 FIB **(Figure 3H, I)** and APOE4 PBS astrocytes **(Figure S5I, J)**. Once again, this epigenomic signature mirrored the gene expression pattern observed in bulk HC, supporting altered energy metabolism regulation in astrocytes in response to APOE4 and α-synuclein pathology.

### Distinct transcriptomic landscapes in APOE3 and APOE4 astrocytes under baseline and in response to α-synuclein fibrils

To investigate how APOE4 modulates astrocytic responses to pathological protein aggregates, we performed RNA-seq on hippocampal astrocytes from APOE3 and APOE4 mice injected with either PBS or α-synuclein FIB **(Figure S2C)**. Sample stratification was observed along PC2 in the PCA **(Figure S6A)**. We verified the cellular purity of isolated astrocytes by quantifying the expression of canonical cell-type markers across all experimental conditions. All revealed a predominant expression of key astrocytic genes (*Slc1a3*, *Atp1b2*, *Gfap*, *Aldh1l1*), with near-baseline detection of markers for oligodendrocytes (*Mbp*, *Sox10*, *Olig1*, *Olig2*), neurons/synapses (*Dlg4*, *Map2*, *Syp*, *Rbfox3*), and microglia (*Itgax*, *Aif1*) **(Figure S6B)**.

Differential gene expression analysis revealed profound transcriptomic shifts driven predominantly by APOE genotype and to a lesser extent by α-synuclein FIB exposure. At baseline (PBS), APOE4 astrocytes exhibited 196 upregulated and 491 downregulated genes compared to APOE3 controls **(Figure S6C)**, in line with the predominance of deacetylated genomic regions in these astrocytes, as reported above. Gene ontology analysis revealed that genes downregulated in baseline APOE4 astrocytes were primarily associated with ubiquitin-dependent catabolic pathways, whereas upregulated genes were enriched for macromolecular biosynthesis and translation-related processes **(Figure S6D)**. Upon fibrillar challenge (FIB), the differential transcriptomic landscape between APOE4 and APOE3 astrocytes shifted dramatically (507 upregulated and 285 downregulated genes; **Figure S6C**), with APOE4 FIB astrocytes exhibiting a striking downregulation of cholesterol and sterol biosynthetic pathways, alongside a distinct upregulation of neuronal projection guidance, axonogenesis, and synapse assembly processes **(Figure S6E)**.

### α-synuclein fibrils drive metabolic, excitability-related and neuroinflammatory transcriptomic signatures in APOE4 astrocytes

To further delineate the transcriptomic responses to APOE4 and α-synuclein fibril challenge, we performed Gene Set Enrichment Analysis (GSEA) across APOE3 and APOE4 astrocytes under PBS and FIB conditions. We initially identified distinct metabolic and structural signatures in APOE4 compared to APOE3 astrocytes at baseline (PBS). APOE4 astrocytes exhibited a robust upregulation of bioenergetic pathways marked by a broad enrichment in TCA cycle (NES=+2.9, p-adj=2.910^−5^), oxidative phosphorylation (OXPHOS) (NES=+6.3, p-adj=2.310^−9^), mitochondrial translation (NES=+6.7, p-adj=6.310^−9^), including mitochondrial respiratory chain assembly (NES=+5.1, p-adj=6.310^−9^), and glycolytic/gluconeogenic genes (NES=+3.7, p-adj=10^−5^) **(Figure 4A-C)**. This metabolic surge was accompanied by upregulation of ribosomal genes (NES=+7.4, p-adj=2.310^−9^) and protein degradation pathways (proteasome (NES=+4.7, p-adj=2.310^−9^) and macroautophagy (NES=-4.3, p-adj=6.310^−9^) **(Figure 4B; S7A)**. Conversely, structural and cell-matrix interaction pathways were significantly downregulated, including extracellular matrix (ECM)-receptor interactions (NES=-4.4, p-adj=2.310^−9^) and focal adhesion (NES=-4.6, p-adj=2.310^−9^) **(Figure 4A, B)**.

**Figure 4.**
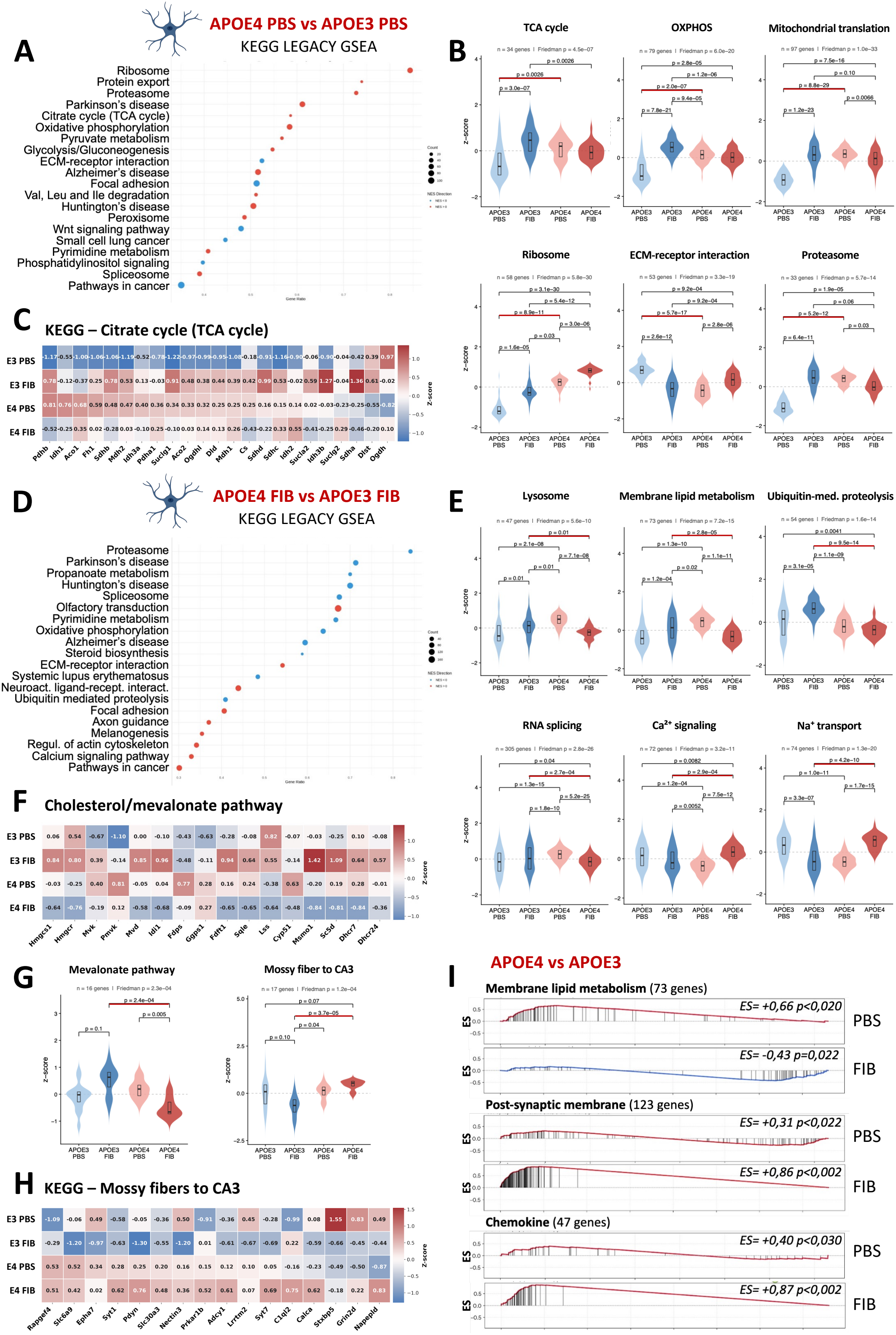
Transcriptional changes induced by APOE4 in hippocampal astrocytes at baseline (PBS) and following α-synuclein fibril (FIB) exposure. **(A)** Top 20 significantly enriched terms identified by GSEA (KEGG_LEGACY) of RNA-seq data from hippocampal astrocytes of 5–6-month-old APOE4 PBS vs APOE3 PBS mice (Normalized Enrichment Score NES ≥ 1.6, adjusted P < 0.01). **(B)** Violin plots showing mean RNA-seq z-score values for genes belonging to pathways significantly enriched (GSEA) in astrocytes from APOE4 PBS mice. Z-scores across experimental groups were assessed using a Friedman test with Dunn’s post-hoc test (Holm-corrected); adjusted p-values ≤ 0.1 are shown. **(C)** Heatmap showing relative expression levels (z-scores) of core enzymatic transcripts involved in the tricarboxylic acid (TCA) cycle (*Pdhb*, *Idh1*, *Aco1*, *Fh1*, *Sdhb*, *Mdh2*, *Idh3a*, *Pdha1*, *Suclg1*, *Aco2*, *Ogdhl*, *Dld*, *Mdh1*, *Cs*, *Sdhd*, *Sdhc*, *Idh2*, *Sucla2*, *Idh3b*, *Suclg2*, *Sdha*, *Dlst*, *Ogdh*). Rows display mean values across conditions. Expression values are centered and normalized per gene, with blue indicating reduced expression and red indicating elevated expression. Cell labels indicate the exact z-scores values. **(D)** Top 20 significantly enriched terms identified by GSEA (KEGG_LEGACY) of RNA-seq data from hippocampal astrocytes of 5–6-month-old APOE4 FIB vs APOE3 FIB mice (Normalized Enrichment Score NES ≥ 1.6, adjusted P < 0.01). **(E)** Violin plots showing mean RNA-seq z-score values for genes belonging to pathways significantly enriched (GSEA) in astrocytes from APOE4 FIB mice. Z-scores across experimental groups were assessed using a Friedman test with Dunn’s post-hoc test (Holm-corrected); adjusted p-values ≤ 0.1 are shown. **(F)** Heatmap showing relative expression levels (z-scores) of 16 genes defining the mevalonate/ cholesterol biosynthesis pathway *(Hmgcs1, Hmgcr, Mvk, Pmvk, Mvd, Idi1, Fdps, Ggps1, Fdft1, Sqle, Lss, Cyp51, Msmo1, Sc5d, Dhcr7, Dhcr24)*. **(G) Left panel:** Violin plot showing mean RNA-seq z-score values for 16 genes defining the mevalonate pathway in hippocampal astrocytes from APOE3 and APOE4 mice injected with PBS or FIB. Friedman test with Dunn’s post-hoc test (Holm-corrected); adjusted p-values ≤ 0.1 are shown. **Right panel:** Violin plot showing mean RNA-seq z-score values for 17 genes associated with the hippocampal mossy fiber-to-CA3 transmission. Friedman test with Dunn’s post-hoc test (Holm-corrected); adjusted p-values ≤ 0.1 are shown. **(H)** Heatmap showing relative expression levels (z-scores) of genes associated with the hippocampal mossy fiber-to-CA3 transmission (*Rapgef4*, *Slc6a9*, *Epha7*, *Syt1*, *Pdyn*, *Slc30a3*, *Nectin3*, *Prkar1b*, *Adcy1*, *Lrrtm2*, *Syt7*, *C1ql2*, *Calca*, *Stxbp5*, *Grin2d*, *Napepld*). **(I)** GSEA enrichment plots illustrating the expression profiles of the Membrane lipid metabolism, Post-synaptic membrane and Chemokine pathways when comparing APOE4 and APOE3 astrocytes under baseline (PBS) and fibril (FIB) conditions. Running enrichment scores (ES) are plotted along the ranked gene list, with vertical black bars marking the position of pathway-associated genes. Raw ES values range from −1.0 and +1.0. The ranking of the whole transcriptome for each comparison is shown in Figure S7C.

α-synuclein fibril exposure in APOE3 astrocytes (APOE3 FIB vs. APOE3 PBS) largely recapitulated the transcriptomic profile observed in APOE4 astrocytes at baseline **(Figure 4B-D)**. Fibril exposure additionally induced upregulation of proteasome- and ubiquitin-related pathways, underscoring an intensified engagement of the ubiquitin-proteasome system against aggregate stress **(Figure 4E; S7B)**, and showed a trend toward increased cholesterol biosynthesis **(Figure 4F, G)**. Together, these transcriptional changes are suggestive of an adaptive metabolic response of APOE3 astrocytes to pathological fibrils. Strikingly, APOE4 astrocytes exhibited a failure of metabolic and bioenergetic maintenance following α-synuclein FIB challenge **(Figure 4C-F; S7C)**. In contrast to APOE3 astrocytes, FIB exposure in APOE4 astrocytes promoted downregulation of OXPHOS, mitochondria-related pathways, cholesterol biosynthesis, as well as steroid biosynthesis (NES=-2.6, p-adj=0,0007), membrane lipid metabolism (NES=-1.9, p-adj=0,022), ubiquitin-mediated proteolysis (NES=-2.6, p-adj=0,0007) and RNA splicing (NES=-2.4, p-adj=0,002) **(Figure 4B-F; S7C)**.

Further analyses revealed that APOE4 FIB astrocytes underwent a prominent shift towards a neuronal and synaptic gene expression program, a signature mostly absent under baseline conditions and even suppressed in APOE3 FIB astrocytes. Specifically, gene expression in APOE4 FIB astrocytes presented significant enrichment of calcium signalling (NES=+2.6, p-adj=0,0006) and sodium transport pathways (NES=+1.9, p-adj=0,03), as well as axon guidance, potassium transport and excitatory synapse **(Figure 4E; S7A)**. Heatmap quantification of the mossy fiber-to-CA3 gene set revealed a marked, selective induction of synaptic transporters, receptors, and vesicle trafficking transcripts (*Rapgef4*, *Slc6a9*, *Epha7*, *Syt1*, *Pdyn*, *Slc30a3*, *Grin2d*) exclusively in APOE4 FIB astrocytes **(Figure 4G, H)**. This neuron-like, hyperexcitability-related signature was further substantiated by GSEA comparing APOE4 FIB and APOE3 FIB astrocytes. Significantly enriched gene sets included excitatory synapse (ES = +0.88, p = 0.002), post-synaptic membrane (ES = +0.86, p = 0.002), Mossy fiber to CA3 (ES = +0.87, p = 0.002), ion transport machinery (Na+ transport, ES = +0.52, p < 0.002; K+ transport, 62 genes, ES = +0.60, p < 0.002), calcium signalling (ES = +0.57, p < 0.004) and axon guidance (ES = +0.87, p = 0.002) **(Figure 4I; S7A, D)**. In summary, GSEA revealed a distinct transcriptomic shift in APOE4 astrocytes following fibril challenge, marked by a reversal from baseline upregulation to downregulation of membrane lipid metabolism (ES from +0,66 to −0,43) and a strong induction of neuronal/synaptic signatures (ES from +0,31 to +0,86) **(Figure 4I)**. Additionally, chemokine signalling showed mild baseline enrichment in APOE4 astrocytes (ES = +0.40, p < 0.030) that was further amplified following fibril challenge (ES from +0,40 to +0,87), as was MAPK signalling, highlighting a transition towards a compromised metabolic and inflammatory transcriptional phenotype in APOE4 FIB astrocytes **(Figure 4I; S7A)**

### α-synuclein fibrils promote the emergence of glutamatergic synapse-associated epigenomic profile in hippocampal astrocytes of APOE4 carriers

To investigate the epigenomic signatures underlying this aberrant hyperexcitability-associated transcriptional state, we next profiled histone acetylation in hippocampal astrocytes from APOE4 FIB-injected mice compared to those from APOE4 PBS controls. Overall, we observed a widespread increase in H3K27 and H3K9 acetylation in APOE4 FIB astrocytes **(Figure S8A, B)**. Strikingly, synapse-related signatures were readily observed among the H3K9ac and H3K27ac-enriched genomic regions (modulation of chemical synaptic transmission and glutamatergic synapse), alongside those involved in chromatin remodelling, transcription and neurodevelopment **(Figure 5A, B)**. de Ceglia and colleagues previously described nine molecularly distinct clusters of hippocampal astrocytes, including one expressing synaptic-like glutamate-release machinery^83^. Intersecting the marker genes of this glutamatergic astrocyte population with hyperacetylated genes in APOE4 FIB astrocytes revealed an overlap of 350 genes **(Figure 5C)** that were functionally enriched for glutamate receptor activity and transmission across chemical synapses and included the glutaminase *(Gls)* gene **(Figure 5D).** Additionally, synaptotagmin-1 *(Syt1)* and Vesicle-Associated Membrane Protein 2 *(Vamp2)*, markers of “glutamatergic astrocytes” involved in glutamate release, showed increased H3K9ac levels in APOE4 FIB astrocytes **(Figure 5E)**. Together, this suggests a shift towards glutamate production and excretion in astrocytes from APOE4 FIB-injected animals. We further examined H3K27me3 levels in astrocytes under these conditions (**Figure S8C**). Genes annotated to genomic regions that gained accessibility through H3K27me3 loss displayed a functional profile resembling that of hyperacetylated genes, including roles in glutamatergic synapse and transmission across chemical synapses **(Figure 5F)**. Moreover, 251 H3K27me3-depleted genes also exhibited H3K27ac- and H3K9ac-gain **(Figure 5G),** identifying a subset of euchromatinized genes strongly associated with glutamatergic transmission **(Figure 5H, Figure S8D)**. Importantly, integration with the RNAseq data revealed that these genes were significantly upregulated in APOE4 FIB astrocytes relative to both APOE3 FIB and APOE4 PBS astrocytes **(Figure 5I)**, indicating epigenomic-transcriptomic concordance. Also, genes significantly upregulated in APOE4 astrocytes following fibril injection showed the highest fold enrichment for astrocyte subtypes expressing synaptic (clusters 0 and 4) and glutamate signalling-related transcripts (clusters 4 and 6), as defined by Sadick and colleagues^75^ **(Figure S8E)**. These subtypes were identified across both human and mouse datasets, highlighting the potential translational relevance of here described APOE4 FIB astrocyte profile. Expression of the glutamate transporters *Slc1a2* and *Slc1a3*, and glutamine synthetase *Glul*, remained unchanged in APOE4 FIB astrocytes, indicating that the observed transcriptional signature does not correspond to a neuroprotective glutamate-buffering response. However, these astrocytes showed increased expression of glutaminase (*Gls2*; p=0.005 vs APOE3 FIB), converting glutamine to glutamate, glutamate dehydrogenase (*Glud1*; p=0.04), catalysing the reversible conversion of glutamate to α-ketoglutarate (α-KG) and SNAT2 glutamine transporter (*Slc38a2*; p=4.3 × 10⁻^6^) **(Figure S8F)**.

**Figure 5.**
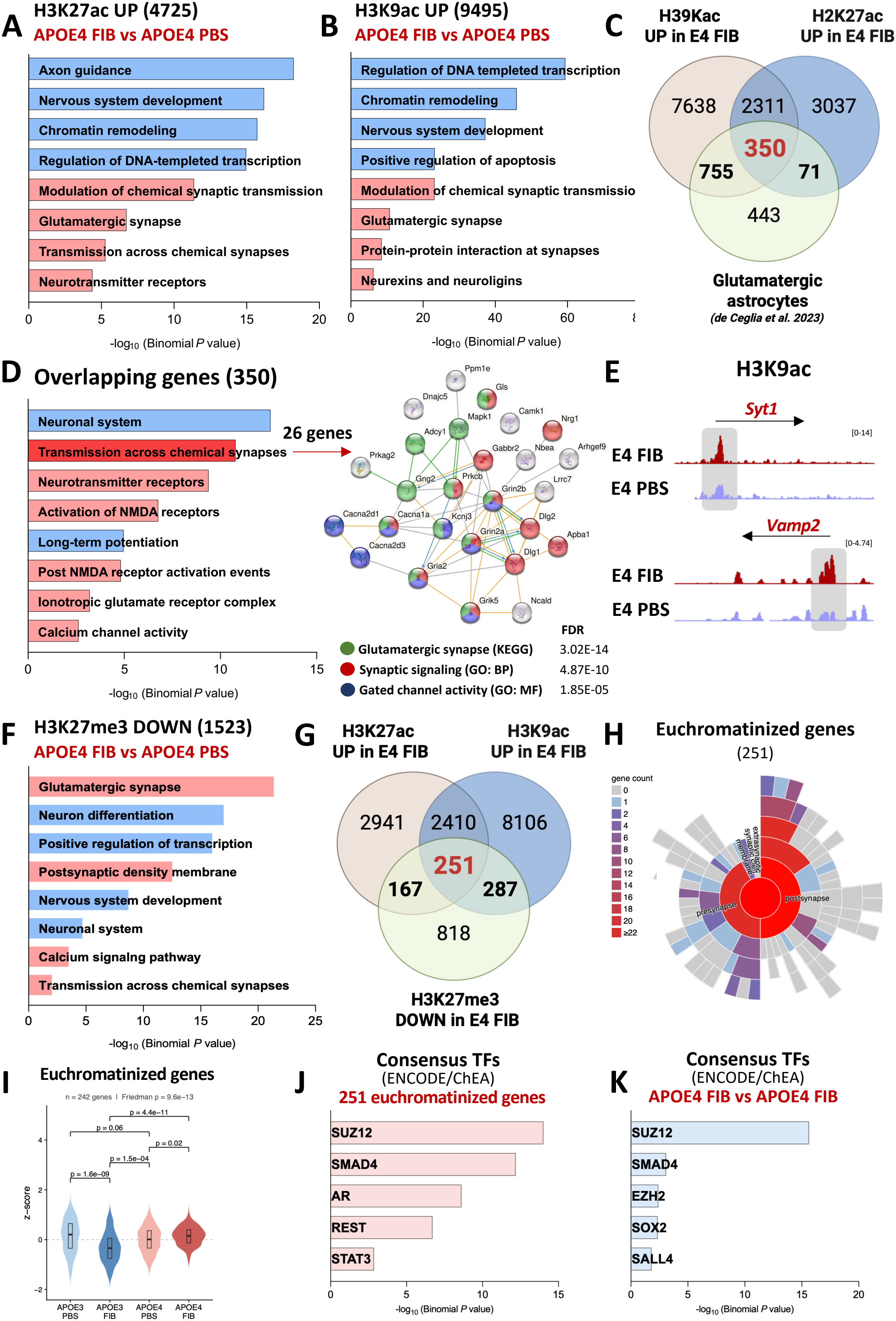
α-synuclein fibrils remodel chromatin at glutamatergic synapse-associated genes in hippocampal astrocytes of APOE4 mice. **(A)** Functional pathways (DAVID) associated with H3K27ac-enriched genes in astrocytes from APOE4 FIB mice (FDR 10^−4^). These highlight modulation of chemical synaptic transmission (GO: BP), glutamatergic synapse (KEGG), transmission across chemical synapses (Reactome) and neurotransmitter receptors (Reactome) (red bars). **(B)** Functional pathways (DAVID) associated with H3K9ac-enriched genes in astrocytes from APOE4 FIB mice (FDR 10^−4^). These highlight modulation of chemical synaptic transmission (GO: BP), glutamatergic synapse (KEGG), protein-protein interaction at synapses (Reactome) and neurexins and neuroligins (Reactome) (red bars). **(C)** Venn diagram showing the overlap between H3K27ac- and H3K9ac-enriched genes in astrocytes of APOE4 FIB mice and genes defining the *‘Glutamatergic astrocytes’*, reported by *de Ceglia et al. 2023*. **(D) Right panel:** Functional pathways (DAVID) associated with 350 overlapping genes, highlighting transmission across chemical synapses, neurotransmitter receptors, activation of NMDA receptors, post NMDA receptor activation events (Reactome), ionotropic glutamate receptor complex (GO cellular component; GO CC) and calcium channel activity (GO molecular function; GO MF) (red bars). **Left panel:** STRING network of 26 genes associated with transmission across chemical synapses. **(E)** IGV genome browser tracks of representative H3K9ac profiles of *‘Glutamatergic astrocytes’* marker genes in hippocampal astrocytes of APOE3 and APOE4 FIB mice. *Syt1; synaptotagmin 1, Vamp2; vesicle-associated membrane protein 2*. **(F)** Functional pathways (DAVID) associated with H3K27me3-depleted genes in astrocytes from APOE4 FIB mice (FDR 10^−4^). These highlight glutamatergic synapse and postsynaptic density membrane (GO: CC), calcium signaling (KEGG) and transmission across chemical synapses (Reactome) (red bars). **(G)** Venn diagram showing the overlap between H3K27ac-/H3K9ac-enriched and H3K27me3-depleted genes in astrocytes from APOE4 FIB mice. **(H)** Functional annotation of 251 H3K27ac/H3K9ac-enriched and H3K27me3-depleted genes in astrocytes from APOE4 FIB (vs APOE4 PBS) mice, SYNGO GO: CC showing strong relation to pre- and postsynaptic compartments. **(I)** Violin plot showing mean RNA-seq z-score values of 251 euchromatinized genes in astrocytes from APOE3 and APOE4 PBS or FIB injected mice. Friedman test with Dunn’s post-hoc test (Holm-corrected); adjusted p-values ≤ 0.1 are shown. **(J)** Transcription factor analysis (ENCODE and ChEA Consensus TFs) of 251 euchromatinized genes in astrocytes from APOE4 FIB mice. **(K)** Transcription factor analysis (ENCODE and ChEA Consensus TFs) of 507 upregulated genes in astrocytes from APOE4 FIB (vs APOE3 FIB) mice.

H3K27ac-enriched and H3K27me3-depleted genes in APOE4 FIB astrocytes showed enrichment for DNA-binding motifs of Suppressor of zeste 12 (SUZ12), a core subunit of the Polycomb repressive complex 2 (PRC2) **(Figure 5J; S8G)**. H3K27me3-depleted genes were also enriched for DNA-binding motifs of Enhancer of Zeste Homolog 2 (EZH2), the catalytic subunit of PRC2, and Jumonji, AT Rich Interactive Domain 2 (JARID2), a PRC2 cofactor **(Figure S8F)**, suggesting a reduction of PRC2-mediated repression in APOE4 FIB astrocytes. Loss of PRC2 activity was associated with increase in H3K27ac at promoters previously marked by H3K27me3^84–86^, which is analogous to the pattern observed at exocytosis- and glutamatergic synapse–related genes in APOE4 FIB astrocytes. Moreover, genes significantly upregulated in APOE4 FIB astrocytes were strongly enriched for SUZ12-mediated regulation **(Figure 5K)**, highlighting the loss of PRC2-mediated repression as a nexus between epigenomic remodelling and transcriptional dysregulation in APOE4 FIB astrocytes. Together, these findings support the emergence of a glutamatergic astrocyte phenotype in APOE4 FIB mice, potentially driven by altered PRC2-mediated epigenomic regulation.

### Transcriptomic profiling reveals baseline cholesterol compensation and fibril-induced bioenergetic collapse in APOE4 hippocampal neurons

Given the central role and intricate interplay of astrocyte-neuron interactions in regulating the metabolic pathways altered in APOE4 hippocampal astrocytes, both at baseline and following α-synuclein challenge, we next investigated how these perturbations reflect on the signatures of hippocampal neurons. Following NeuN-targeted FANS, the highly enriched neuronal population was subjected to RNA-seq **(Figure S9A; S2D)**. PCA did not show a clear segregation of groups **(Figure S9B)**, suggesting that the experimental conditions did not induce major shifts in the overall neuronal transcriptomic landscape. The purity of neuronal population was further assessed by examining the expression of cell-type markers, which revealed marked enrichment of neuronal markers *(Rbfox3*, *Map2)*, confirming successful isolation of high-purity neuronal population **(Figure S9C)**. Interestingly, *Snca* expression was highest in the APOE4 FIB group **(Figure S9C)**.

To determine whether the astrocytic lipid transport deficits associated with APOE4 are accompanied by intrinsic changes in neuronal lipid and cholesterol biosynthesis, we first examined these pathways under baseline conditions (PBS). Comparing APOE4 PBS to APOE3 PBS neurons revealed a consistent trend towards increase of *de novo* cholesterol biosynthesis via the mevalonate pathway in APOE4 neurons, possibly reflecting a cell-autonomous compensation for deficient non-cell-autonomous cholesterol delivery **(Figure 6A-C; S9D)**. In contrast, following α-synuclein challenge, APOE4 neurons showed significant downregulation of MVA pathway genes **(Figure 6A-C; S9D)**. This baseline increases of MVA pathway gene expression in APOE4 neurons was also evident in the HC of age- and sex-matched APOE4 KI mice from an independent single-nucleus RNA sequencing (snRNA-seq) dataset **(Figure S9D).** Notably, this signature was accompanied by concomitant downregulation of these genes in oligodendrocytes and astrocytes^44^ **(Figure S9D)**, further corroborating the compensatory neuronal response to sustain cholesterol demands amid impaired metabolic support. Moreover, this metabolic realignment observed in baseline APOE4 neurons was further supported by GSEA, which identified significant upregulation of fatty acid metabolic processes (NES = +2.26, p-adj = 0.009), alongside enrichment of ECM–receptor interactions (NES = +2.68, p-adj = 0.0004) **(Figure 6C, D)**. This metabolic reallocation towards lipid self-reliance appeared to have come at a substantial functional cost. APOE4 neurons at baseline exhibited a widespread repression of core neuronal programs **(Figure 6C, D; S10A)**, highlighted by the collapse of synaptic architecture and plasticity, including post-synaptic specialization (NES=-6.90, p-adj=7.2e-09), long-term potentiation (LTP, NES=-2.99, p-adj=0.0001), calcium signalling (NES=-2.34, p-adj=0.004), and MAPK signalling NES = −3.95, p-adj=1.8e-08). This was accompanied by reduced enrichment of gene sets associated with essential homeostatic processes, including RNA splicing (NES = −2.93, p-adj=0.0002), ubiquitin-mediated proteolysis (NES = −2.01, p-adj=0.004) and endocytosis (NES=-2.81, p-adj=0.0004). Concurrently, APOE4 neurons at baseline engaged innate defence mechanisms, marked by elevated cytokine production and NOD-like receptor (NLR) signalling (NES=+2.52, p-adj=0.002) as well as cytokine–cytokine receptor interactions (NES=+2.46, p-adj=0.001). Remarkably, central bioenergetic pathways, including glycolysis and TCA cycle, remained unaffected at baseline **(Figure S10B)**, suggesting that APOE4 drives an intrinsic metabolic switch towards lipid self-sufficiency that compromises gene programs supporting synaptic architecture and activity.

**Figure 6.**
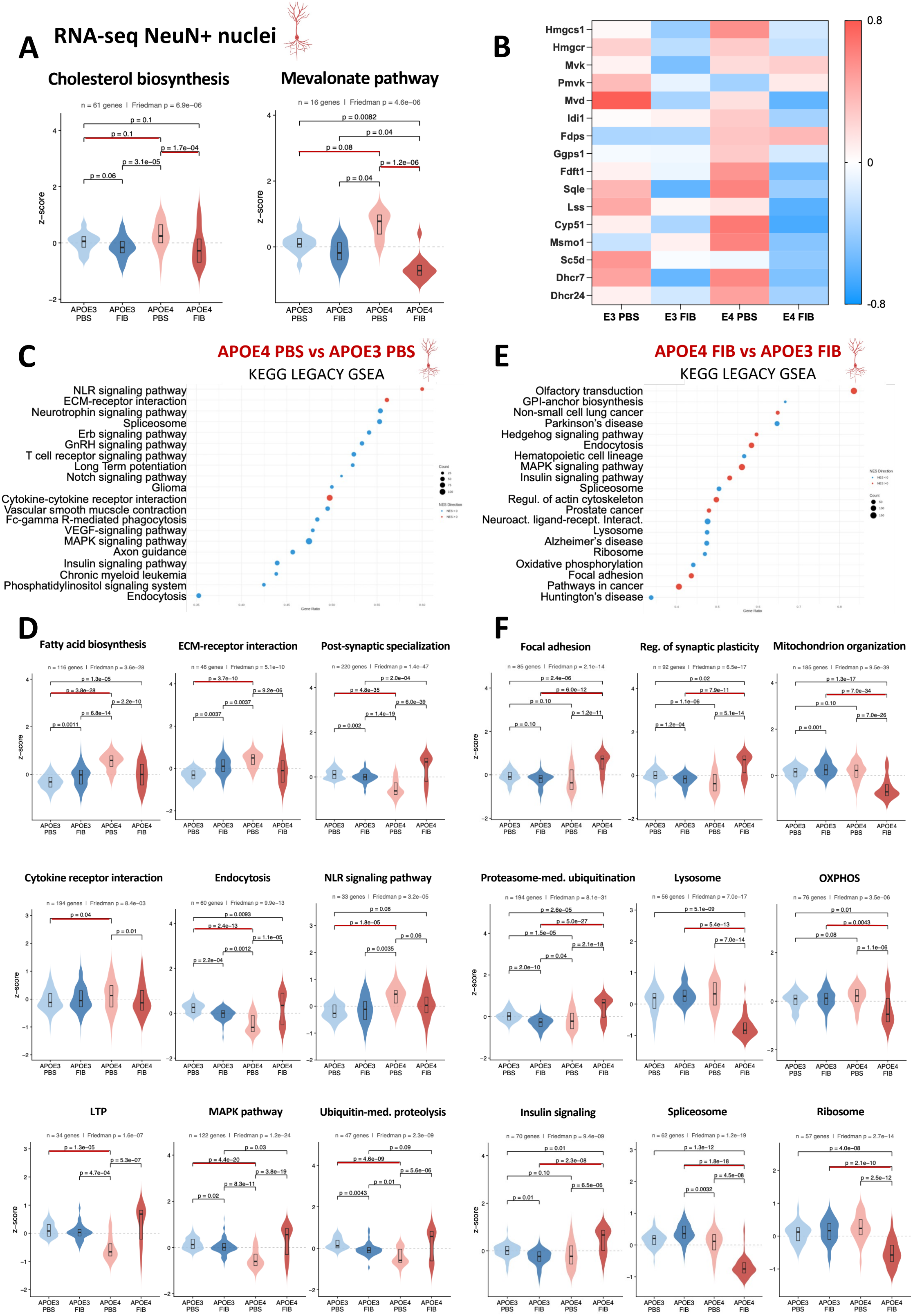
Transcriptomic profiling of hippocampal neurons uncovers baseline cholesterol compensation and α-synuclein fibril-induced bioenergetic collapse in APOE4 carriers. **(A)** Violin plots of NeuN+ mean RNA-seq z-score values for 60 genes defining cholesterol biosynthesis (GO; **left panel**) and 16 defining mevalonate pathway (**right panel**) in 5–6-month-old APOE3 and APOE4 mice injected with PBS or FIB. Friedman test with Dunn’s post-hoc test (Holm-corrected); adjusted p-values ≤ 0.1 are shown. **(B)** Heatmap of NeuN+ mean RNA-seq z-score values of mevalonate pathway genes in APOE4 and APOE3 mice injected with PBS or FIB. Z-score scale is shown on the right (blue, downregulated; red, upregulated). **(C)** Top 20 significanty enriched terms identified by GSEA (KEGG_LEGACY) of RNA-seq data from hippocampal neurons of APOE4 PBS vs APOE3 PBS mice (Normalized Enrichment Score NES ≥ 1.6, adjusted P < 0.01). **(D)** Violin plots showing mean RNA-seq z-score values for genes belonging to pathways significantly enriched (GSEA) in neurons from APOE4 PBS mice. Z-scores from each experimental group is assessed using a Friedman test with Dunn’s post-hoc test (Holm-corrected); adjusted p-values ≤ 0.1 are shown. **(E)** Top 20 significantly enriched terms identified by GSEA (KEGG_LEGACY) of RNA-seq data from hippocampal neurons of APOE4 FIB vs APOE3 FIB mice (Normalized Enrichment Score NES ≥ 1.6, adjusted P < 0.01). **(F)** Violin plots showing mean RNA-seq z-score values for genes belonging to pathways significantly enriched (GSEA) in neurons from APOE4 FIB mice. Z-scores across experimental groups were assessed using a Friedman test with Dunn’s post-hoc test (Holm-corrected); adjusted p-values ≤ 0.1 are shown.

Upon α-synuclein fibril challenge (APOE4 FIB vs. APOE3 FIB), APOE4 neurons underwent a pronounced transcriptomic shift towards an acutely reactive, stress-engaged state. This response was characterized by robust enrichment of pathways governing fibril uptake and cellular stress responses, led by endocytosis (NES=+2.46, p-adj=0.002) **(Figure 6E; S10C)**, focal adhesion (NES=+2.19, p-adj=0.001) and MAPK signalling (NES=+2.43, p-adj=0.004) **(Figure 6E, F).** Rather than exhibiting broad transcriptional silencing, APOE4 neurons under fibrillar stress showed positive enrichment of gene sets associated with synaptic plasticity, including long-term potentiation (LTP; NES=+2.02, p-adj=0.003) **(Figure 6D)**, regulation of synaptic plasticity (NES=+3.18, p-adj=0.0005), insulin signalling (NES=+2.48, p-adj=0.002) **(Figure 6E, F)** and post-synaptic density **(Figure S10C)**, a pattern potentially associated with an aberrant hyperexcitable state. Strikingly, this hyperreactive transcriptional response coincided with widespread downregulation of gene sets associated with organellar organization, bioenergetics and cellular processing, including mitochondrion organization (NES=-3.27, p-adj=0.0002), OXPHOS (NES=-2.62, p-adj=0.002), lysosomal clearance (NES=-2.57, p-adj=0.002), ribosomal translation (NES=-2.66, p-adj=0.002) and spliceosomal processing (NES=-2.46, p-adj=0.003) **(Figure 6E, F; S10C)**. Together, these findings demonstrate that fibrillar challenge shifts APOE4 neurons towards a hyperexcitable, stress-responsive state where widespread downregulation of mitochondrial, lysosomal and bioenergetic transcriptional programs potentially contributes to heightened neuronal vulnerability.

### APOE4-associated H3K27ac depletion at mitochondrial and synaptic loci in hippocampal neurons

To assess APOE genotype- and fibril-dependent epigenomic remodelling, we profiled H3K27ac across hippocampal neurons from all experimental groups **(Figure S2D)**. Analysis of differential H3K27ac enrichment revealed a strikingly asymmetric response across experimental comparisons, characterised by widespread H3K27ac depletion and gains at only a small fraction of loci **(Figure 7A, D, G, J)**. Hyperacetylated regions consistently yielded low peak counts (approximately 800-1,000 across comparisons) and were enriched for broad morphogenic and developmental signatures in APOE4 FIB neurons **(Figure S11D)**.

**Figure 7.**
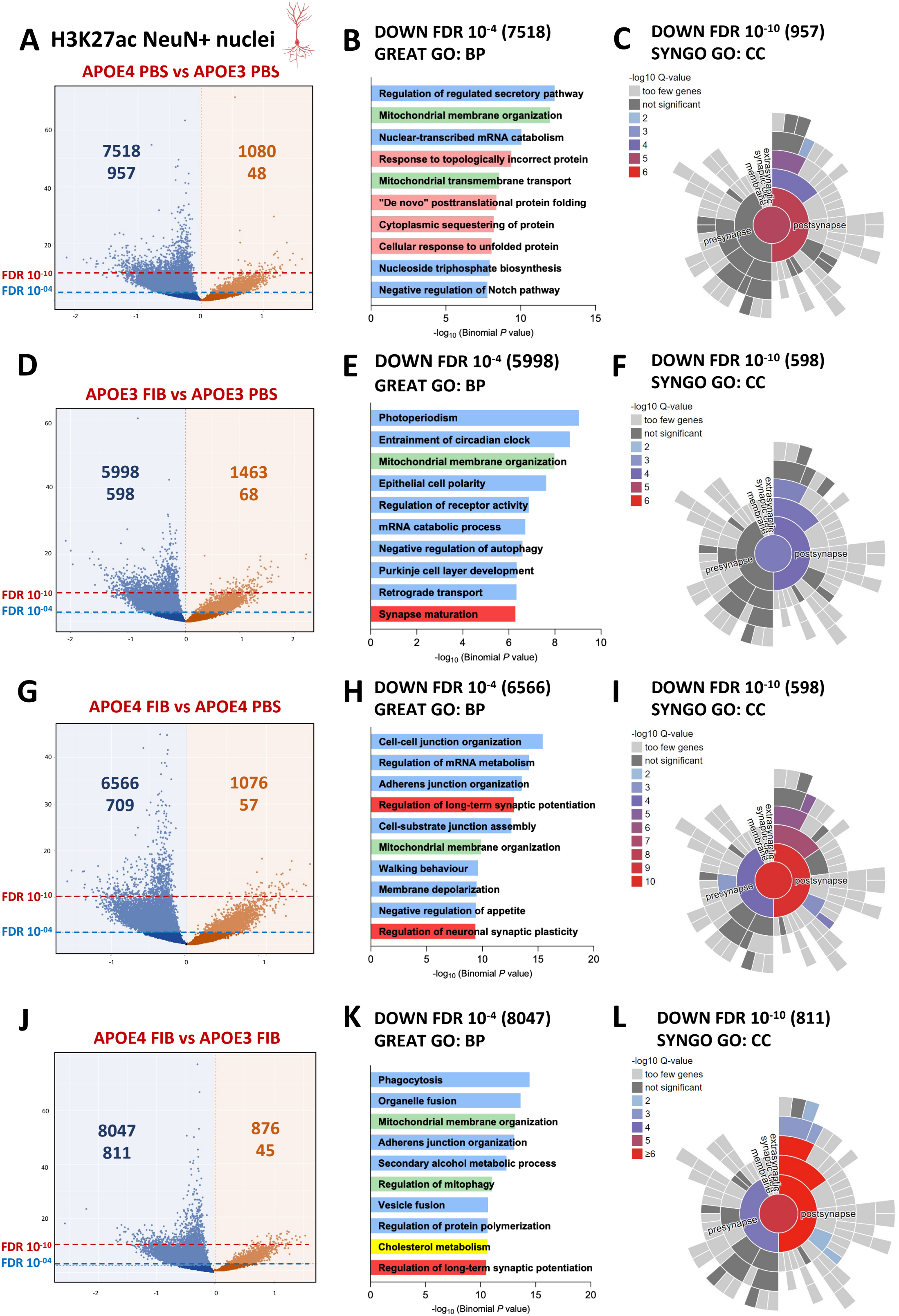
APOE4 and α-synuclein fibrils associate with H3K27ac loss at synapse-related genomic regions in hippocampal neurons. **(A)** Volcano plot showing H3K27ac-dysregulated genomic loci in neurons from 5–6-month-old APOE4 PBS mice (n=2 per group). **(B)** GO biological processes (GREAT) associated with H3K27ac-depleted genomic regions in neurons from APOE4 PBS mice (FDR 10^−4^). They highlight mitochondrial membrane organization and transmembrane transport (green bars), and pathways related to topologically incorrect and unfolded protein response (red bars). **(C)** GO CC annotation of H3K27-depleted genomic regions in neurons from APOE4 PBS mice (FDR 10^−10^) predominantly relates to postsynapse (SYNGO). **(D)** Volcano plot showing H3K27ac-dysregulated genomic loci in neurons from 5–6-month-old APOE3 FIB mice (n=2 per group). **(E)** GO biological processes (GREAT) associated with H3K27ac-depleted genomic regions in neurons from APOE3 FIB mice (FDR 10^−4^). They highlight mitochondrial membrane organization (green bar) and synapse maturation (dark red bar). **(F)** GO CC annotation of H3K27-deacetylated genomic regions in neurons from APOE3 FIB mice (FDR 10^−10^) shows moderate relation to postsynapse (SYNGO). **(G)** Volcano plot showing H3K27ac-dysregulated genomic loci in neurons from 5–6-month-old APOE4 FIB mice (n=2 per group). **(H)** GO biological processes (GREAT) associated with H3K27ac-depleted genomic regions in neurons from APOE4 FIB mice (FDR 10^−4^). They highlight mitochondrial membrane organization (green bars), regulation of long-term synaptic potentiation and neuronal plasticity (dark red bars). **(I)** GO CC annotation of H3K27-depleted genomic loci in neurons from APOE4 FIB mice (FDR 10^−10^) shows relation to pre- and postsynaptic compartments (SYNGO). **(J)** Volcano plot showing H3K27ac-dysregulated genomic loci in neurons of 5–6-month-old APOE4 FIB mice (n=2 per group). **(K)** GO biological processes (GREAT) associated with H3K27ac-depleted genomic regions in neurons from APOE4 FIB mice (FDR 10^−4^). They highlight mitochondrial membrane organization and mitophagy (green bars), regulation of long-term synaptic potentiation (dark red bar), and cholesterol biosynthesis (yellow bar). **(L)** GO CC annotation of H3K27-depleted genomic loci in neurons from APOE4 FIB mice (FDR 10^−10^) shows strong relation to pre- and postsynaptic compartments (SYNGO).

Functional annotation of hypoacetylated genomic regions uncovered distinct biological signatures driven by APOE genotype and fibrillar stress. At baseline (APOE4 PBS vs.

APOE3 PBS; 7,518 depleted peaks), H3K27ac loss was primarily associated with regions governing the misfolded and unfolded protein responses, mitochondrial membrane organization and transmembrane transport **(Figure 7B)**. Fibrillar exposure in APOE3 neurons (APOE3 FIB vs. APOE3 PBS; 5,998 depleted peaks) was associated with H3K27ac depletion at regions linked to circadian regulation, receptor signalling, mitochondrial membrane organisation and synaptic maturation **(Figure 7E)**. In APOE4 neurons, fibrillar exposure (APOE4 FIB vs. APOE4 PBS; 6,566 depleted peaks) directed H3K27ac depletion towards regions associated with cell-cell/adherens junction assembly, mitochondrial organization and regulation of long-term synaptic potentiation (LTP) and neuronal synapse plasticity **(Figure 7H)**. Finally, direct comparison of fibril-challenged neurons (APOE4 FIB vs. APOE3 FIB; 8,047 depleted peaks) highlighted H3K27ac depletion at regions associated with adherens junctions, mitochondrial organization/mitophagy, phagocytosis and regulation of LTP **(Figure 7K)**. Interestingly, H3K27ac loss was also detected at cholesterol metabolism-related loci in fibril challenged APOE4 neurons **(Figure 7K; S10E).** Notably, H3K27ac depletion at these loci **(Figure S10E, F)** coincided with their reduced transcription in APOE4 FIB neurons **(Figure 6A, B)**.

To specifically assess the epigenomic regulation of synaptic architecture in neurons, we analysed stringently hypoacetylated peak subsets (FDR < 10^−10^) using the SynGO database **(Figure 7C, F, I, L; S11G)**. At baseline (APOE4 PBS vs. APOE3 PBS; 957 peaks), hypoacetylation was restricted almost exclusively to regions associated with post-synaptic cellular components **(Figure 7C)**. Following fibrillar challenge, APOE3 neurons (APOE3 FIB vs. APOE3 PBS; 598 peaks) displayed modest hypoacetylation across post-synaptic regions **(Figure 7F)**. In contrast, APOE4 neurons exposed to fibrils (APOE4 FIB vs. APOE4 PBS; 709 peaks, APOE4 FIB vs. APOE3 FIB; 811 peaks) exhibited a more pronounced H3K27ac depletion spanning pre- and post-synaptic compartments and synaptic membrane **(Figure 7I, L, S11G)**. Together, these findings indicate that APOE4 and α-synuclein pathology reshape the H3K27ac landscape at synapse-related genomic regions in hippocampal neurons, with their combined effects disrupting epigenomic programs underlying neuronal identity and function.

### Epigenomic erosion and activation of excitability and development-associated genes in APOE4 neurons with α-synuclein pathology

We next assessed the genome-wide distribution of H3K27me3, a repressive histone mark, and focused on APOE4 neurons following fibrillar challenge to further investigate mechanistic effects of APOE4 in DLB pathology. APOE4 FIB neurons showed widespread H3K27me3 depletion compared with PBS controls (7,535 vs. 552), predominantly at regions associated with cell proliferation and developmental processes **(Figure 8A, B)**. Given that the reactivation of developmental genes can reflect a cellular identity loss driven by epigenomic erosion, we evaluated the genome-wide distribution of active H3K27ac and repressive H3K27me3 marks in hippocampal neurons. To this aim, we partitioned the baseline neuronal genome (APOE3 PBS) into euchromatic (36,723 H3K27ac-unique peaks) and facultative heterochromatic (23,916 H3K27me3-unique peaks) domains **(Figure S11A)**. We then generated meta-profiles of H3K27ac and H3K27me3 in APOE4 FIB and APOE4 PBS neurons, revealing widespread H3K27ac depletion across the euchromatin alongside H3K27me3 depletion across the heterochromatin domain, pointing toward concurrent euchromatin compaction and heterochromatic derepression in APOE4 FIB neurons **(Figure 8C)**. This mark-specific remodelling was accompanied by significant upregulation of heterochromatin-associated genes and downregulation of euchromatin-associated ones in APOE4 FIB neurons **(Figure 8D)**. Together, these findings suggest that APOE4 and α-synuclein fibrils promote epigenomic erosion, destabilizing heterochromatin boundaries resulting in aberrant gene derepression. We further examined the genomic distribution of these changes and their functional associations **(Figure S11B-D)**. Overall, H3K27ac-enriched (276) and H3K27me3-depleted (3,086) loci within the heterochromatin were associated with broad developmental pathways. Within the euchromatin, H3K27me3-depleted loci (541) associated with Notch signalling **(Figure S11C)**. H3K27ac-depleted loci predominantly mapped to euchromatin (4,474) and associated with long-term synaptic potentiation, plasticity, and learning/memory. The 151 H3K27ac-depleted loci located within heterochromatin associated with development, stress response and cell adhesion **(Figure S11D)**. Overall, differential H3K27ac and H3K27me3 peaks showed altered genomic distributions relative to their respective genome-wide landscapes, with H3K27ac depletion tending towards intergenic regions (p = 0.07) **(Figure S11E)**. To contextualize the erosion, we cross-referenced our datasets with published cell-type-specific pathological signatures. First, 899 heterochromatin-repressed genes previously reported to be derepressed in AD hippocampal neurons^87^ revealed significant upregulation in baseline APOE4 neurons, with further upregulation following fibril challenge **(Figure S12A)**. This suggests that APOE4 induces a baseline transcriptional dedifferentiation state resembling that observed in AD, which progressively worsens upon synucleinopathy. Given the embryonic transcriptional signature, we asked whether it reflected adult neurogenesis or neuronal dedifferation. While neurogenesis-associated genes were upregulated in APOE4 FIB neurons, markers of adult-born immature neurons were downregulated^88^ **(Figure S12B)**. This uncoupling suggests that developmental gene induction stems from transcriptional dedifferentiation of mature neurons rather than expansion of adult-born progenitors. Assessing the hallmarks of cellular integrity revealed significant downregulation of core maintenance programs, including DNA repair and proteostasis (**Figure S12C,D)**, alongside robust enrichment of a transcriptomic senescence signature defined by *Zhang et al.* (2022)^89^ in APOE4 FIB neurons **(Figure S12E)**. We also observed downregulation of short housekeeping genes alongside upregulation of long neuronal genes in these neurons **(Figure S12F)**, with a gene-length-dependent bias in expression **(Figure S12G).** Notably, this transcriptional profile has been reported in aging and AD neurons from early to late stages^77,90^. Collectively, these findings indicate that APOE4 and α-synuclein fibrils synergistically promote premature neuronal ageing, characterized by epigenomic erosion and a senescent transcriptional profile.

**Figure 8.**
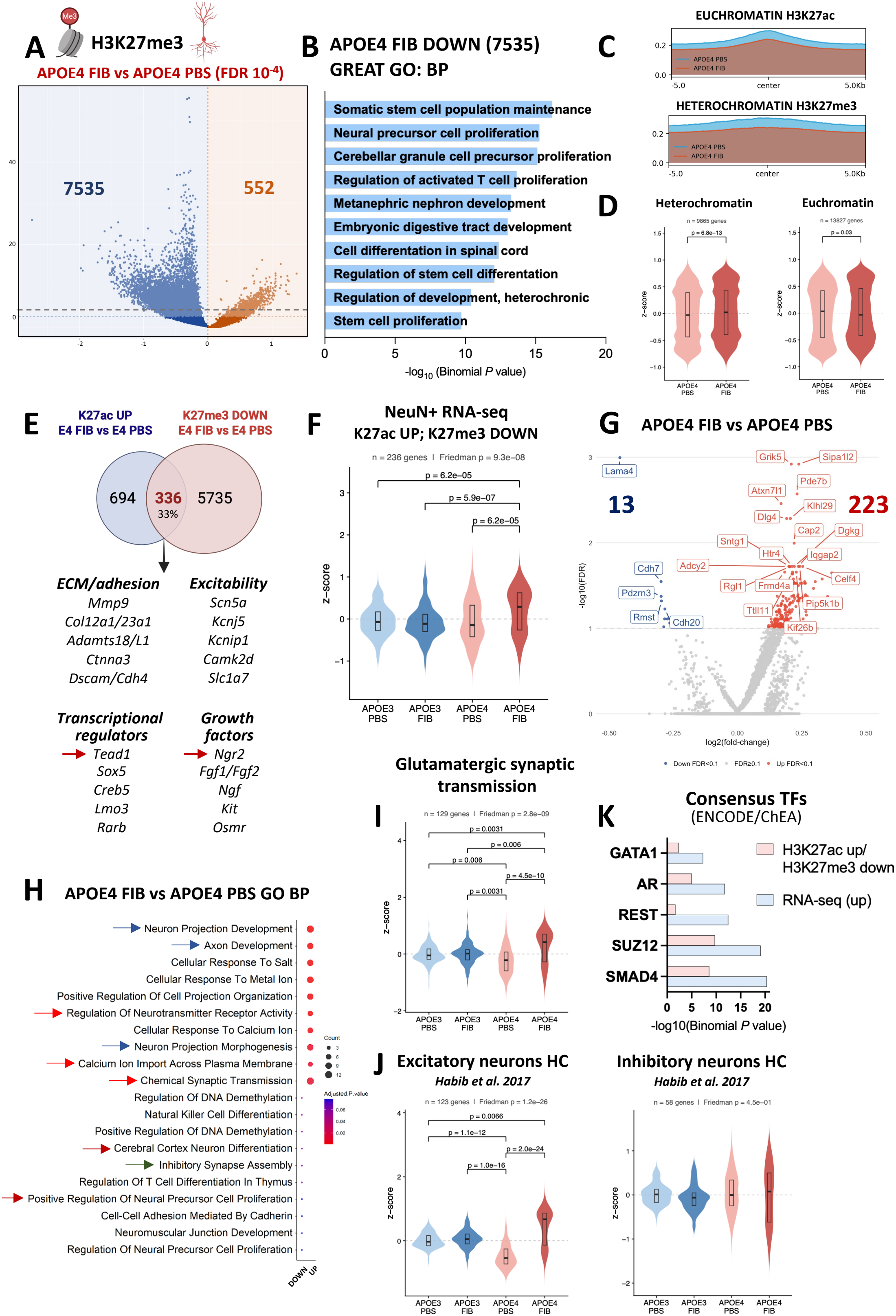
α-synuclein fibrils induce epigenomic reprogramming and activate developmental and excitability-associated genes in hippocampal neurons of APOE4 mice. **(A)** Volcano plot showing H3K27me3-dysregulated genomic loci in hippocampal neurons of 5–6-month-old APOE4 FIB mice (FDR 10^−4^; n=2 per group). **(B)** GO biological processes (GREAT) associated with H3K27me3-depleted genomic regions in hippocampal neurons of APOE4 FIB mice revealed a developmental signature. **(C) Upper panel:** Meta-profiles of H3K27ac-associated genomic regions in neurons of APOE4 PBS and APOE4 FIB mice plotted over euchromatin-defined genomic regions **(Figure S11A)**. **Lower panel:** Meta-profiles of H3K27me3-associated genomic regions in neurons of APOE4 PBS and APOE4 FIB mice plotted over heterochromatin-defined genomic regions **(Figure S11A)**. **(D)** Violin plots of mean RNA-seq z-score values of 10321 genes defining heterochromain and 14032 defining euchromatin **(Figure S11A)** in APOE4 mice injected with PBS or FIB. Wilcoxon signed-rank test; adjusted p-values ≤ 0.1 are shown. **(E)** Overlap between H3K27ac-enriched and H3K27me3-depleted genes in neurons from APOE4 FIB mice. 33% of H3K27ac-enriched genes (336) are also H3K27me3-depleted. Col12a1, Collagen type XII alpha 1 chain; Col23a1, Collagen type XXIII alpha 1 chain; Adamts18, ADAM metallopeptidase with thrombospondin type 1 motif 18; AdamtsL1, ADAMTS-like 1; Ctnna3, Catenin alpha 3; Dscam, DS cell adhesion molecule; Cdh4, Cadherin 4; Scn5a, Sodium voltage-gated channel alpha subunit 5; Kcnj5, Potassium inwardly rectifying channel subfamily J member 5; Kcnip1, Kv channel interacting protein 1; Camk2d, Calcium/calmodulin-dependent protein kinase II delta; Slc1a7, Solute carrier family 1 member 7; Tead1, TEA domain transcription factor 1; Sox5, SRY-box transcription factor 5; Creb5, cAMP responsive element binding protein 5; Lmo3, LIM domain only 3; Rarb, Retinoic acid receptor beta; Nrg2, Neuregulin 2; Fgf1, Fibroblast growth factor 1; Fgf2, Fibroblast growth factor 2; Ngf, Nerve growth factor; Kit, KIT proto-oncogene, receptor tyrosine kinase; Osmr, Oncostatin M receptor. **(F)** Violin plot of mean RNA-seq z-score values of 336 genes (H2K27ac-enriched, H3K27me3-depleted) in neurons from APOE3 and APOE4 mice injected with PBS or FIB. Friedman test with Dunn’s post-hoc test (Holm-corrected); adjusted p-values ≤ 0.1 are shown. **(G)** Volcano plot showing downregulated (13) and upregulated (223) genes in hippocampal neurons from APOE4 mice injected with PBS or FIB (adjusted P < 0.1; n=4 per group). **(H)** Pathway analysis of dysregulated genes in neurons from APOE4 FIB mice. Upregulated pathways include developmental (blue arrows) and synapse-related processes (red arrows). Downregulated pathways include neuronal differentiation, percusor cell proliferation (dark red arrows) and inhibitory synapse assembly (green arrow). **(I)** Violin plot of mean RNA-seq z-score values of 125 genes defining glutamatergic synaptic transmission (GO: BP) in neurons from APOE3 and APOE4 mice injected with PBS or FIB. Friedman test with Dunn’s post-hoc test (Holm-corrected); adjusted p-values ≤ 0.1 are shown. **(J)** Violin plots of mean RNA-seq z-score values of genes defining excitatory **(left panel)** and inhibitory **(right panel)** neuronal markers in the hippocampus (Habib et al. 2017) in neurons from APOE3 and APOE4 mice injected with PBS or FIB. Friedman test with Dunn’s post-hoc test (Holm-corrected); adjusted p-values ≤ 0.1 are shown. **(K)** Transcription factor analysis (ENCODE and ChEA Consensus TFs) of H3K27ac-enriched/H3K27me3-depleted genes (light red) and RNA-seq upregulated genes (light blue) in neurons from APOE4 FIB mice.

We further identified a subset of 336 genes that underwent a repressive-to-active chromatin transition, characterized by H3K27me3 loss and H3K27ac gain **(Figure 8E)**. Notably, these loci spanned multiple functional modules, including extracellular matrix and cell adhesion (ECM/adhesion), Rho-family GTPase and actin remodelling (Rho/actin), transcriptional regulation, growth factor signalling, and neuronal excitability **(Figure 8E)**. The expression of these euchromatinized genes was increased in APOE4 FIB neurons, demonstrating an epigenome-transcriptome coupling **(Figure 8F)**. Among these chromatin-primed loci, *Tead1* and *Nrg2* were also significantly upregulated at the transcriptional level in APOE4 FIB relative to APOE3 FIB neurons **(Figure S12H)**. *Tead1* is a key transcriptional effector of the Hippo–YAP signalling, governing embryonic progenitor proliferation and tissue morphogenesis ^91,92^, whereas *Nrg2* encodes a developmentally regulated growth factor of the neuregulin family that promotes neural progenitor proliferation, dendritic outgrowth, and synaptogenesis^93^. Euchromatinization also encompassed loci involved in neuronal signalling and excitability, including ion channel regulation *(Scn5a, Kcnj5, Kcnip1)*, calcium-dependent signalling *(Camk2d, Camk1g, Camta1, Plcl1)* and glutamatergic transmission *(Slc1a7)*. Together, derepression of these functional modules established an epigenomic foundation for altered ion homeostasis, potentially driving APOE4 neurons into a state of network hyperexcitability under fibrillar stress. Transcriptional analyses confirmed fibril-induced hyperexcitable signature in APOE4 neurons, revealing 223 upregulated genes enriched in neuronal excitability, synaptic transmission and neurotransmitter receptor activity **(Figure 8G, H; S12I)**, including *Gria1* and *Cacna1a* **(Figure S12J)**. Additionally, 125 genes defining glutamatergic synaptic transmission were prominently upregulated in APOE4 FIB neurons relative to other groups **(Figure 8I)**. Enriched terms also included neuronal development and morphogenesis, including *Tead1* and *Nrg2* **(Figure S12H)**, while 13 downregulated genes significantly associated with inhibitory synapse assembly and neuronal differentiation **(Figure 8H)**. This prompted us to examine the expression of hippocampal excitatory and inhibitory neuronal markers defined by *Habib et al.* (2017)^94^, revealing a robust upregulation of excitatory markers in APOE4 FIB neurons, whereas inhibitory ones remained unchanged **(Figure 8J)**. Together, these signatures indicate a disruption of excitatory–inhibitory (E/I) balance in APOE4 FIB mice, observed in early-stage AD^95^, leading to neuronal hyperexcitability, network dysregulation and ultimately neurodegeneration^93^.

Finally, transcription factor motif analyses of euchromatinized (H3K27ac up/ H3K27me3 down) and upregulated protein-coding genes in APOE4 FIB neurons converged on SMAD family member 4 (SMAD4) and SUZ12 as top candidate regulators **(Figure 8K)**. Enrichment of SUZ12 implicates disruption of PRC2-mediated repression in APOE4 FIB neurons, known to promote epigenetic erosion characterized by aberrant reactivation of developmental and maturation programs, a phenomenon observed in aging cells^96–98^. Additionally, REST (RE1-silencing transcription factor) is a master transcriptional repressor and central regulator of neuronal differentiation. REST and SUZ12 emerged as the strongest predicted regulators of upregulated genes in sporadic AD-derived neurons, characterized by accelerated maturation and increased excitability^99^. Notably, these genes significantly overlapped with those upregulated in APOE4 FIB neurons, suggesting shared transcriptional programs between the two **(Figure S12K)**. Nearly half of REST-mediated genes in our dataset were also regulated by SUZ12, as detected in *Meyer et al.* (2019)^99^, and associated with potassium channel activity and synapse **(Figure S12L)**.

## Discussion

APOE4 drives profound, cell-type-specific epigenomic and transcriptomic reprogramming in hippocampal astrocytes and neurons, both at baseline and following exposure to pathological α-synuclein fibrils characteristic of DLB. Rather than acting through a single, discrete cellular defect, APOE4 establishes a sequential cascade of convergent intra- and intercellular vulnerabilities. At baseline, astrocytic impairments in lipid metabolism and proteostasis are accompanied by a metabolically demanding compensatory state in neurons, undermining the maintenance of synaptic function. Upon α-synuclein fibrillar challenge, this compromised astrocyte–neuron equilibrium if further destabilized, culminating in bioenergetic exhaustion, PRC2-associated epigenomic dysregulation, and maladaptive glutamatergic remodelling across both cell types. Together, these alterations point to a molecular landscape that may predispose hippocampal circuits to dysfunction, with implications for neuronal excitability and memory-related processes.

### Astrocyte–neuron lipid uncoupling and proteostatic stress

APOE is a key regulator of astrocyte-neuron cholesterol crosstalk, and APOE4-driven impairments in cholesterol synthesis, efflux, and transport are closely linked to AD pathology^23^. Under baseline conditions, APOE4 hippocampal astrocytes exhibited a pronounced depletion of activating histone acetylation marks (H3K27ac, H3K9ac) at cholesterogenic loci, despite modest transcriptional changes, indicating an early epigenetic vulnerability in cholesterol metabolism. Concurrently, APOE4 neurons exhibited a consisted upward trend in the expression of MVA pathway genes, consisted with a cell-autonomous compensatory response aimed at maintaining endogenous cholesterol synthesis. Reanalysis of hippocampal snRNA-seq data from age-matched APOE4 KI mice further substantiated the increased expression of MVA pathway genes across both excitatory and inhibitory neuronal populations^44^, with a slightly more pronounced expression signature in excitatory ones. Given the substantial energetic and acetyl-CoA requirements of *de novo* cholesterol biosynthesis, we propose that sustained neuronal MVA pathway activation may impose a metabolic trade-off, compromising resources for synaptic maintenance and restricting acetyl-CoA availability for histone acetylation at synaptic genes^27,62^ **(Figure 7)**. However, when challenged with α-synuclein fibrils, which further compromise astrocytic lipid support, APOE4 neurons either fail to mount or rapidly exhaust this compensatory response. Beyond lipid metabolism, ubiquitination and protein quality-control pathways were downregulated in APOE4 astrocytes **(Figure S6D)**. This aligns with the evidence that cholesterol accumulation in APOE4 astrocytes impairs lysosomal proteolysis, hindering α-synuclein clearance and promoting neuronal inclusion seeding^100^. Ultimately, plasma proteomics analyses revealing early-adulthood deficits in proteostasis and ubiquitination in APOE4 homozygotes^101^ further underscore how impaired astrocytic lipid handling and proteostasis may act synergistically to erode synaptic integrity and accelerate synucleinopathy.

Under α-synuclein fibrillar stress, APOE3 astrocytes mounted a bioenergetically adaptive reactive response, whereas APOE4 astrocytes exhibited downregulated cholesterol biosynthesis alongside a failure to engage compensatory metabolic pathways. Although core TCA cycle and glycolytic genes (including *Cs, Aco1, Ogdhl, Suclg1/2* and *Sdhb*), which are normally enriched in murine cortical and hippocampal astrocytes relative to neurons^83,102^, gained H3K9ac and H3K27ac in fibril-treated APOE4 astrocytes, these changes were not accompanied by increased gene expression. Thus, baseline loss of acetylation at cholesterogenic loci may predispose APOE4 astrocytes to downstream bioenergetic dysfunction under fibrillar stress, as chromatin hyperacetylation fails to restore productive transcription or support metabolic homeostasis.

### Astrocytic glutamatergic reprogramming

In response to α-synuclein fibrillar stress, APOE4 astrocytes underwent chromatin opening alongside transcriptional activation of glutamatergic synapse-related genes, resembling the molecular programme of hippocampal astrocytes specialised in glutamatergic gliotransmission^83^. Astrocytic bioenergetic deficits, particularly within the TCA cycle, could directly perturb the glutamate/GABA-glutamine cycle, thereby compromising synaptic glutamate clearance and increasing neuronal vulnerability to excitotoxicity. Notably, SNAT-dependent glutamine uptake and Gls2/Glud1-mediated glutaminolysis are required to fuel pro-inflammatory reactive astrocyte states^103^, aligning with the transcriptional profile of fibril-challenged APOE4 astrocytes. Interestingly, astrocytic glutamatergic signature in our study was enriched for SUZ12- and EZH2-associated motifs, implicating PRC2-mediated regulation. PRC2 preserves cell identity by silencing developmental programs and preventing aberrant plasticity, and its targets are among the earliest derepressed during cellular aging^98^. Large-scale human plasma proteomic analyses have linked APOE4 with accelerated astrocytic aging, a change associated with a threefold increase in AD risk, whereas APOE2 carriers exhibit youthful astrocyte signatures^104^. Together, our findings suggest that α-synuclein fibrillar stress accelerate epigenomic aging in APOE4 astrocytes, accompanied by a maladaptive shift towards a neuron-like glutamatergic phenotype.

### Erosion of neuronal PRC2/REST-mediated repression

A comparable disruption of epigenetic identity was also observed in fibril-challenged APOE4 neurons, characterized by aberrant H3K27ac enrichment within repressive chromatin compartments, H3K27me3 depletion within active compartments, and derepression of developmental genes associated with compromised PRC2-mediated silencing. Age-dependent loss of neuronal PRC2-mediated repression contributes to neurodegeneration^105^, as reported in Huntington’s disease^106,107^, parkinsonism^108^, and AD^99^, consistent with the global epigenomic erosion and developmental gene induction observed in vulnerable entorhinal and hippocampal neurons in late-stage AD^39,41^. Moreover, alterations in nuclear lamina architecture also contribute to age-related loss of cellular identity^98^, a phenomenon observed in sporadic AD and APOE4-expressing iPSC-derived neurons, where it correlates with reduced REST nuclear translocation and chromatin binding^99^. Thus, combined loss of REST- and PRC2-mediated repression may constitute a defining feature of APOE4 neurons, contributing to epigenetic vulnerability and compromised stress responses. This is consistent with the view that APOE4 plays a larger role in age-related cognitive impairment, as evidenced by its association with earlier disease onset and greater resistance of APOE2 excitatory neurons to cellular senescence relative to APOE4 neurons^109^.

### Structural remodelling and E/I imbalance

Within this epigenomically destabilised landscape, fibril-exposed APOE4 neurons exhibited coordinated transcriptional changes suggestive of structural plasticity reprogramming. This signature may reflect an attempt by mature neurons to adapt to altered cellular architecture through cytoskeletal remodelling and synaptic reorganisation. However, under persistent fibrillar stress, this putative compensatory response may prove insufficient to maintain neuronal homeostasis, potentially contributing to the emergence of a senescence-associated signature and synaptic alterations indicative of E/I imbalance in APOE4 neurons.

At the network level, APOE4 neurons exposed to α-synuclein fibrils exhibit downregulation of inhibitory synapse assembly alongside robust upregulation of genes associated with neuronal excitability **(Figure 8H, I)**. Together with the glutamatergic astrocytic signature, these findings suggest that APOE4 shifts hippocampal circuitry towards maladaptive excitatory states and disrupted E/I balance in the context of synucleinopathy. E/I imbalance is associated with epileptiform activity and seizures, which are more prevalent in AD and DLB patients relative to other dementias^110^. APOE4 also induces early hippocampal hyperexcitability, particularly in the CA3 region, where synuclein pathology is pronounced in our model, contributing to subsequent cognitive decline^111^. Although we demonstrate that APOE4 impairs spatial and object-based memory consolidation in SNCA-overexpressing mice, direct electrophysiological and causal studies are needed to establish how cell-type-specific epigenomic and transcriptomic alterations observed in the APOE4 FIB model translate to network dysfunction and cognitive decline.

## Conclusions

In summary, our study establishes a cell-type-specific epigenomic and transcriptomic framework through which APOE4 modulates hippocampal vulnerability to α-synuclein pathology. By extending APOE4 biology beyond amyloid-centric AD models to DLB-like synucleinopathy, our findings highlight astrocyte-neuron metabolic coupling, PRC2-mediated chromatin regulation and E/I balance as interconnected pathways underlying APOE4-associated neurodegeneration, thus broadening the scope of potential therapeutic avenues across APOE4-mediated neurodegenerative disorders.

## Acknowledgments

We thank Olivier Bildstein, Marion Santisteban, Brice Bildstein and Amine Isik (UMR 7364, Strasbourg) for animal care. Sequencing was performed by the GenomEast Platform, a member of the France Genomique consortium (ANR-10-INBS-0009). We would like to thank Claudine Ebel and Muriel Philipps for their support in nuclei sorting at the Cytometry Platform (IGBMC, Strasbourg).

## References

1. McKeith Ian. DialoguesClinNeurosci-6-333. (2004).

2. Klatka, L. A., Louis, D. & Schiffer, R. B. Psychiatric Features in Diffuse Lewy Body Disease: A Clinicopathologic Study Using Alzheimer’s Disease and Parkinson’s Disease Comparison Groups. NEUROLOGY vol. 47 https://www.neurology.org (1996).

3. Savica, R. et al. Incidence of dementia with Lewy bodies and Parkinson disease dementia. JAMA Neurol. 70, 1396–1402 (2013).

4. Kane, J. P. M. et al. Clinical prevalence of Lewy body dementia. Alzheimers Res. Ther. 10, (2018).

5. Mckeith, I. G., et al. Diagnosis and Management of Dementia with Lewy Bodies Fourth Consensus Report of the DLB Consortium. (2017).

6. Spillantini, M. G., Crowther, R. A., Jakes, R., Hasegawa, M. & Goedert, M. Synuclein in Filamentous Inclusions of Lewy Bodies from Parkinson’s Disease and Dementia with Lewy Bodies (Ubiquitinsarkosyl-Insoluble Filamentsimmunoelectron Microscopy). Neurobiology Communicated by Max F. Perutz, Medical Research Council vol. 95 www.pnas.org. (1998).

7. Marui, W., et al. Progression and Staging of Lewy Pathology in Brains from Patients with Dementia with Lewy Bodies. www.elsevier.com/locate/jns (2002).

8. Corder, E. H., et al. Some 14. The Frequency of APOE-E4 Was Not Elevated in These and 12 Other Early Onset Families (6). Members of 42 Late Onset. https://www.science.org (1993).

9. Tsuang, D. et al. APOE ε4 increases risk for dementia in pure synucleinopathies. JAMA Neurol. 70, 223–228 (2013).

10. Guerreiro, R. et al. Investigating the genetic architecture of dementia with Lewy bodies: a two-stage genome-wide association study. Lancet Neurol. 17, 64–74 (2018).

11. Kunkle, B. W. et al. Genetic meta-analysis of diagnosed Alzheimer’s disease identifies new risk loci and implicates Aβ, tau, immunity and lipid processing. Nat. Genet. 51, 414–430 (2019).

12. Chia, R. et al. Genome sequencing analysis identifies new loci associated with Lewy body dementia and provides insights into its genetic architecture. Nat. Genet. 53, 294–303 (2021).

13. Strittmatter, W. J., et al. Binding of Human Apolipoprotein E to Synthetic Amyloid, B Peptide: Isoform-Specific Effects and Implications for Late-Onset Alzheimer Disease. Proc. Natl. Acad. Sci. USA vol. 90 (1993).

14. Berge, G., Sando, S. B., Rongve, A., Aarsland, D. & White, L. R. Apolipoprotein e ε2 genotype delays onset of dementia with lewy bodies in a Norwegian cohort. J. Neurol. Neurosurg. Psychiatry 85, 1227–1231 (2014).

15. Farrer, L. A., et al. Effects of Age, Sex, and Ethnicity on the Association Between Apolipoprotein E Genotype and Alzheimer Disease A Meta-Analysis. (1997).

16. Husain, M. A., Laurent, B. & Plourde, M. APOE and Alzheimer’s Disease: From Lipid Transport to Physiopathology and Therapeutics. Frontiers in Neuroscience vol. 15 Preprint at 10.3389/fnins.2021.630502 (2021).

17. Fernández-Calle, R. et al. APOE in the bullseye of neurodegenerative diseases: impact of the APOE genotype in Alzheimer’s disease pathology and brain diseases. Molecular Neurodegeneration vol. 17 Preprint at 10.1186/s13024-022-00566-4 (2022).

18. Boyles, J. K., Pitas, R. E., Wilson, E., Mahley, R. W. & Taylor, J. M. Apolipoprotein E associated with astrocytic glia of the central nervous system and with nonmyelinating glia of the peripheral nervous system. Journal of Clinical Investigation 76, 1501–1513 (1985).

19. Deczkowska, A. et al. Disease-Associated Microglia: A Universal Immune Sensor of Neurodegeneration. Cell vol. 173 1073–1081 Preprint at 10.1016/j.cell.2018.05.003 (2018).

20. Zalocusky, K. A. et al. Neuronal ApoE upregulates MHC-I expression to drive selective neurodegeneration in Alzheimer’s disease. Nat. Neurosci. 24, 786–798 (2021).

21. Gong, J. S. et al. Apolipoprotein E (ApoE) isoform-dependent lipid release from astrocytes prepared from human ApoE3 and ApoE4 knock-in mice. J. Biol. Chem. 277, 29919–29926 (2002).

22. Zhao, J. et al. APOE ɛ4/ɛ4 diminishes neurotrophic function of human iPSC-derived astrocytes. Hum. Mol. Genet. 26, 2690–2700 (2017).

23. TCW, J. et al. Cholesterol and matrisome pathways dysregulated in astrocytes and microglia. Cell 185, 2213–2233.e25 (2022).

24. Blanchard, J. W. et al. APOE4 impairs myelination via cholesterol dysregulation in oligodendrocytes. Nature 611, 769–779 (2022).

25. Lin, Y. T. et al. APOE4 Causes Widespread Molecular and Cellular Alterations Associated with Alzheimer’s Disease Phenotypes in Human iPSC-Derived Brain Cell Types. Neuron 98, 1141–1154.e7 (2018).

26. de Leeuw, S. M. et al. APOE2, E3, and E4 differentially modulate cellular homeostasis, cholesterol metabolism, and inflammatory response in isogenic iPSC-derived astrocytes. Stem Cell Reports 17, 110–126 (2022).

27. Li, X. et al. Astrocytic ApoE reprograms neuronal cholesterol metabolism and histone-acetylation-mediated memory. Neuron 109, 957–970.e8 (2021).

28. Gräff, J. & Tsai, L. H. Histone acetylation: Molecular mnemonics on the chromatin. Nature Reviews Neuroscience vol. 14 97–111 Preprint at 10.1038/nrn3427 (2013).

29. Chatterjee, S. et al. Reinstating plasticity and memory in a tauopathy mouse model with an acetyltransferase activator. EMBO Mol. Med. 10, (2018).

30. Maity, S., Farrell, K., Navabpour, S., Narayanan, S. N. & Jarome, T. J. Epigenetic mechanisms in memory and cognitive decline associated with aging and alzheimer’s disease. Int. J. Mol. Sci. 22, (2021).

31. Lin, Y. et al. ACSS2-dependent histone acetylation improves cognition in mouse model of Alzheimer’s disease. Mol. Neurodegener. 18, (2023).

32. Ramamurthy, E. et al. Cell type-specific histone acetylation profiling of Alzheimer’s disease subjects and integration with genetics. Front. Mol. Neurosci. 15, (2023).

33. Marzi, S. J. et al. A histone acetylome-wide association study of Alzheimer’s disease identifies disease-associated H3K27ac differences in the entorhinal cortex. Nat. Neurosci. 21, 1618–1627 (2018).

34. Nativio, R. et al. An integrated multi-omics approach identifies epigenetic alterations associated with Alzheimer’s disease. Nat. Genet. 52, 1024–1035 (2020).

35. Zu, S. et al. Single-cell analysis of chromatin accessibility in the adult mouse brain. Nature 624, 378–389 (2023).

36. Zeng, B. et al. Genetic regulation of cell type–specific chromatin accessibility shapes brain disease etiology. Science (1979). 384, (2024).

37. Ruzicka, W. B. et al. Single-cell multi-cohort dissection of the schizophrenia transcriptome. Science (1979). 384, (2024).

38. Nott, A. et al. Brain Cell Type-Specific Enhancer-Promoter Interactome Maps and Disease-Risk Association. https://www.science.org.

39. Xiong, X. et al. Epigenomic dissection of Alzheimer’s disease pinpoints causal variants and reveals epigenome erosion. Cell 186, 4422–4437.e21 (2023).

40. Liu, Z. et al. Single-cell multiregion epigenomic rewiring in Alzheimer’s disease progression and cognitive resilience. Cell 10.1016/j.cell.2025.06.031 (2025) doi:10.1016/j.cell.2025.06.031.

41. Liu, Z. et al. Single-cell multiregion epigenomic rewiring in Alzheimer’s disease progression and cognitive resilience. Cell 188, 4980–5002.e29 (2025).

42. Murphy, K. B. et al. The APOE isoforms differentially shape the transcriptomic and epigenomic landscapes of human microglia xenografted into a mouse model of Alzheimer’s disease. Nature Communications 16, (2025).

43. Rao, A. et al. Microglia depletion reduces human neuronal APOE4-related pathologies in a chimeric Alzheimer’s disease model. Cell Stem Cell 32, 86–104.e7 (2025).

44. Li, Y. et al. Tri-AD: Hippocampal cell-type-specific responses to age, sex and APOE genotype. Preprint at 10.64898/2025.12.03.691944 (2025).

45. Huang, C. et al. Reactive astrocyte subpopulations with high Gfap and C4b expression in different Alzheimer’s disease mouse models: Single-cell nuclear transcriptome analysis. Neural Regen. Res. 10.4103/NRR.NRR-D-25-00789 (2026) doi: 10.4103/NRR.NRR-D-25-00789.

46. Harvey, J., Pishva, E., Chouliaras, L. & Lunnon, K. Elucidating distinct molecular signatures of Lewy body dementias. Neurobiology of Disease vol. 188 Preprint at 10.1016/j.nbd.2023.106337 (2023).

47. Chouliaras, L. et al. Epigenetic regulation in the pathophysiology of Lewy body dementia. Progress in Neurobiology vol. 192 Preprint at 10.1016/j.pneurobio.2020.101822 (2020).

48. Zhao, N. et al. APOE4 Exacerbates α-Synuclein Pathology and Related Toxicity Independent of Amyloid. Sci. Transl. Med vol. 12 https://www.science.org (2020).

49. Jin, Y. et al. Spatially resolved molecular signatures of Lewy body dementia. Acta Neuropathol. 151, (2026).

50. Schueller, E. et al. A novel mouse model reproducing frontal alterations related to the prodromal stage of dementia with LEWY bodies. Neurobiol. Dis. 201, (2024).

51. Bousset, L. et al. Structural and functional characterization of two alpha-synuclein strains. Nat. Commun. 4, (2013).

52. Peelaerts, W. et al. α-Synuclein strains cause distinct synucleinopathies after local and systemic administration. Nature 522, 340–344 (2015).

53. Renier, N. et al. Mapping of Brain Activity by Automated Volume Analysis of Immediate Early Genes. Cell 165, 1789–1802 (2016).

54. Silva, M. S. B., et al. Overactivation of GnRH Neurons Is Sufficient to Trigger Polycystic Ovary Syndrome-like Traits in Female Mice. www.thelancet.com (2023).

55. Chatterjee, S. et al. Reinstating plasticity and memory in a tauopathy mouse model with an acetyltransferase activator. EMBO Mol. Med. 10, (2018).

56. Livak, K. J. & Schmittgen, T. D. Analysis of relative gene expression data using real-time quantitative PCR and the 2-ΔΔCT method. Methods 25, 402–408 (2001).

57. Tzeplaeff, L. et al. Mutant FUS induces chromatin reorganization in the hippocampus and alters memory processes. Prog. Neurobiol. 227, (2023).

58. Dobin, A. et al. STAR: Ultrafast universal RNA-seq aligner. Bioinformatics 29, 15–21 (2013).

59. Anders, S., Pyl, P. T. & Huber, W. HTSeq-A Python framework to work with high-throughput sequencing data. Bioinformatics 31, 166–169 (2015).

60. Anders, S. & Huber, W. Differential expression analysis for sequence count data. Genome Biol. 11, (2010).

61. Love, M. I., Huber, W. & Anders, S. Moderated estimation of fold change and dispersion for RNA-seq data with DESeq2. Genome Biol. 15, (2014).

62. Paiva, I. et al. Dysregulated expression of cholesterol biosynthetic genes in Alzheimer’s disease alters epigenomic signatures of hippocampal neurons. Neurobiol. Dis. 198, (2024).

63. Leek, J. T. Svaseq: Removing batch effects and other unwanted noise from sequencing data. Nucleic Acids Res. 42, e161 (2014).

64. Kaya-Okur, H. S., et al. CUT&Tag for efficient epigenomic profiling of small samples and single cells. Nat. Commun. 10, (2019).

65. Frazee, A. C., et al. Ballgown bridges the gap between transcriptome assembly and expression analysis. Nature Biotechnology vol. 33 243–246 Preprint at 10.1038/nbt.3172 (2015).

66. Li, H. et al. The Sequence Alignment/Map format and SAMtools. Bioinformatics 25, 2078–2079 (2009).

67. Xu, S., Grullon, S., Ge, K. & Peng, W. Spatial clustering for identification of chip-enriched regions (SICER) to map regions of histone methylation patterns in embryonic stem cells. Methods in Molecular Biology 1150, 97–111 (2014).

68. Heinz, S. et al. Simple Combinations of Lineage-Determining Transcription Factors Prime cis-Regulatory Elements Required for Macrophage and B Cell Identities. Mol. Cell 38, 576–589 (2010).

69. Yu, G., Wang, L. G., Han, Y. & He, Q. Y. ClusterProfiler: An R package for comparing biological themes among gene clusters. OMICS 16, 284–287 (2012).

70. Chen, E. Y., et al. Enrichr: Interactive and Collaborative HTML5 Gene List Enrichment Analysis Tool. http://amp.pharm.mssm.edu/Enrichr. (2013).

71. McLean, C. Y. et al. GREAT improves functional interpretation of cis-regulatory regions. Nat. Biotechnol. 28, 495–501 (2010).

72. Koopmans, F., et al. SynGO: An Evidence-Based, Expert-Curated Knowledge Base for the Synapse. Neuron 103, 217–234.e4 (2019).

73. Huang, D. W., Sherman, B. T. & Lempicki, R. A. Systematic and integrative analysis of large gene lists using DAVID bioinformatics resources. Nat. Protoc. 4, 44–57 (2009).

74. von Mering, C. et al. STRING: A database of predicted functional associations between proteins. Nucleic Acids Research vol. 31 258–261 Preprint at 10.1093/nar/gkg034 (2003).

75. Sadick, J. S. et al. Astrocytes and oligodendrocytes undergo subtype-specific transcriptional changes in Alzheimer’s disease. Neuron 110, 1788–1805.e10 (2022).

76. Afgan, E. et al. The Galaxy platform for accessible, reproducible and collaborative biomedical analyses: 2018 update. Nucleic Acids Res. 46, W537–W544 (2018).

77. Jeffries, A. M. et al. Single-cell transcriptomic and genomic changes in the ageing human brain. Nature 646, 657–666 (2025).

78. Wickham, H. et al. Welcome to the Tidyverse. J. Open Source Softw. 4, 1686 (2019).

79. Subramanian, A., et al. Gene Set Enrichment Analysis: A Knowledge-Based Approach for Interpreting Genome-Wide Expression Profiles. www.pnas.orgcgidoi10.1073pnas.0506580102 (2005).

80. Dickson, D. W. et al. Immunoreactivity Profile of Hippocampal CA2/3 Neurites in Diffuse Lewy Body Disease. Acta Neuropathol vol. 87 (1994).

81. Dues, D. J., Nguyen, A. P. T., Becker, K., Ma, J. & Moore, D. J. Hippocampal subfield vulnerability to α-synuclein pathology precedes neurodegeneration and cognitive dysfunction. NPJ Parkinsons Dis. 9, (2023).

82. Adamowicz, D. H. et al. Hippocampal β-synuclein in dementia with lewy bodies contributes to memory impairment and is consistent with spread of pathology. Journal of Neuroscience 37, 1675–1684 (2017).

83. de Ceglia, R. et al. Specialized astrocytes mediate glutamatergic gliotransmission in the CNS. Nature 622, 120–129 (2023).

84. Lavarone, E., Barbieri, C. M. & Pasini, D. Dissecting the role of H3K27 acetylation and methylation in PRC2 mediated control of cellular identity. Nat. Commun. 10, (2019).

85. Ferrari, B. & Peyvandi, F. How I treat thrombotic thrombocytopenic purpura in pregnancy. Blood 136, 2125–2132 (2020).

86. del Blanco, B. et al. Kdm1a safeguards the topological boundaries of PRC2-repressed genes and prevents aging-related euchromatinization in neurons. Nat. Commun. 15, (2024).

87. Frost, B., Hemberg, M., Lewis, J. & Feany, M. B. Tau promotes neurodegeneration through global chromatin relaxation. Nat. Neurosci. 17, 357–366 (2014).

88. Tosoni, G. et al. Transcriptional profiles of immature neurons in aged human hippocampus track Alzheimer’s pathology and cognitive resilience. Cell Stem Cell 10.1016/j.stem.2026.04.002 (2026) doi:10.1016/j.stem.2026.04.002.

89. Zhang, L. et al. Cellular senescence: a key therapeutic target in aging and diseases. Journal of Clinical Investigation vol. 132 Preprint at 10.1172/JCI158450 (2022).

90. Barbash, S. & Sakmar, T. P. Length-dependent gene misexpression is associated with Alzheimer’s disease progression. Sci. Rep. 7, (2017).

91. Varelas, X. The hippo pathway effectors TAZ and YAP in development, homeostasis and disease. Development (Cambridge) vol. 141 1614–1626 Preprint at 10.1242/dev.102376 (2014).

92. Cao, X., Pfaff, S. L. & Gage, F. H. YAP regulates neural progenitor cell number via the TEA domain transcription factor. Genes Dev. 22, 3320–3334 (2008).

93. Mei, L. & Nave, K. A. Neuregulin-ERBB signaling in the nervous system and neuropsychiatric diseases. Neuron vol. 83 27–49 Preprint at 10.1016/j.neuron.2014.06.007 (2014).

94. Habib, N. et al. Div-Seq: Single-nucleus RNA-Seq reveals dynamics of rare adult newborn neurons. Science (1979). 353, 925–928 (2016).

95. De Strooper, B. & Karran, E. The Cellular Phase of Alzheimer’s Disease. Cell vol. 164 603–615 Preprint at 10.1016/j.cell.2015.12.056 (2016).

96. Liu, Z. et al. Large-scale chromatin reorganization reactivates placenta-specific genes that drive cellular aging. Dev. Cell 57, 1347–1368.e12 (2022).

97. Patrick, R. et al. The activity of early-life gene regulatory elements is hijacked in aging through pervasive AP-1-linked chromatin opening. Cell Metab. 36, 1858–1881.e23 (2024).

98. Yücel, A. D. & Gladyshev, V. N. Systemic epigenetic dysregulation as a driver of ageing and a therapeutic target. Nature Reviews Molecular Cell Biology Preprint at 10.1038/s41580-026-00958-0 (2026).

99. Meyer, K. et al. REST and Neural Gene Network Dysregulation in iPSC Models of Alzheimer’s Disease. Cell Rep. 26, 1112–1127.e9 (2019).

100. Mesentier-Louro, L. A. et al. Cholesterol dysregulation in APOE4 astrocytes promotes α-synuclein pathology in miBrains. Cell Stem Cell 10.1016/j.stem.2026.08.001 (2026) doi:10.1016/j.stem.2026.08.001.

101. Dammer, E. B. et al. Plasma Proteomic Analysis of APOE ε4 Homozygotes Identifies Preclinical Alzheimer’s Disease Alterations Potentially Treatable with Semaglutide. Preprint at 10.64898/2026.02.14.26346321 (2026).

102. Yu, J. et al. Characterizing the metabolomes of microglia, astrocytes and neurons in ageing and Alzheimer’s brains. Nat. Cell Biol. 10.1038/s41556-026-01910-2 (2026) doi:10.1038/s41556-026-01910-2.

103. Devi, S. S., Heese, S. L., Leray, I. & Gallardo, G. “Glutaminolysis Fuels Reactive Astrocytes, Exacerbating Amyloid Pathology in Alzheimer’s Disease”. Preprint at 10.1101/2025.06.12.658977 (2025).

104. Ding, D. Y. et al. Cellular Aging Signatures in the Plasma Proteome Record Human Health and Disease. Preprint at 10.64898/2026.02.10.704909 (2026).

105. del Blanco, B. et al. Kdm1a safeguards the topological boundaries of PRC2-repressed genes and prevents aging-related euchromatinization in neurons. Nat. Commun. 15, (2024).

106. Von Schimmelmann, M. et al. Polycomb repressive complex 2 (PRC2) silences genes responsible for neurodegeneration. Nat. Neurosci. 19, 1321–1330 (2016).

107. Brulé, B. et al. Accelerated epigenetic aging in Huntington’s disease involves polycomb repressive complex 1. Nature Communications 16, (2025).

108. Södersten, E. et al. Dopamine Signaling Leads to Loss of Polycomb Repression and Aberrant Gene Activation in Experimental Parkinsonism. PLoS Genet. 10, (2014).

109. Gerónimo-Olvera, C. et al. Exceptional Longevity Modifying Allele <SCP>APOE2</SCP> Promotes <SCP>DNA</SCP> Signaling Pathways Resisting Cellular Senescence in Human Neurons. Aging Cell 25, (2026).

110. Vicente, M., Addo-Osafo, K. & Vossel, K. Latest advances in mechanisms of epileptic activity in Alzheimer’s disease and dementia with Lewy Bodies. Frontiers in Neurology vol. 15 Preprint at 10.3389/fneur.2024.1277613 (2024).

111. Tabuena, D. R. et al. Neuronal APOE4-induced early hippocampal network hyperexcitability in Alzheimer’s disease pathogenesis. Nat. Aging 10.1038/s43587-026-01096-0 (2026) doi:10.1038/s43587-026-01096-0.

