## Supplemental Information for "APOE4 and α-synuclein fibrils drive epigenomic and transcriptomic dysregulation of neuron–astrocyte metabolic and synaptic coupling in the hippocampus"

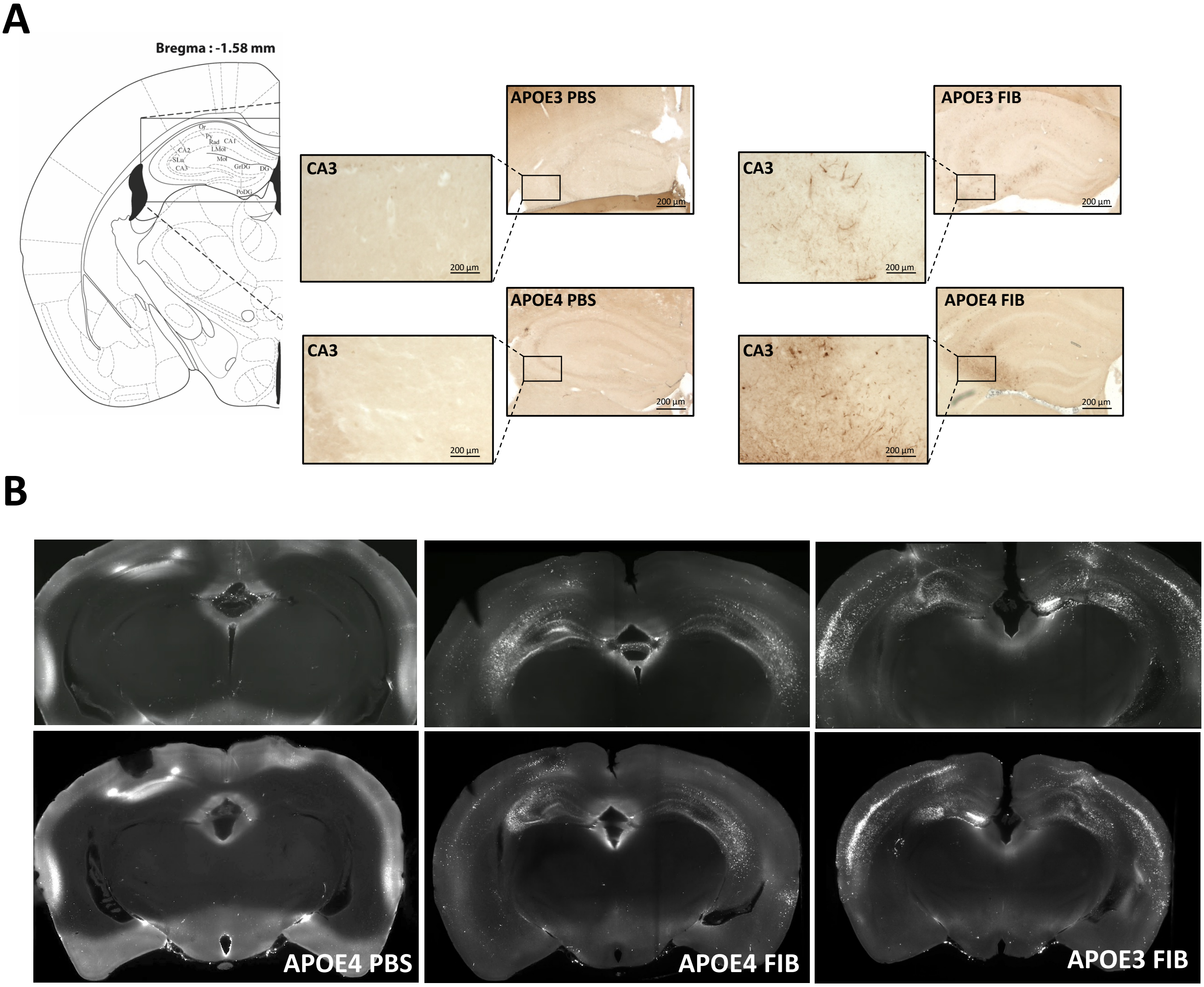

A
Bregma : -1.58 mm
Or
Py
Rad
CA1
CA2
LMol
SLu
Mol
CA3
GrDG
DG
PoDG
APOE3 PBS
200 µm
CA3
200 µm
APOE3 FIB
200 µm
CA3
200 µm
APOE4 PBS
200 µm
CA3
200 µm
APOE4 FIB
200 µm
CA3
200 µm
B
APOE4 PBS
APOE4 FIB
APOE3 FIB

**Figure S1. α-synuclein neuropathology predominantly localized to the CA2/CA3 hippocampal regions of APOE KI mice 2 months after α-synuclein fibril injection.**

**(A)** Representative DAB immunostaining of pSyn129 on coronal brain sections of 5—6-months-old APOE3 and APOE4 mice injected with PBS or FIB. PSyn129 signal is predominantly detected in CA2/CA3 hippocampal regions in FIB injected groups. Scale bar 200 μm (n=2 per group).

**(B)** Representative images of the pSyn129 signal localization in APOE4 PBS, APOE4 FIB and APOE3 FIB brains following iDISCO brain clearing and immunolabeling (APOE4 PBS n=1; APOE3 FIB and APOE4 FIB n=2). Coronal section of the HC **(upper panel)** and whole-brain coronal section at the hippocampal level **(lower level)** (Imaris software). Anterior to posterior plane-by-plane brain scans compiled into a 3D interactive model are provided in the **Supplemental information** (Imaris software).

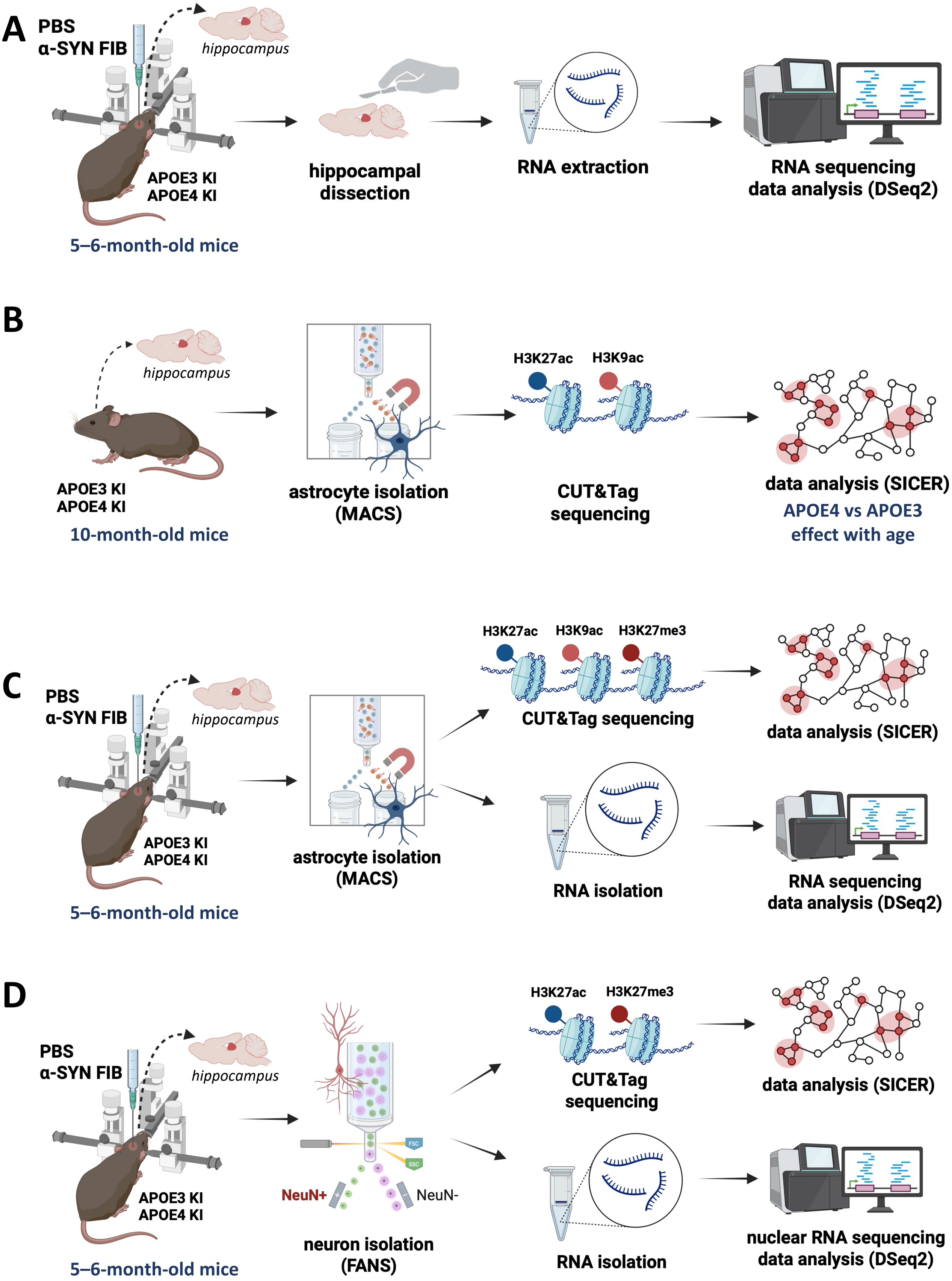

A
PBS
α-SYN FIB
hippocampus
APOE3 KI
APOE4 KI
5–6-month-old mice
hippocampal dissection
RNA extraction
RNA sequencing
data analysis (DSeq2)
B
hippocampus
APOE3 KI
APOE4 KI
10-month-old mice
astrocyte isolation
(MACS)
H3K27ac
H3K9ac
CUT&Tag sequencing
data analysis (SICER)
APOE4 vs APOE3
effect with age
C
PBS
α-SYN FIB
hippocampus
APOE3 KI
APOE4 KI
5–6-month-old mice
astrocyte isolation
(MACS)
H3K27ac
H3K9ac
H3K27me3
CUT&Tag sequencing
data analysis (SICER)
RNA isolation
RNA sequencing
data analysis (DSeq2)
D
PBS
α-SYN FIB
hippocampus
APOE3 KI
APOE4 KI
5–6-month-old mice
FSC
SSC
NeuN+
NeuN-
neuron isolation
(FANS)
H3K27ac
H3K27me3
CUT&Tag sequencing
data analysis (SICER)
RNA isolation
nuclear RNA sequencing
data analysis (DSeq2)

**Figure S2. Experimental design of the study.**

**(A)** Experimental design to assess APOE4-associated transcriptional alterations in the bulk hippocampus under physiological (APOE4 PBS vs APOE3 PBS) and pathological (APOE4 FIB vs APOE3 FIB) conditions in 5–6-month-old mice. Dorsal hippocampi were isolated, and RNA was extracted and processed for RNA sequencing.

**(B)** Experimental design to assess epigenomic alterations (H3K27ac and H3K9ac) in hippocampal astrocytes from 10-month-old APOE3 and APOE4 mice. Astrocytes were enriched using ACSA2-MACS microbeads (Miltenyi) and processed for CUT&Tag sequencing.

**(C)** Experimental design to assess transcriptomic and epigenomic alterations (H3K27ac, H3K9ac and H3K27me2) in hippocampal astrocytes from 5–6-month-old APOE3 and APOE4 mice following PBS or α-synuclein fibril (FIB) injection. Astrocytes were enriched using ACSA2-MACS microbeads (Miltenyi) and processed for either RNA or CUT&Tag sequencing.

**(D)** Experimental design to assess transcriptomic and epigenomic alterations (H3K27ac and H3K27me3) in hippocampal neurons from 5–6-month-old APOE3 and APOE4 mice following PBS or α-synuclein fibril (FIB) injection. Neuronal nuclei were isolated and separated by FANS using a NeuN antibody, and $NeuN^+$ nuclei were processed for either RNA or CUT&Tag sequencing.

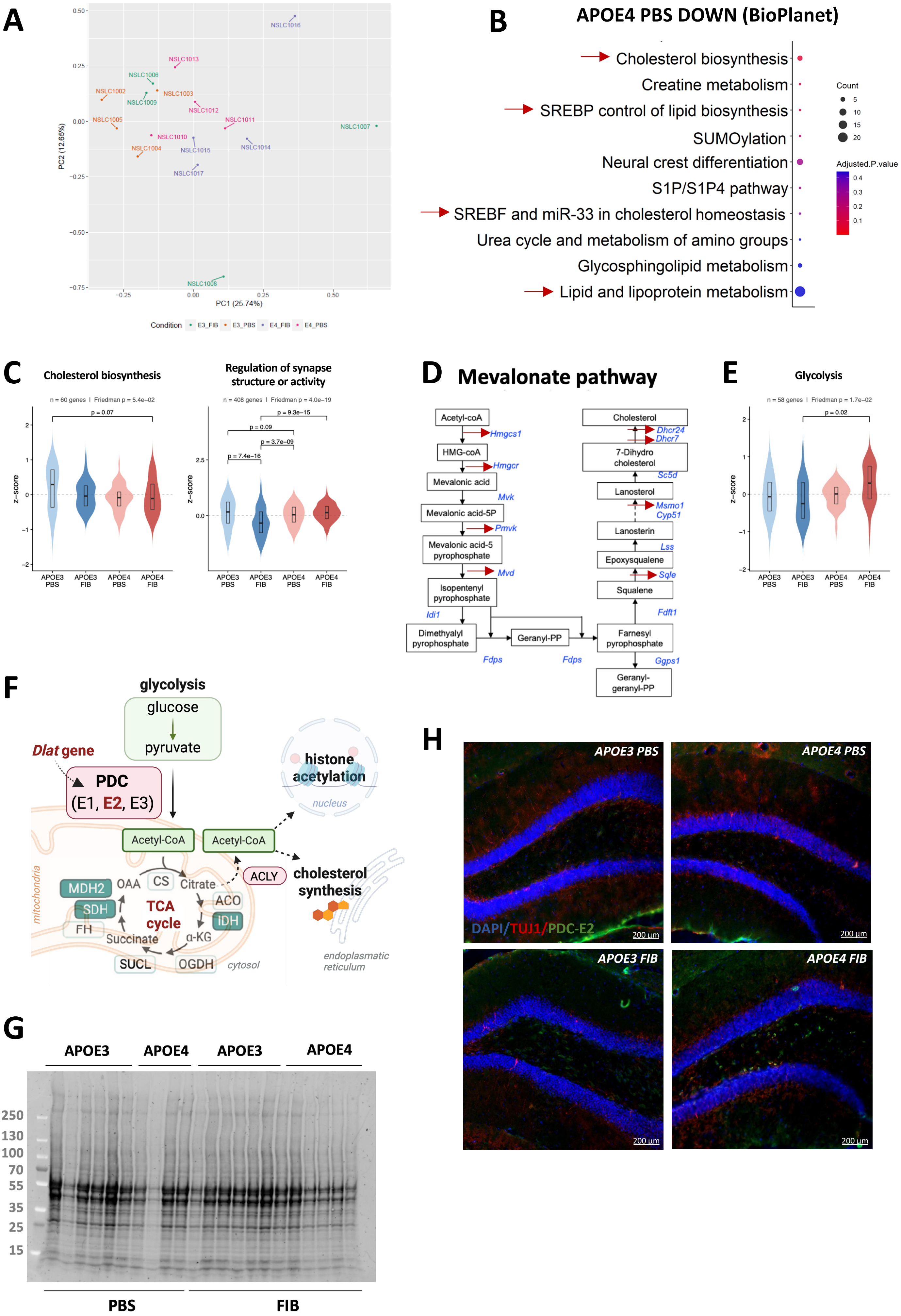

A
0.50
0.25
0.00
−0.25
−0.50
−0.75
PC2 (12.65%)
NSLC1016
NSLC1013
NSLC1006
NSLC1002
NSLC1003
NSLC1009
NSLC1012
NSLC1005
NSLC1011
NSLC1007
NSLC1010
NSLC1014
NSLC1004
NSLC1015
NSLC1017
NSLC1008
−0.25
0.00
0.25
0.50
PC1 (25.74%)
Condition
E3_FIB
E3_PBS
E4_FIB
E4_PBS
B
APOE4 PBS DOWN (BioPlanet)
Cholesterol biosynthesis
Creatine metabolism
SREBP control of lipid biosynthesis
SUMOylation
Neural crest differentiation
S1P/S1P4 pathway
SREBF and miR-33 in cholesterol homeostasis
Urea cycle and metabolism of amino groups
Glycosphingolipid metabolism
Lipid and lipoprotein metabolism
Count
5
10
15
20
Adjusted.P.value
0.4
0.3
0.2
0.1
C
Cholesterol biosynthesis
n = 60 genes | Friedman p = 5.4e−02
p = 0.07
z−score
2
1
0
−1
−2
APOE3 PBS
APOE3 FIB
APOE4 PBS
APOE4 FIB
Regulation of synapse structure or activity
n = 408 genes | Friedman p = 4.0e−19
p = 9.3e−15
p = 0.09
p = 3.7e−09
p = 7.4e−16
z−score
2.5
0.0
APOE3 PBS
APOE3 FIB
APOE4 PBS
APOE4 FIB
D
Mevalonate pathway
Acetyl-coA
Hmgcs1
HMG-coA
Hmgcr
Mevalonic acid
Mvk
Mevalonic acid-5P
Pmvk
Mevalonic acid-5 pyrophosphate
Mvd
Isopentenyl pyrophosphate
Idi1
Dimethyalyl pyrophosphate
Fdps
Geranyl-PP
Fdps
Farnesyl pyrophosphate
Ggps1
Geranyl-geranyl-PP
Fdft1
Squalene
Sqle
Epoxysqualene
Lss
Lanosterin
Msmo1
Cyp51
Lanosterol
Sc5d
7-Dihydro cholesterol
Dhcr7
Dhcr24
Cholesterol
E
Glycolysis
n = 58 genes | Friedman p = 1.7e−02
p = 0.02
z−score
2
1
0
−1
−2
APOE3 PBS
APOE3 FIB
APOE4 PBS
APOE4 FIB
F
glycolysis
glucose
pyruvate
Dlat gene
PDC (E1, E2, E3)
Acetyl-CoA
Acetyl-CoA
histone acetylation
nucleus
cholesterol synthesis
endoplasmatic reticulum
ACLY
mitochondria
TCA cycle
OAA
CS
Citrate
ACO
IDH
α-KG
OGDH
SUCL
Succinate
FH
SDH
MDH2
cytosol
G
APOE3
APOE4
APOE3
APOE4
250
130
100
70
55
35
25
15
PBS
FIB
H
APOE3 PBS
DAPI/TUJ1/PDC-E2
200 µm
APOE4 PBS
200 µm
APOE3 FIB
200 µm
APOE4 FIB
200 µm

**Figure S3. Complementary analyses of whole-hippocampus RNA-seq from APOE3 and APOE4 mice, injected with PBS or α-synuclein fibrils.**

**(A)** PCA plot showing the distribution of hippocampal RNA-seq samples (n=4 per group). PCA was computed on variance stabilized data using the method proposed by Anders and Huber.

**(B)** Pathway analysis (BioPlanet 2019) of downregulated genes in the HC of APOE4 PBS mice, highlighting cholesterol-related pathways (dark red arrows).

**C)** Violin plots of the mean RNA-seq z-score values of 60 genes defining cholesterol biosynthesis (GO BP; **left panel)** and 413 genes defining regulation of synapse structure or activity (GO BP; **right panel)** in APOE3 and APOE4 mice injected with PBS or FIB. Friedman test with Dunn's post-hoc test (Holm-corrected); adjusted p-values ≤ 0.1 are shown.

**(D)** Schematic representation of 16 genes defining the mevalonate pathway. Red arrows mark downregulated genes in the HC of APOE4 PBS mice. *Hmgcs1; 3-Hydroxy-3-Methylglutaryl-CoA Synthase 1, Hmgcr; Hydroxy-3-methyl-glutaryl-coenzyme A reductase, Mvk; Mevalonate kinase, Pmvk; Phosphomevalonate kinase, Mvd; Mevalonate Diphosphate Decarboxylase, Idi1; Isopentenyl-diphosphate delta isomerase 1, Fdps; Farnesyl diphosphate synthase, Gps1; Geranylgeranyl diphosphate synthase 1, Fdft1; Farnesyl-diphosphate farnesyltransferase 1, Sqle; Squalene Epoxidase, Lss; Lanosterol synthase, Msmo1; Methylsterol Monooxygenase 1, Cyp51; Cytochrome P450 Family 51 Subfamily A Member 1, Scd5d; Stearoyl-CoA Desaturase 5, Dhcr7; 7-dehydrocholesterol reductase, Dhrc24; 24-dehydrocholesterol reductase.*

**(E)** Violin plot of mean RNA-seq z-score values of 54 genes defining glycolysis (KEGG) in APOE3 and APOE4 mice injected with PBS or FIB. * Friedman test with Dunn's post-hoc test (Holm-corrected); adjusted p-values ≤ 0.1 are shown.

**(F)** Schematic representation of the functional context of Dlat gene/PDC-E2 protein interconnecting histone acetylation, cholesterol and energy metabolism pathways. *Dlat; Dihydrolipoamide S-Acetyltransferase; PDC-E2; the E2 component of the Pyruvate Dehydrogenase Complex.*

**(G)** Uncropped nitrocellulose membrane showing total protein migration from the HC of APOE3 and APOE4 mice injected with PBS and FIB. Total membrane was used to normalize PDC-E2 protein expression (Image Lab). *PDC-E2; the E2 component of the Pyruvate Dehydrogenase Complex.*

**(H)** Representative fluorescent immunohistochemistry images of PDC-E2 signal localization in coronal hippocampal slices (hilar region) from APOE3 and APOE4 mice injected with PBS or FIB. Scale bar 200 µm (n=2 per group). *DAPI; 4',6-diamidino-2-phenylindole, TUJ1; neuron-specific class III beta-tubulin; PDC-E2; the E2 component of the Pyruvate Dehydrogenase Complex.*

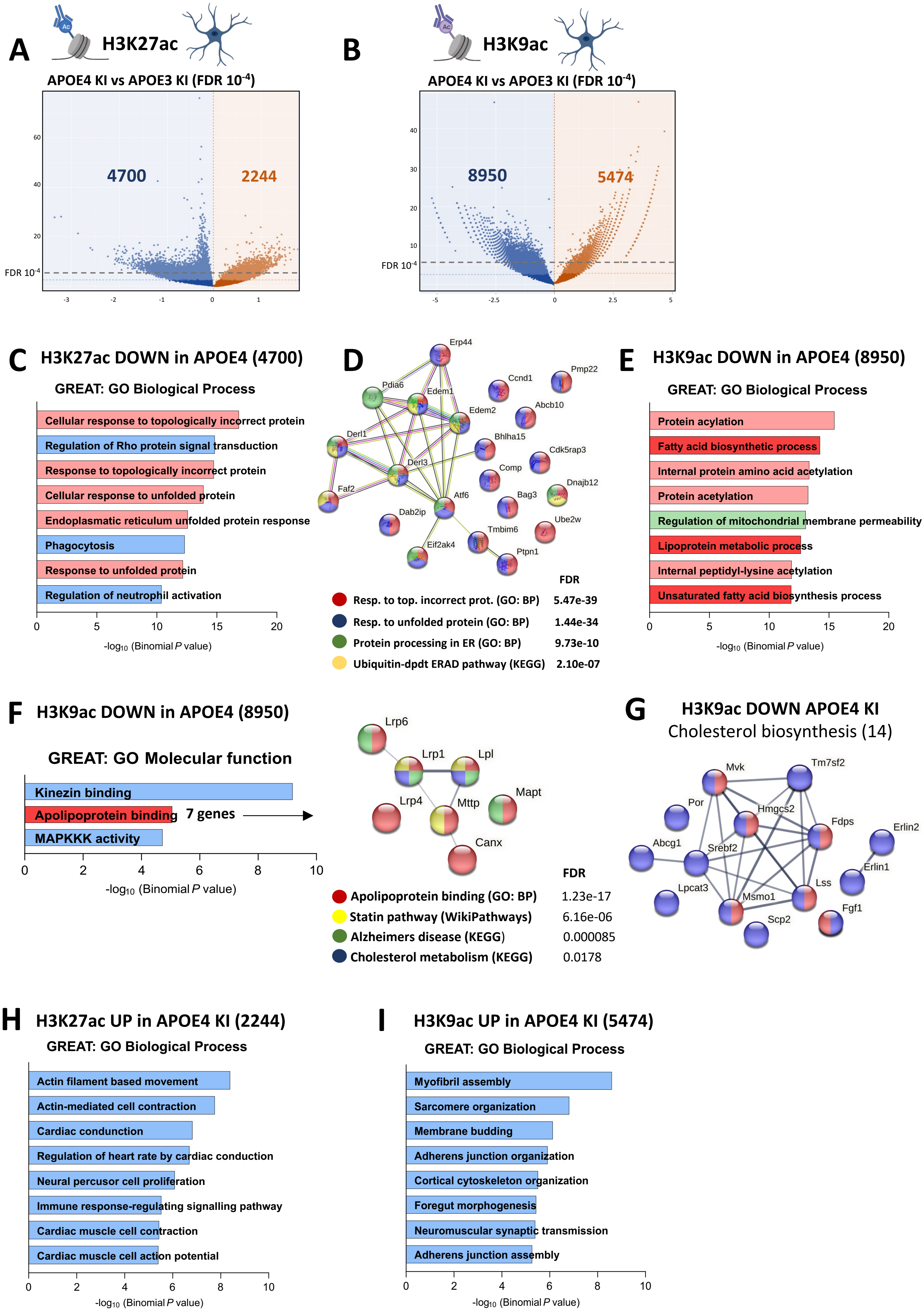

A
Ac
H3K27ac
APOE4 KI vs APOE3 KI (FDR $10^{-4}$)
4700
2244
60
40
20
FDR $10^{-4}$
-3 -2 -1 0 1

B
Ac
H3K9ac
APOE4 KI vs APOE3 KI (FDR $10^{-4}$)
8950
5474
40
30
20
10
FDR $10^{-4}$
-5 -2.5 0 2.5 5

C
H3K27ac DOWN in APOE4 (4700)
GREAT: GO Biological Process
Cellular response to topologically incorrect protein
Regulation of Rho protein signal transduction
Response to topologically incorrect protein
Cellular response to unfolded protein
Endoplasmatic reticulum unfolded protein response
Phagocytosis
Response to unfolded protein
Regulation of neutrophil activation
0 5 10 15 20
$-log_{10}$ (Binomial *P* value)

D
Erp44
Pdia6
Edem1
Edem2
Derl1
Derl3
Faf2
Atf6
Dab2ip
Eif2ak4
Tmbim6
Ptpn1
Ccnd1
Pmp22
Abcb10
Bhlha15
Cdk5rap3
Comp
Dnajb12
Bag3
Ube2w
FDR
Resp. to top. incorrect prot. (GO: BP) 5.47e-39
Resp. to unfolded protein (GO: BP) 1.44e-34
Protein processing in ER (GO: BP) 9.73e-10
Ubiquitin-dpdt ERAD pathway (KEGG) 2.10e-07

E
H3K9ac DOWN in APOE4 (8950)
GREAT: GO Biological Process
Protein acylation
Fatty acid biosynthetic process
Internal protein amino acid acetylation
Protein acetylation
Regulation of mitochondrial membrane permeability
Lipoprotein metabolic process
Internal peptidyl-lysine acetylation
Unsaturated fatty acid biosynthesis process
0 5 10 15 20
$-log_{10}$ (Binomial *P* value)

F
H3K9ac DOWN in APOE4 (8950)
GREAT: GO Molecular function
Kinezin binding
Apolipoprotein binding
7 genes
MAPKKK activity
0 2 4 6 8 10
$-log_{10}$ (Binomial *P* value)
Lrp6
Lrp1
Lpl
Lrp4
Mttp
Mapt
Canx
FDR
Apolipoprotein binding (GO: BP) 1.23e-17
Statin pathway (WikiPathways) 6.16e-06
Alzheimers disease (KEGG) 0.000085
Cholesterol metabolism (KEGG) 0.0178

G
H3K9ac DOWN APOE4 KI
Cholesterol biosynthesis (14)
Mvk
Tm7sf2
Por
Hmgcs2
Fdps
Erlin2
Abcg1
Srebf2
Erlin1
Lpcat3
Msmo1
Lss
Fgf1
Scp2

H
H3K27ac UP in APOE4 KI (2244)
GREAT: GO Biological Process
Actin filament based movement
Actin-mediated cell contraction
Cardiac condunction
Regulation of heart rate by cardiac conduction
Neural percusor cell proliferation
Immune response-regulating signalling pathway
Cardiac muscle cell contraction
Cardiac muscle cell action potential
0 2 4 6 8 10
$-log_{10}$ (Binomial *P* value)

I
H3K9ac UP in APOE4 KI (5474)
GREAT: GO Biological Process
Myofibril assembly
Sarcomere organization
Membrane budding
Adherens junction organization
Cortical cytoskeleton organization
Foregut morphogenesis
Neuromuscular synaptic transmission
Adherens junction assembly
0 2 4 6 8 10
$-log_{10}$ (Binomial *P* value)

**Figure S4. Functional signatures associated with H2K27ac- and H3K9ac-dysregulated genomic regions in hippocampal astrocytes from 10-month-old APOE4 KI mice.**

**(A)** Volcano plot showing H3K27ac-dysregulated genomic loci in astrocytes from 10-month-old APOE4 KI mice (FDR $10^{-4}$; n=2 per group).

**(B)** Volcano plot showing H3K9ac-dysregulated genomic loci in astrocytes from 10-month-old APOE4 KI mice (FDR $10^{-4}$; n=2 per group).

**(C)** Gene ontology biological processes (GO BP) associated with H3K27ac-depleted genomic regions in hippocampal astrocytes from 10-month-old APOE4 KI mice (FDR $10^{-4}$). They are enriched for pathways associated with cellular response to topologically incorrect and unfolded protein (red bars).

**(D)** STRING gene network of H3K27ac-depleted 21 genes (from 105) defining the cellular response to topologically incorrect protein (GO: BP) in astrocytes from APOE4 KI mice.

**(E)** GO BP (GREAT) associated with H3K9ac-depleted genomic regions in astrocytes from 10-month-old APOE4 KI mice (FDR $10^{-4}$). They are predominately associated with protein acylation/acetylation (red bars), lipoprotein/fatty acid biosynthetic processes (dark red bars), and mitochondrial membrane (green bars).

**(F)** GO molecular functions (GREAT) associated with H3K9ac-depleted regions in astrocytes from 10-month-old APOE4 KI mice (FDR $10^{-4}$) highlight apolipoprotein binding (dark red bars). STRING network and GO analysis of 7 H3K9ac-depleted apolipoprotein-binding genes show their functional correlation to cholesterol metabolism (dark blue).

**(G)** STRING gene network of 14 H3K9ac-depleted genes (from 60) defining cholesterol biosynthesis pathway (GO: BP) in hippocampal astrocytes from 10-month-old APOE4 KI mice (blue), of which 6 are part of the mevalonate pathway (red).

**(H)** GO BP (GREAT) associated with H3K27ac-enriched genomic regions in astrocytes from 10-month-old APOE4 KI mice.

**(I)** GO BP (GREAT) associated with H3K27ac-depleted genomic regions in astrocytes from 10-month-old APOE4 KI mice.

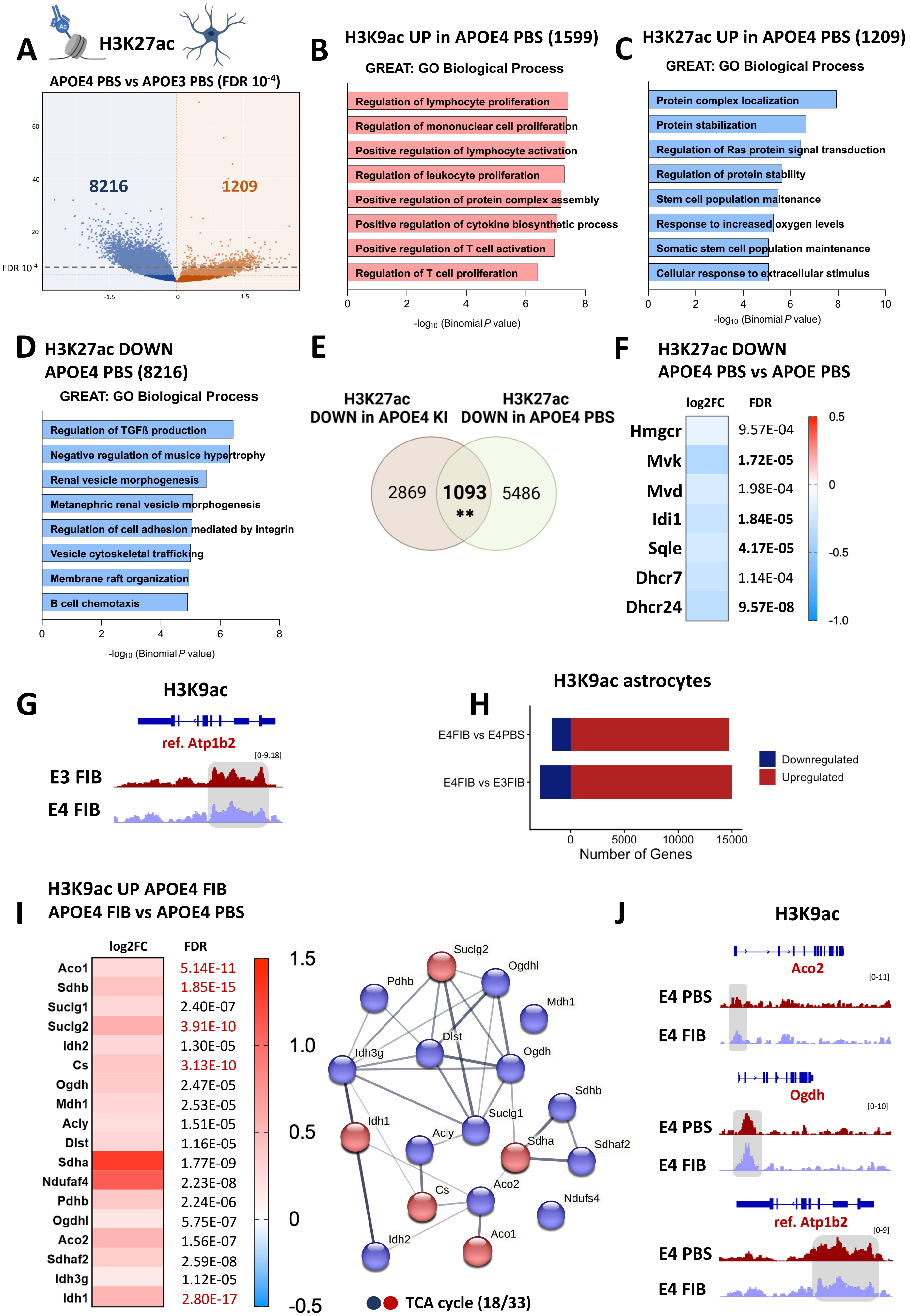

A
Ac
H3K27ac
APOE4 PBS vs APOE3 PBS (FDR $10^{-4}$)
60
40
20
8216
1209
FDR $10^{-4}$
-1.5
0
1.5
B
H3K9ac UP in APOE4 PBS (1599)
GREAT: GO Biological Process
Regulation of lymphocyte proliferation
Regulation of mononuclear cell proliferation
Positive regulation of lymphocyte activation
Regulation of leukocyte proliferation
Positive regulation of protein complex assembly
Positive regulation of cytokine biosynthetic process
Positive regulation of T cell activation
Regulation of T cell proliferation
0 2 4 6 8
$-\log_{10}$ (Binomial *P* value)
C
H3K27ac UP in APOE4 PBS (1209)
GREAT: GO Biological Process
Protein complex localization
Protein stabilization
Regulation of Ras protein signal transduction
Regulation of protein stability
Stem cell population maitenance
Response to increased oxygen levels
Somatic stem cell population maintenance
Cellular response to extracellular stimulus
0 2 4 6 8 10
$-\log_{10}$ (Binomial *P* value)
D
H3K27ac DOWN
APOE4 PBS (8216)
GREAT: GO Biological Process
Regulation of TGFß production
Negative regulation of muslce hypertrophy
Renal vesicle morphogenesis
Metanephric renal vesicle morphogenesis
Regulation of cell adhesion mediated by integrin
Vesicle cytoskeletal trafficking
Membrane raft organization
B cell chemotaxis
0 2 4 6 8
$-\log_{10}$ (Binomial *P* value)
E
H3K27ac DOWN in APOE4 KI
H3K27ac DOWN in APOE4 PBS
2869
1093
**
5486
F
H3K27ac DOWN
APOE4 PBS vs APOE PBS
log2FC FDR
Hmgcr 9.57E-04
Mvk 1.72E-05
Mvd 1.98E-04
Idi1 1.84E-05
Sqle 4.17E-05
Dhcr7 1.14E-04
Dhcr24 9.57E-08
0.5
0
-0.5
-1.0
G
H3K9ac
ref. Atp1b2
[0-9.18]
E3 FIB
E4 FIB
H
H3K9ac astrocytes
E4FIB vs E4PBS
E4FIB vs E3FIB
0 5000 10000 15000
Number of Genes
Downregulated
Upregulated
I
H3K9ac UP APOE4 FIB
APOE4 FIB vs APOE4 PBS
log2FC FDR
Aco1 5.14E-11
Sdhb 1.85E-15
Suclg1 2.40E-07
Suclg2 3.91E-10
Idh2 1.30E-05
Cs 3.13E-10
Ogdh 2.47E-05
Mdh1 2.53E-05
Acly 1.51E-05
Dlst 1.16E-05
Sdha 1.77E-09
Ndufaf4 2.23E-08
Pdhb 2.24E-06
Ogdhl 5.75E-07
Aco2 1.56E-07
Sdhaf2 2.59E-08
Idh3g 1.12E-05
Idh1 2.80E-17
1.5
1.0
0.5
0
-0.5
Suclg2
Ogdhl
Pdhb
Mdh1
Dlst
Idh3g
Ogdh
Sdhb
Suclg1
Idh1
Acly
Sdha
Sdhaf2
Aco2
Cs
Ndufs4
Aco1
Idh2
TCA cycle (18/33)
J
H3K9ac
Aco2
[0-11]
E4 PBS
E4 FIB
Ogdh
[0-10]
E4 PBS
E4 FIB
ref. Atp1b2
[0-9]
E4 PBS
E4 FIB

**Figure S5. Complementary analyses associated with H2K7ac- and H3K9ac-dysregulated genomic regions in hippocampal astrocytes from APOE4 mice injected with PBS or α-synuclein fibrils.**

**(A)** Volcano plot showing H3K27ac-dysregulated genomic loci in astrocytes from 5–6-month-old APOE4 PBS injected mice (FDR $10^{-4}$; n=2 per group).

**(B)** GO BP (GREAT) associated with H3K9ac-enriched genomic regions in astrocytes from APOE4 PBS mice (FDR $10^{-5}$) include inflammatory response-related pathways (red bars).

**(C)** GO BP (GREAT) associated with H3K27ac-enriched genomic regions in astrocytes from APOE4 PBS mice (FDR $10^{-4}$).

**(D)** GO BP (GREAT) associated with H3K27ac-depleted genomic regions in hippocampal astrocytes from 5-6-month-old APOE4 PBS mice (FDR $10^{-4}$).

**(E)** Overlap between H3K27ac-depleted genes in astrocytes from 10-month-old APOE4 KI (vs APOE3 KI) and 5–6-month-old APOE4 PBS (vs APOE3 PBS) mice. Significance was determined by hypergeometric test. ** p= 4E-3.

**(F)** Heatmap of $\log_2$FC and FDR values for H3K27ac-depleted mevalonate pathway genes in astrocytes from APOE4 PBS mice. FDR $<10^{-4}$ in bold. Log2FC scale is shown on the right.

**(G)** IGV genome browser tracks of representative H3K9ac profiles of the astrocyte reference gene *Atp1b2*, in APOE3 and APOE4 FIB injected mice. *Atp1b2; ATPase Na+/K+ Transporting Subunit Beta 2.*

**(H)** Diverging bar chart showing the number of differentially acetylated H3K9ac genomic loci in astrocytes from APOE4 FIB vs APOE4 PBS mice (1748 downregulated; 14693 upregulated) and APOE4 FIB vs APOE3 FIB mice (2865 downregulated; 15014 upregulated) (FDR $10^{-4}$).

**(I)** Heatmap of $\log_2$FC and FDR values for 18 H3K9ac-enriched TCA cycle genes in astrocytes from APOE4 FIB (vs APOE4 PBS) mice and their STRING gene network (blue FDR $10^{-4}$ ; red FDR $10^{-10}$).

**(J)** IGV genome browser tracks of representative H3K9ac profiles of TCA cycle genes in hippocampal astrocytes from APOE4 PBS and FIB mice. The corresponding genomic regions of *Aco2* and *Ogdh*, representing TCA cycle-related genes, and *Atp1b2*, used as an astrocyte reference gene, are shown. *Aco2; Aconitase 2, Ogdh; Oxoglutarate Dehydrogenase.*

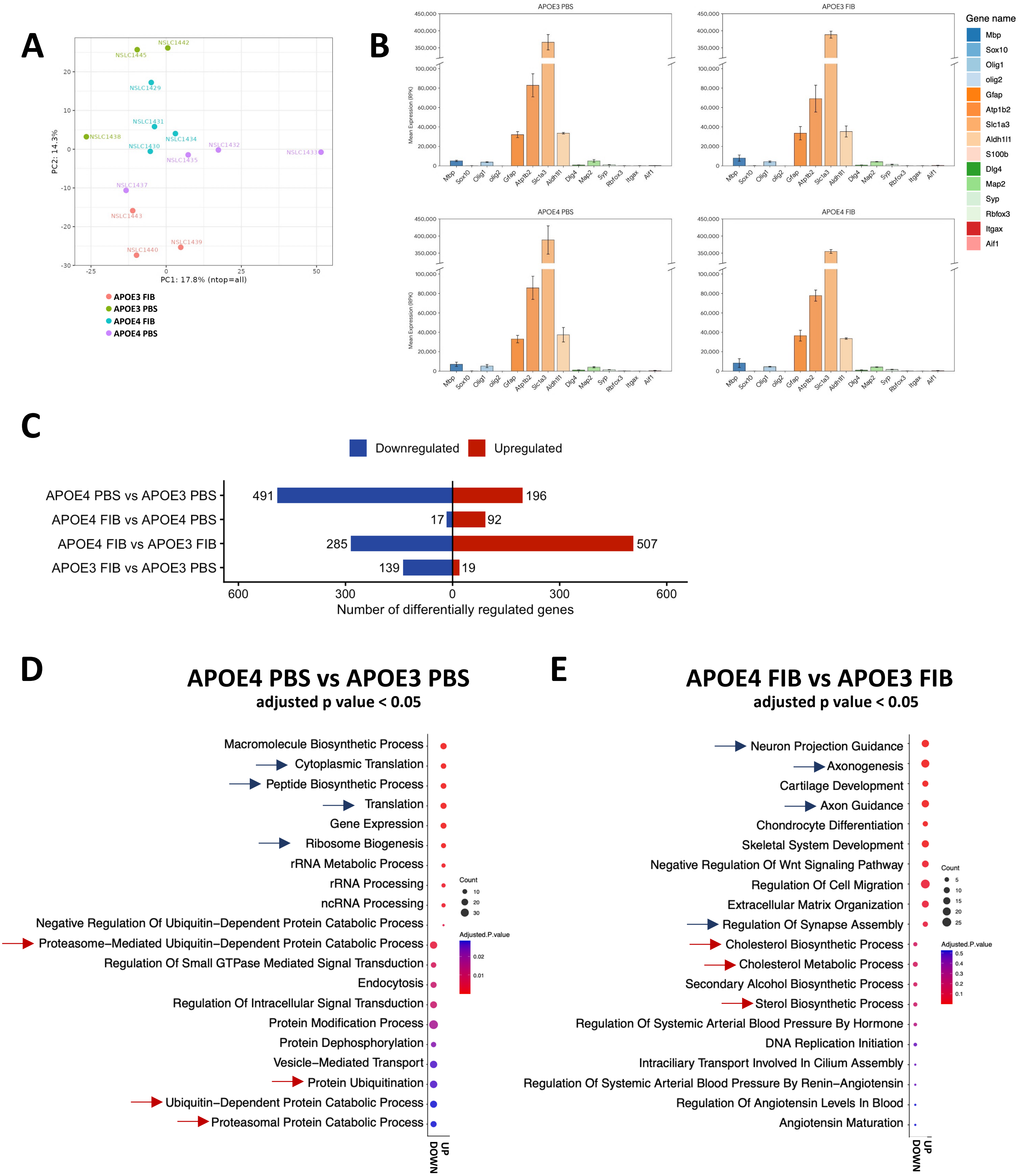


A
NSLC1442
NSLC1445
NSLC1429
NSLC1431
NSLC1438
NSLC1434
NSLC1430
NSLC1432
NSLC1435
NSLC1433
NSLC1437
NSLC1443
NSLC1439
NSLC1440
PC2: 14.3%
20
10
0
-10
-20
-30
-25
0
25
50
PC1: 17.8% (ntop=all)
APOE3 FIB
APOE3 PBS
APOE4 FIB
APOE4 PBS
B
APOE3 PBS
Mean Expression (RPK)
450,000
400,000
350,000
100,000
80,000
60,000
40,000
20,000
0
Mbp Sox10 Olig1 olig2 Gfap Atp1b2 Slc1a3 Aldh1l1 Dlg4 Map2 Syp Rbfox3 Itgax Aif1
APOE3 FIB
450,000
400,000
350,000
100,000
80,000
60,000
40,000
20,000
0
Mbp Sox10 Olig1 olig2 Gfap Atp1b2 Slc1a3 Aldh1l1 Dlg4 Map2 Syp Rbfox3 Itgax Aif1
APOE4 PBS
Mean Expression (RPK)
450,000
400,000
350,000
100,000
80,000
60,000
40,000
20,000
0
Mbp Sox10 Olig1 olig2 Gfap Atp1b2 Slc1a3 Aldh1l1 Dlg4 Map2 Syp Rbfox3 Itgax Aif1
APOE4 FIB
450,000
400,000
350,000
100,000
80,000
60,000
40,000
20,000
0
Mbp Sox10 Olig1 olig2 Gfap Atp1b2 Slc1a3 Aldh1l1 Dlg4 Map2 Syp Rbfox3 Itgax Aif1
Gene name
Mbp
Sox10
Olig1
olig2
Gfap
Atp1b2
Slc1a3
Aldh1l1
S100b
Dlg4
Map2
Syp
Rbfox3
Itgax
Aif1
C
Downregulated
Upregulated
APOE4 PBS vs APOE3 PBS 491 196
APOE4 FIB vs APOE4 PBS 17 92
APOE4 FIB vs APOE3 FIB 285 507
APOE3 FIB vs APOE3 PBS 139 19
600 300 0 300 600
Number of differentially regulated genes
D
APOE4 PBS vs APOE3 PBS
adjusted p value < 0.05
Macromolecule Biosynthetic Process
Cytoplasmic Translation
Peptide Biosynthetic Process
Translation
Gene Expression
Ribosome Biogenesis
rRNA Metabolic Process
rRNA Processing
ncRNA Processing
Negative Regulation Of Ubiquitin−Dependent Protein Catabolic Process
Proteasome−Mediated Ubiquitin−Dependent Protein Catabolic Process
Regulation Of Small GTPase Mediated Signal Transduction
Endocytosis
Regulation Of Intracellular Signal Transduction
Protein Modification Process
Protein Dephosphorylation
Vesicle−Mediated Transport
Protein Ubiquitination
Ubiquitin−Dependent Protein Catabolic Process
Proteasomal Protein Catabolic Process
DOWN
UP
Count
10
20
30
Adjusted.P.value
0.02
0.01
E
APOE4 FIB vs APOE3 FIB
adjusted p value < 0.05
Neuron Projection Guidance
Axonogenesis
Cartilage Development
Axon Guidance
Chondrocyte Differentiation
Skeletal System Development
Negative Regulation Of Wnt Signaling Pathway
Regulation Of Cell Migration
Extracellular Matrix Organization
Regulation Of Synapse Assembly
Cholesterol Biosynthetic Process
Cholesterol Metabolic Process
Secondary Alcohol Biosynthetic Process
Sterol Biosynthetic Process
Regulation Of Systemic Arterial Blood Pressure By Hormone
DNA Replication Initiation
Intraciliary Transport Involved In Cilium Assembly
Regulation Of Systemic Arterial Blood Pressure By Renin−Angiotensin
Regulation Of Angiotensin Levels In Blood
Angiotensin Maturation
DOWN
UP
Count
5
10
15
20
25
Adjusted.P.value
0.5
0.4
0.3
0.2
0.1

**Figure S6. Complementary analysis of transcriptomically dysregulated genes in hippocampal astrocytes from APOE3 and APOE4 mice following PBS or α-synuclein fibril injections.**

**(A)** PCA plot showing the distribution of astrocytic RNA-seq samples (n=3-4 per group). PCA was computed on variance stabilized data using the method proposed by Anders and Huber.

**(B)** Validation of astrocytic identity across experimental conditions. Expression levels (RPK; mean ± SD) of representative cell-type markers were assessed across RNA-seq samples (APOE3 PBS n = 3; APOE3 FIB n = 3; APOE4 PBS n = 4; APOE4 FIB n = 4). Astrocytic markers (*Gfap, Atp1b2, Slc1a3, Aldh1l1*; orange), oligodendrocyte/OPC markers (*Mbp, Sox10, Olig1, Olig2*; blue), neuronal markers (*Dlg4, Map2, Syp, Rbfox3*; green), and microglial markers (*Itgax, Aif1*; red) were evaluated. Strong astrocytic marker expression and minimal expression of other cell-type markers support high astrocytic purity across conditions. *Gfap, glial fibrillary acidic protein; Slc1a3, solute carrier family 1 member 3; Aldh1l1, aldehyde dehydrogenase 1 family member L1; Mbp, myelin basic protein; Sox10, SRY-related HMG-box 10; Olig1, oligodendrocyte transcription factor 1; Olig2, oligodendrocyte transcription factor 2; Dlg4, discs large MAGUK scaffold protein 4; Map2, microtubule-associated protein 2; Syp, synaptophysin; Rbfox3, RNA-binding Fox-1 homolog 3; Itgax, integrin subunit alpha X; Aif1, allograft inflammatory factor 1.*

**(C)** Diverging bar chart showing the number of differentially expressed genes in hippocampal astrocytes from APOE3 and APOE4 mice injected with PBS or α-synuclein FIB (adj. p value $<0.05$).

**(D)** GO:BP pathway analysis of downregulated (491) and upregulated (196) genes in hippocampal astrocytes from APOE4 PBS mice. Downregulated genes were predominantly enriched in ubiquitin-mediated proteolysis (red arrows), whereas upregulated genes were enriched in peptide biosynthetic processes, translation, and ribosome biogenesis (blue arrows). Adj. p value $< 0.05$.

**(E)** GO: BP pathway analysis of downregulated (285) and upregulated (507) genes in hippocampal astrocytes from APOE4 FIB mice. Downregulated pathways were predominantly associated with cholesterol-related processes (red arrows), whereas upregulated pathways included regulation of synapse assembly, axon guidance, and neuron projection guidance (blue arrows). Adj. p value $< 0.05$.

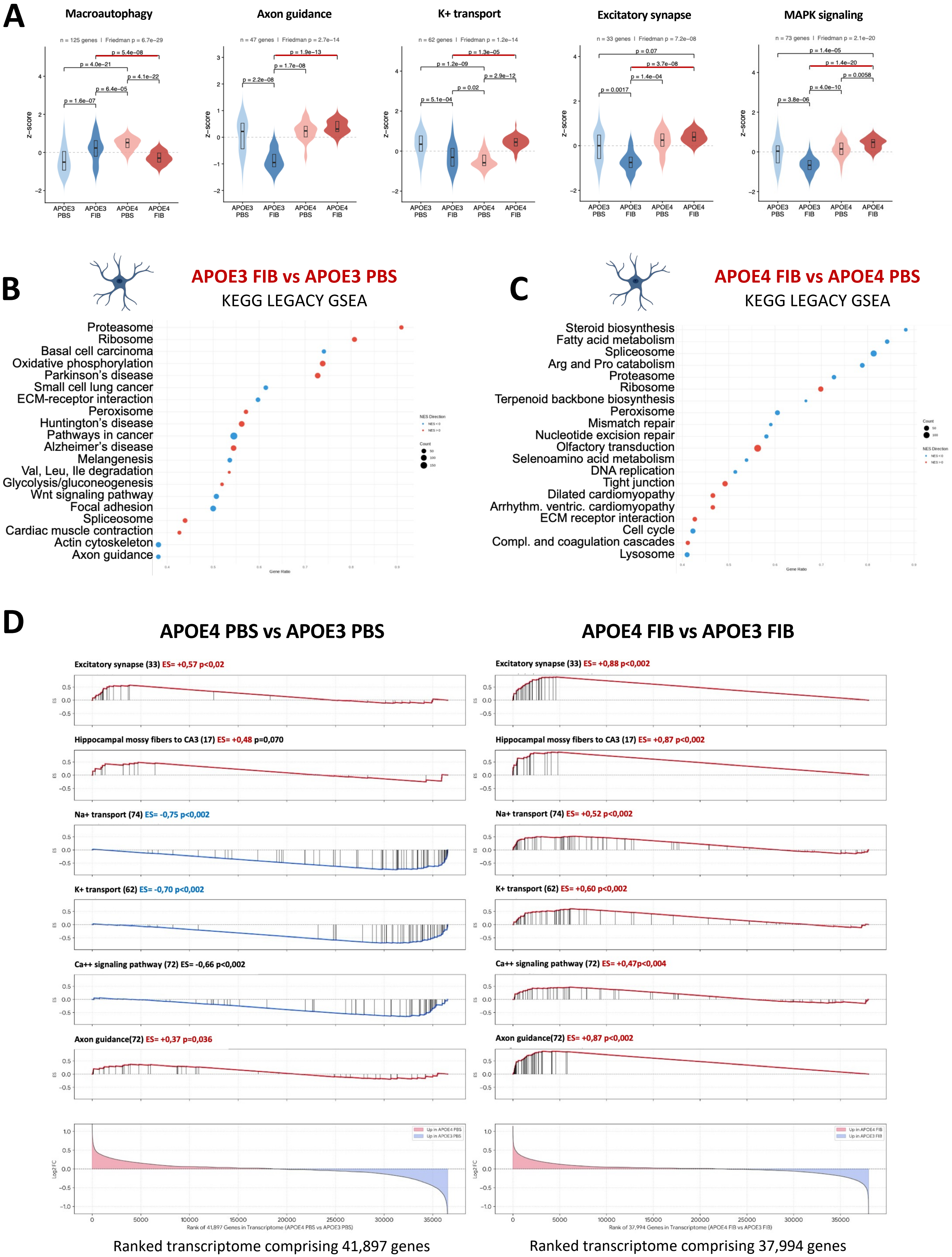

A
Macroautophagy
n = 125 genes | Friedman p = 6.7e−29
p = 5.4e−08
p = 4.0e−21
p = 4.1e−22
p = 6.4e−05
p = 1.6e−07
z−score
4
2
0
−2
APOE3 PBS
APOE3 FIB
APOE4 PBS
APOE4 FIB
Axon guidance
n = 47 genes | Friedman p = 2.7e−14
p = 1.9e−13
p = 1.7e−08
p = 2.2e−08
z−score
3
2
1
0
−1
−2
APOE3 PBS
APOE3 FIB
APOE4 PBS
APOE4 FIB
K+ transport
n = 62 genes | Friedman p = 1.2e−14
p = 1.3e−05
p = 1.2e−09
p = 2.9e−12
p = 0.02
p = 5.1e−04
z−score
4
2
0
−2
APOE3 PBS
APOE3 FIB
APOE4 PBS
APOE4 FIB
Excitatory synapse
n = 33 genes | Friedman p = 7.2e−08
p = 0.07
p = 3.7e−08
p = 1.4e−04
p = 0.0017
z−score
4
2
0
−2
APOE3 PBS
APOE3 FIB
APOE4 PBS
APOE4 FIB
MAPK signaling
n = 73 genes | Friedman p = 2.1e−20
p = 1.4e−05
p = 1.4e−20
p = 0.0058
p = 4.0e−10
p = 3.8e−06
z−score
4
2
0
−2
APOE3 PBS
APOE3 FIB
APOE4 PBS
APOE4 FIB
B
APOE3 FIB vs APOE3 PBS
KEGG LEGACY GSEA
Proteasome
Ribosome
Basal cell carcinoma
Oxidative phosphorylation
Parkinson’s disease
Small cell lung cancer
ECM-receptor interaction
Peroxisome
Huntington’s disease
Pathways in cancer
Alzheimer’s disease
Melangenesis
Val, Leu, Ile degradation
Glycolysis/gluconeogenesis
Wnt signaling pathway
Focal adhesion
Spliceosome
Cardiac muscle contraction
Actin cytoskeleton
Axon guidance
0.4 0.5 0.6 0.7 0.8 0.9
Gene Ratio
NES Direction
NES < 0
NES > 0
Count
50
100
150
C
APOE4 FIB vs APOE4 PBS
KEGG LEGACY GSEA
Steroid biosynthesis
Fatty acid metabolism
Spliceosome
Arg and Pro catabolism
Proteasome
Ribosome
Terpenoid backbone biosynthesis
Peroxisome
Mismatch repair
Nucleotide excision repair
Olfactory transduction
Selenoamino acid metabolism
DNA replication
Tight junction
Dilated cardiomyopathy
Arrhythm. ventric. cardiomyopathy
ECM receptor interaction
Cell cycle
Compl. and coagulation cascades
Lysosome
0.4 0.5 0.6 0.7 0.8 0.9
Gene Ratio
Count
50
100
NES Direction
NES < 0
NES > 0
D
APOE4 PBS vs APOE3 PBS
Excitatory synapse (33) ES= +0,57 p<0,02
ES 0.5 0.0 −0.5
Hippocampal mossy fibers to CA3 (17) ES= +0,48 p=0,070
ES 0.5 0.0 −0.5
Na+ transport (74) ES= -0,75 p<0,002
ES 0.5 0.0 −0.5
K+ transport (62) ES= -0,70 p<0,002
ES 0.5 0.0 −0.5
Ca++ signaling pathway (72) ES= -0,66 p<0,002
ES 0.5 0.0 −0.5
Axon guidance(72) ES= +0,37 p=0,036
ES 0.5 0.0 −0.5
Log2 FC 1.0 0.5 0.0 −0.5 −1.0
Up in APOE4 PBS
Up in APOE3 PBS
0 5000 10000 15000 20000 25000 30000 35000
Rank of 41,897 Genes in Transcriptome (APOE4 PBS vs APOE3 PBS)
Ranked transcriptome comprising 41,897 genes
APOE4 FIB vs APOE3 FIB
Excitatory synapse (33) ES= +0,88 p<0,002
ES 0.5 0.0 −0.5
Hippocampal mossy fibers to CA3 (17) ES= +0,87 p<0,002
ES 0.5 0.0 −0.5
Na+ transport (74) ES= +0,52 p<0,002
ES 0.5 0.0 −0.5
K+ transport (62) ES= +0,60 p<0,002
ES 0.5 0.0 −0.5
Ca++ signaling pathway (72) ES= +0,47p<0,004
ES 0.5 0.0 −0.5
Axon guidance(72) ES= +0,87 p<0,002
ES 0.5 0.0 −0.5
Log2 FC 1.0 0.5 0.0 −0.5 −1.0
Up in APOE4 FIB
Up in APOE3 FIB
0 5000 10000 15000 20000 25000 30000 35000
Rank of 37,994 Genes in Transcriptome (APOE4 FIB vs APOE3 FIB)
Ranked transcriptome comprising 37,994 genes

**Figure S7. Complementary analysis of transcriptomically dysregulated pathways in hippocampal astrocytes from APOE3 and APOE4 mice following PBS or α-synuclein fibril injection, using a preranked, threshold-independent GSEA approach.**

**(A)** Violin plots showing mean RNA-seq z-scores for genes belonging to pathways significantly enriched (GSEA) in astrocytes from APOE4 FIB mice. Z-scores across experimental groups were assessed using a Friedman test with Dunn's post-hoc test (Holm-corrected); adjusted p-values $\leq 0.1$ are shown.

**(B)** Top 20 significanty enriched terms identified by GSEA (KEGG_LEGACY) of RNA-seq data from hippocampal neurons of APOE3 FIB vs APOE3 PBS mice (Normalized Enrichment Score NES $\geq 1.6$, adjusted $P < 0.01$).

**(C)** Top 20 significanty enriched terms identified by GSEA (KEGG_LEGACY) of RNA-seq data from hippocampal neurons of APOE4 FIB vs APOE4 PBS mice (Normalized Enrichment Score NES $\geq 1.6$, adjusted $P < 0.01$).

**(D)** GSEA enrichment plots illustrating the expression profiles of several pathways associated with neuronal function and excitability when comparing APOE4 and APOE3 astrocytes under baseline (PBS) **(left panel)** and fibril (FIB) **(right panel)** conditions. Running enrichment scores (ES) are plotted along the ranked gene list, with vertical black bars marking the position of pathway-associated genes.

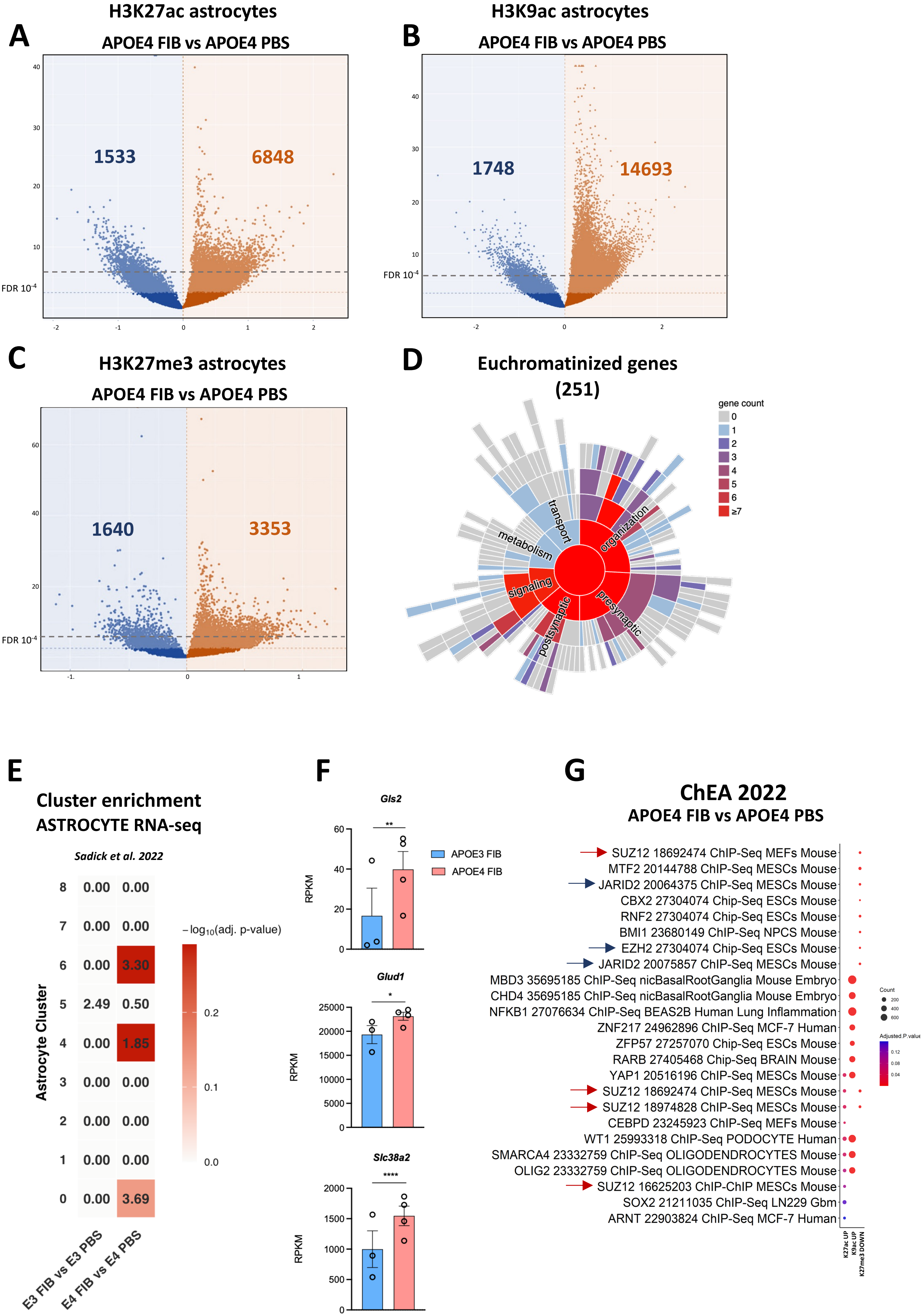

A
H3K27ac astrocytes
APOE4 FIB vs APOE4 PBS
1533
6848
FDR $10^{-4}$
40
30
20
10
-2
-1
0
1
2

B
H3K9ac astrocytes
APOE4 FIB vs APOE4 PBS
1748
14693
FDR $10^{-4}$
40
30
20
10
-2
0
2

C
H3K27me3 astrocytes
APOE4 FIB vs APOE4 PBS
1640
3353
FDR $10^{-4}$
60
40
20
-1.
0
1

D
Euchromatinized genes
(251)
transport
organization
metabolism
signaling
postsynaptic
presynaptic
gene count
0
1
2
3
4
5
6
≥7

E
Cluster enrichment
ASTROCYTE RNA-seq
Sadick et al. 2022
Astrocyte Cluster
8 0.00 0.00
7 0.00 0.00
6 0.00 3.30
5 2.49 0.50
4 0.00 1.85
3 0.00 0.00
2 0.00 0.00
1 0.00 0.00
0 0.00 3.69
E3 FIB vs E3 PBS
E4 FIB vs E4 PBS
$-\log_{10}$(adj. p-value)
0.2
0.1
0.0

F
Gls2
**
RPKM
60
40
20
0
APOE3 FIB
APOE4 FIB
Glud1
*
RPKM
25000
20000
15000
10000
5000
0
Slc38a2
****
RPKM
2000
1500
1000
500
0

G
ChEA 2022
APOE4 FIB vs APOE4 PBS
SUZ12 18692474 ChIP-Seq MEFs Mouse
MTF2 20144788 ChIP-Seq MESCs Mouse
JARID2 20064375 ChIP-Seq MESCs Mouse
CBX2 27304074 Chip-Seq ESCs Mouse
RNF2 27304074 Chip-Seq ESCs Mouse
BMI1 23680149 ChIP-Seq NPCS Mouse
EZH2 27304074 Chip-Seq ESCs Mouse
JARID2 20075857 ChIP-Seq MESCs Mouse
MBD3 35695185 ChIP-Seq nicBasalRootGanglia Mouse Embryo
CHD4 35695185 ChIP-Seq nicBasalRootGanglia Mouse Embryo
NFKB1 27076634 ChIP-Seq BEAS2B Human Lung Inflammation
ZNF217 24962896 ChIP-Seq MCF-7 Human
ZFP57 27257070 Chip-Seq ESCs Mouse
RARB 27405468 Chip-Seq BRAIN Mouse
YAP1 20516196 ChIP-Seq MESCs Mouse
SUZ12 18692474 ChIP-Seq MESCs Mouse
SUZ12 18974828 ChIP-Seq MESCs Mouse
CEBPD 23245923 ChIP-Seq MEFs Mouse
WT1 25993318 ChIP-Seq PODOCYTE Human
SMARCA4 23332759 ChIP-Seq OLIGODENDROCYTES Mouse
OLIG2 23332759 ChIP-Seq OLIGODENDROCYTES Mouse
SUZ12 16625203 ChIP-ChIP MESCs Mouse
SOX2 21211035 ChIP-Seq LN229 Gbm
ARNT 22903824 ChIP-Seq MCF-7 Human
K27ac UP
K9ac UP
K27me3 DOWN
Count
200
400
600
Adjusted.P.value
0.12
0.08
0.04

**Figure S8. Complementary epigenomic analyses of hippocampal astrocytes from APOE4 fibril injected mice.**

**(A)** Volcano plot showing H3K27ac-dysregulated genomic loci in astrocytes from APOE4 FIB mice (FDR $10^{-4}$; n=2 per group).

**(B)** Volcano plot showing H3K9ac-dysregulated genomic loci in astrocytes from APOE4 FIB mice (FDR $10^{-4}$; n=2 per group).

**(C)** Volcano plot showing H3K27me3-dysregulated genomic loci in astrocytes from APOE4 FIB mice (FDR $10^{-4}$; n=2 per group).

**(D)** Functional annotation of 251 H3K27ac/H3K9ac-enriched and H3K27me3-depleted genes in astrocytes from APOE4 FIB mice, SYNGO (GO: BP) showing strong relation to synaptic organization, signaling and synapse at large.

**(E)** Heatmap displaying enrichment significance for astrocyte subclusters (0–8) between upregulated genes in FIB injected animals and their respective APOE controls. Color intensity reflects statistical significance ($-\log_{10}$ adj. p value), while values represent Fold Enrichment. Data retrieved from Sadick et al., 2022 *(https://doi.org/10.1016/j.neuron.2022.03.008).*

**(F)** Expression levels (RPKM) of genes associated with glutamine-glutamate metabolism *(Gls2, Glud1, Slc38a2)* in hippocampal astrocytes from APOE3 and APOE4 mice injected with PBS or FIB. * $p \leq 0.05$; ** $p \leq 0.01$; **** $p \leq 0.0001$ Wald test on DESeq2 analysed NeuN+ RNA-seq data. *Gls2, Glutaminase 2; Glud1, glutamate dehydrogenase 1; Slc38a2, solute carrier family 38 member 2.*

**(G)** Transcription factor analysis (ChEA 2022) of H3K27ac- and H3K9ac-enriched and H3K27me3-depleted genes in astrocytes from APOE4 FIB mice. H3K27ac-enriched and H3K27me3-depleted genes were commonly associated with SUZ12 (red arrows), while H3K27me3-depleted genes were additionally associated with JARID2 and EZH2 (blue arrows).

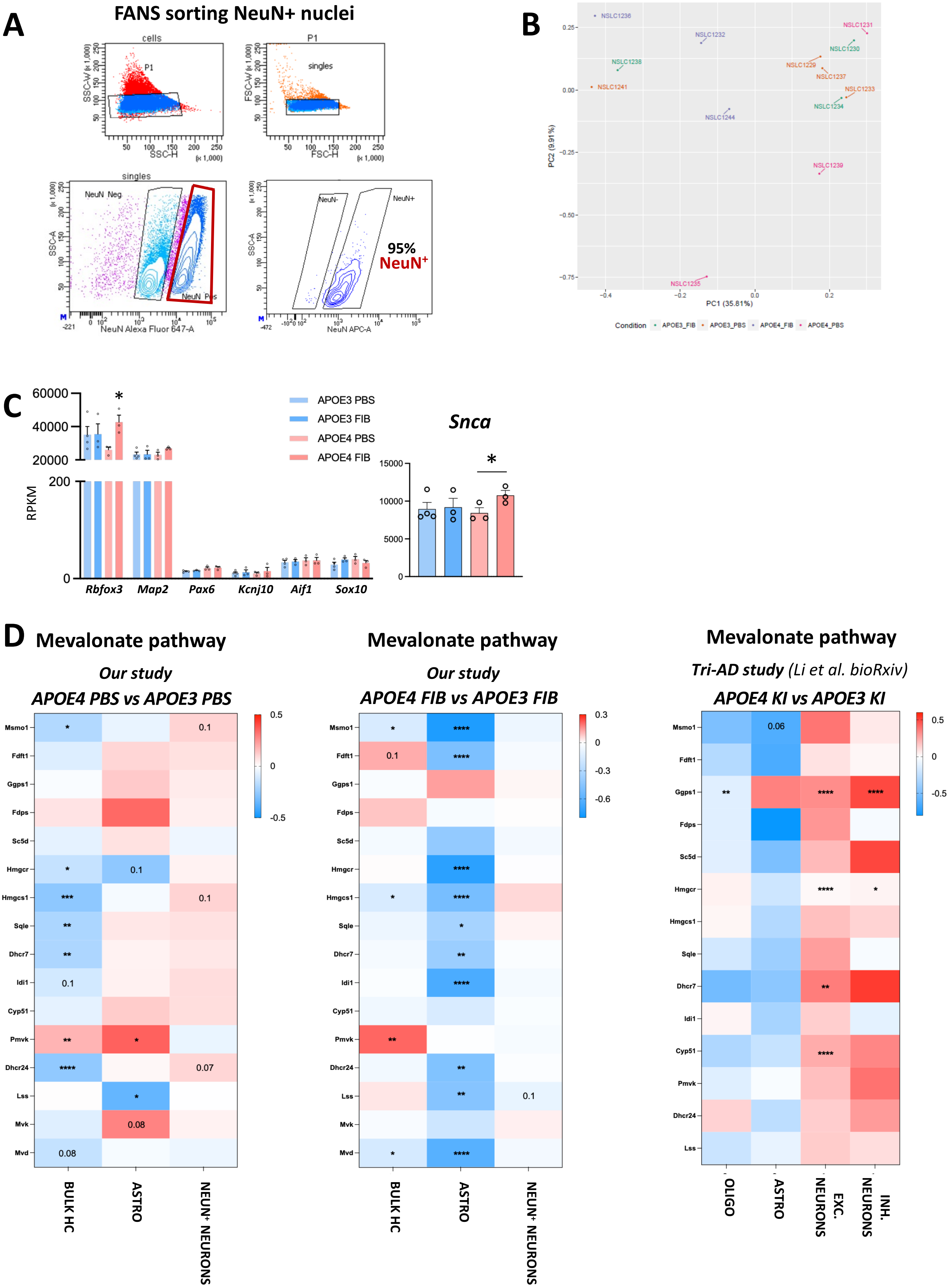

A
FANS sorting NeuN+ nuclei
cells
P1
SSC-W (x 1,000)
50 100 150 200 250
SSC-H
50 100 150 200 250
(x 1,000)
P1
singles
FSC-W (x 1,000)
50 100 150 200 250
FSC-H
50 100 150 200 250
(x 1,000)
singles
NeuN Neg
NeuN Pos
SSC-A (x 1,000)
50 100 150 200 250
M
-221
0 $10^2$ $10^3$ $10^4$ $10^5$
NeuN Alexa Fluor 647-A
NeuN-
NeuN+
95%
$NeuN^+$
SSC-A (x 1,000)
50 100 150 200 250
M
-472
$-10^2$ 0 $10^2$ $10^3$ $10^4$ $10^5$
NeuN APC-A
B
NSLC1236
NSLC1232
NSLC1231
NSLC1230
NSLC1238
NSLC1229
NSLC1237
NSLC1241
NSLC1233
NSLC1234
NSLC1244
NSLC1239
NSLC1235
PC2 (9.91%)
0.25
0.00
−0.25
−0.50
−0.75
PC1 (35.81%)
−0.4 −0.2 0.0 0.2
Condition APOE3_FIB APOE3_PBS APOE4_FIB APOE4_PBS
C
RPKM
60000
40000
20000
200
0
*
Rbfox3 Map2 Pax6 Kcnj10 Aif1 Sox10
APOE3 PBS
APOE3 FIB
APOE4 PBS
APOE4 FIB
Snca
15000
10000
5000
0
*
D
Mevalonate pathway
Our study
APOE4 PBS vs APOE3 PBS
Msmo1 * 0.1
Fdft1
Ggps1
Fdps
Sc5d
Hmgcr * 0.1
Hmgcs1 *** 0.1
Sqle **
Dhcr7 **
Idi1 0.1
Cyp51
Pmvk ** *
Dhcr24 **** 0.07
Lss *
Mvk 0.08
Mvd 0.08
BULK HC
ASTRO
$NEUN^+$ NEURONS
0.5
0
-0.5
Mevalonate pathway
Our study
APOE4 FIB vs APOE3 FIB
Msmo1 * ****
Fdft1 0.1 ****
Ggps1
Fdps
Sc5d
Hmgcr ****
Hmgcs1 * ****
Sqle *
Dhcr7 **
Idi1 ****
Cyp51
Pmvk **
Dhcr24 **
Lss ** 0.1
Mvk
Mvd * ****
BULK HC
ASTRO
$NEUN^+$ NEURONS
0.3
0
-0.3
-0.6
Mevalonate pathway
Tri-AD study (Li et al. bioRxiv)
APOE4 KI vs APOE3 KI
Msmo1 0.06
Fdft1
Ggps1 ** **** ****
Fdps
Sc5d
Hmgcr **** *
Hmgcs1
Sqle
Dhcr7 **
Idi1
Cyp51 ****
Pmvk
Dhcr24
Lss
OLIGO
ASTRO
EXC. NEURONS
INH. NEURONS
0.5
0
-0.5

**Figure S9. Quality control and additional mevalonate pathway signatures in FANS-NeuN$^+$ RNA-seq from APOE3 and APOE4 mice following PBS or α-synuclein fibril injection.**

**(A)** Flow cytometry report following FANS-sorting of hippocampal nuclei stained with anti-NeuN antibody. Initial gating using side scatter (SSC) height versus width (SSC-H vs SSC-W) of the detected pulse signal was used to separate events corresponding to nuclear populations. Second gating strategy using forward scatter (FSC) height versus width (SSC-H vs SSC-W) of the detected pulse signal was applied to separate singlet events from doublets or multiple nuclei. NeuN-positive and negative nuclei were separated using gating of NeuN channel signal (Alexa 647 FITC-A) versus side scatter area (SSC-A). Post-sorting analysis of purified NeuN+ populations is shown as a control for purity assessment of the sorted neuronal population. *NeuN; Anti-neuronal-nuclei antibody.*

**(B)** PCA plot showing the distribution of NeuN+ RNA-seq samples from APOE3 and APOE4 mice injected with PBS or FIB (APOE3 PBS $n = 4$; APOE3 FIB $n = 3$; APOE4 PBS $n = 3$; APOE4 FIB $n = 3$). PCA was computed on variance stabilized data using the method proposed by Anders and Huber.

**(C)** Validation of neuronal identity and α-synuclein expression in NeuN$^+$ RNA-seq. Expression levels (RPKM) of neuronal *(Rbfox3, Map2)*, neural stem cell *(Pax6)*, astrocytic *(Kcnj10)*, microglial *(Aif1)*, and oligodendrocytic *(Sox10)* markers measured by NeuN$^+$ RNA-seq in APOE3 and APOE4 mice following PBS or α-synuclein fibril injection. Transcriptional levels (RPKM) of *Snca* in hippocampal neurons. * $p \leq 0.05$ APOE4 FIB vs APOE4 PBS Wald test based on DESeq2 analysis of RNA-seq data. *Pax6, paired box 6; Kcnj10, potassium inwardly rectifying channel subfamily J member 10.*

**(D)** Heatmap showing RNA-seq–derived average log2FC values of mevalonate pathway gene expression across bulk HC, astrocytes (ASTRO) and NeuN+ neurons in APOE4 vs APOE3 animals injected with PBS **(left panel)** or FIB **(middle panel)**. Heatmap showing snRNA-seq–derived average log2FC values of mevalonate pathway gene expression across oligodendrocytes (OLIGO), astrocytes (ASTRO), excitatory neurons (EXC. NEURONS), and inhibitory neurons (INH. NEURONS) in the HC of 6-month-old male APOE4 KI mice compared to APOE3 KI controls **(right panel)**. Average log2FC scale is shown on the right (blue, downregulated; red, upregulated). *$p \leq 0.05$; ** $p \leq 0.01$; **** $p \leq 0.0001$ adjusted p value. Data retrieved from Li et al., bioRxiv *(https://doi.org/10.64898/2025.12.03.691944).*

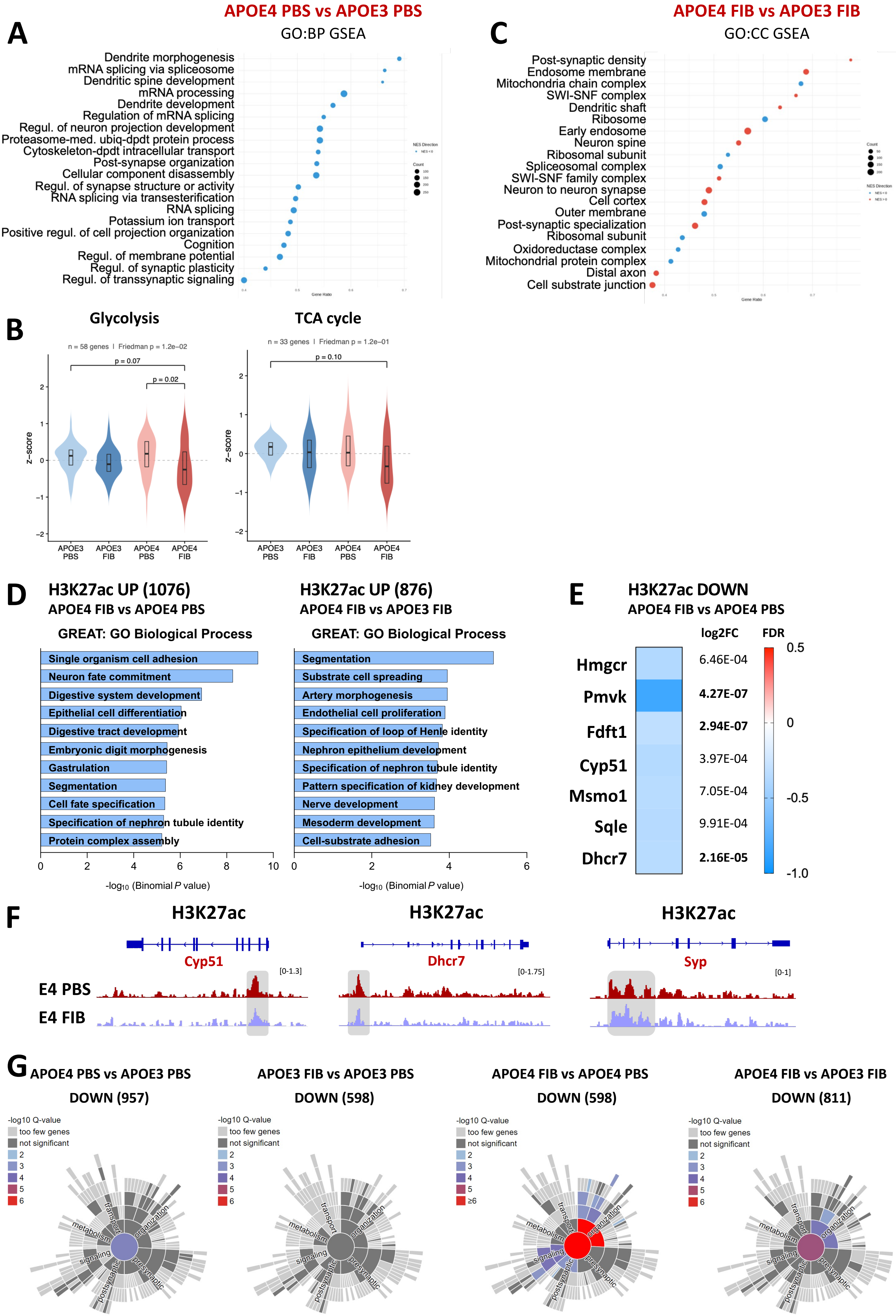

A
APOE4 PBS vs APOE3 PBS
GO:BP GSEA
Dendrite morphogenesis
mRNA splicing via spliceosome
Dendritic spine development
mRNA processing
Dendrite development
Regulation of mRNA splicing
Regul. of neuron projection development
Proteasome-med. ubiq-dpdt protein process
Cytoskeleton-dpdt intracellular transport
Post-synapse organization
Cellular component disassembly
Regul. of synapse structure or activity
RNA splicing via transesterification
RNA splicing
Potassium ion transport
Positive regul. of cell projection organization
Cognition
Regul. of membrane potential
Regul. of synaptic plasticity
Regul. of transsynaptic signaling
0.4 0.5 0.6 0.7
Gene Ratio
NES Direction
NES < 0
Count
100
150
200
250
C
APOE4 FIB vs APOE3 FIB
GO:CC GSEA
Post-synaptic density
Endosome membrane
Mitochondria chain complex
SWI-SNF complex
Dendritic shaft
Ribosome
Early endosome
Neuron spine
Ribosomal subunit
Spliceosomal complex
SWI-SNF family complex
Neuron to neuron synapse
Cell cortex
Outer membrane
Post-synaptic specialization
Ribosomal subunit
Oxidoreductase complex
Mitochondrial protein complex
Distal axon
Cell substrate junction
0.4 0.5 0.6 0.7
Gene Ratio
Count
50
100
150
200
NES Direction
NES < 0
NES > 0
B
Glycolysis
n = 58 genes | Friedman p = 1.2e−02
p = 0.07
p = 0.02
z−score
2
1
0
−1
−2
APOE3 PBS
APOE3 FIB
APOE4 PBS
APOE4 FIB
TCA cycle
n = 33 genes | Friedman p = 1.2e−01
p = 0.10
z−score
2
1
0
−1
−2
APOE3 PBS
APOE3 FIB
APOE4 PBS
APOE4 FIB
D
H3K27ac UP (1076)
APOE4 FIB vs APOE4 PBS
GREAT: GO Biological Process
Single organism cell adhesion
Neuron fate commitment
Digestive system development
Epithelial cell differentiation
Digestive tract development
Embryonic digit morphogenesis
Gastrulation
Segmentation
Cell fate specification
Specification of nephron tubule identity
Protein complex assembly
0 2 4 6 8 10
$-\log_{10}$ (Binomial $P$ value)
H3K27ac UP (876)
APOE4 FIB vs APOE3 FIB
GREAT: GO Biological Process
Segmentation
Substrate cell spreading
Artery morphogenesis
Endothelial cell proliferation
Specification of loop of Henle identity
Nephron epithelium development
Specification of nephron tubule identity
Pattern specification of kidney development
Nerve development
Mesoderm development
Cell-substrate adhesion
0 2 4 6
$-\log_{10}$ (Binomial $P$ value)
E
H3K27ac DOWN
APOE4 FIB vs APOE4 PBS
log2FC FDR
Hmgcr 6.46E-04
Pmvk 4.27E-07
Fdft1 2.94E-07
Cyp51 3.97E-04
Msmo1 7.05E-04
Sqle 9.91E-04
Dhcr7 2.16E-05
0.5
0
-0.5
-1.0
F
H3K27ac
Cyp51
[0-1.3]
H3K27ac
Dhcr7
[0-1.75]
H3K27ac
Syp
[0-1]
E4 PBS
E4 FIB
G
APOE4 PBS vs APOE3 PBS
DOWN (957)
-log10 Q-value
too few genes
not significant
2
3
4
5
6
transport
organization
metabolism
signaling
postsynaptic
presynaptic
APOE3 FIB vs APOE3 PBS
DOWN (598)
-log10 Q-value
too few genes
not significant
2
3
4
5
6
transport
organization
metabolism
signaling
postsynaptic
presynaptic
APOE4 FIB vs APOE4 PBS
DOWN (598)
-log10 Q-value
too few genes
not significant
2
3
4
5
≥6
transport
organization
metabolism
signaling
postsynaptic
presynaptic
APOE4 FIB vs APOE3 FIB
DOWN (811)
-log10 Q-value
too few genes
not significant
2
3
4
5
6
transport
organization
metabolism
signaling
postsynaptic
presynaptic

### Figure S10. Complementary analyses of neuron-specific transcriptome and epigenome.

**(A)** Top 20 significanty enriched terms identified by GSEA (KEGG_LEGACY) of RNA-seq data from hippocampal neurons of APOE4 PBS vs APOE3 PBS mice (Normalized Enrichment Score NES ≥ 1.6, adjusted P < 0.01).

**(B)** Violin plot of NeuN+ RNA-seq mean z-score values of 58 genes defining glycolysis (KEGG; **left panel**) and 33 genes defining the TCA cycle (KEGG; **right panel**) in APOE3 and APOE4 mice injected with PBS or FIB. Friedman test with Dunn's post-hoc test (Holm-corrected); adjusted p-values ≤ 0.1 are shown.

**(C)** Top 20 significanty enriched terms identified by GSEA (KEGG_LEGACY) of RNA-seq data from hippocampal neurons of APOE4 FIB vs APOE3 FIB mice (Normalized Enrichment Score NES ≥ 1.6, adjusted P < 0.01).

**(D)** **Left panel:** GO BP (GREAT) associated with H3K27ac-enriched genomic regions in hippocampal neurons from APOE4 FIB (vs APOE4 PBS) mice (FDR $10^{-4}$) revealed a developmental signature. **Right panel:** GO BP (GREAT) associated with H3K27ac-enriched genomic regions in hippocampal neurons from APOE4 FIB (vs APOE3 FIB) mice (FDR $10^{-4}$) revealed a developmental signature.

**(E)** Heatmap of $\log_2$FC and FDR values for H3K27ac-depleted mevalonate pathway genes in neurons from APOE4 FIB (vs APOE4 PBS) mice. FDR $<10^{-4}$ in bold. Log2FC scale is shown on the right.

**(F)** IGV genome browser tracks of representative H3K27ac profiles of mevalonate pathway genes in hippocampal neurons from APOE4 mice injected with PBS or fibrils. The corresponding genomic regions for *Cyp51* and *Dhcr7*, representing mevalonate-related genes, and *Syp*, used as a neuronal reference gene, are shown. *Syp; synaptophysin.*

**(G)** Functional annotation (GO BP SYNGO) of H3K27-depleted genomic regions in neurons across the indicated comparisons.

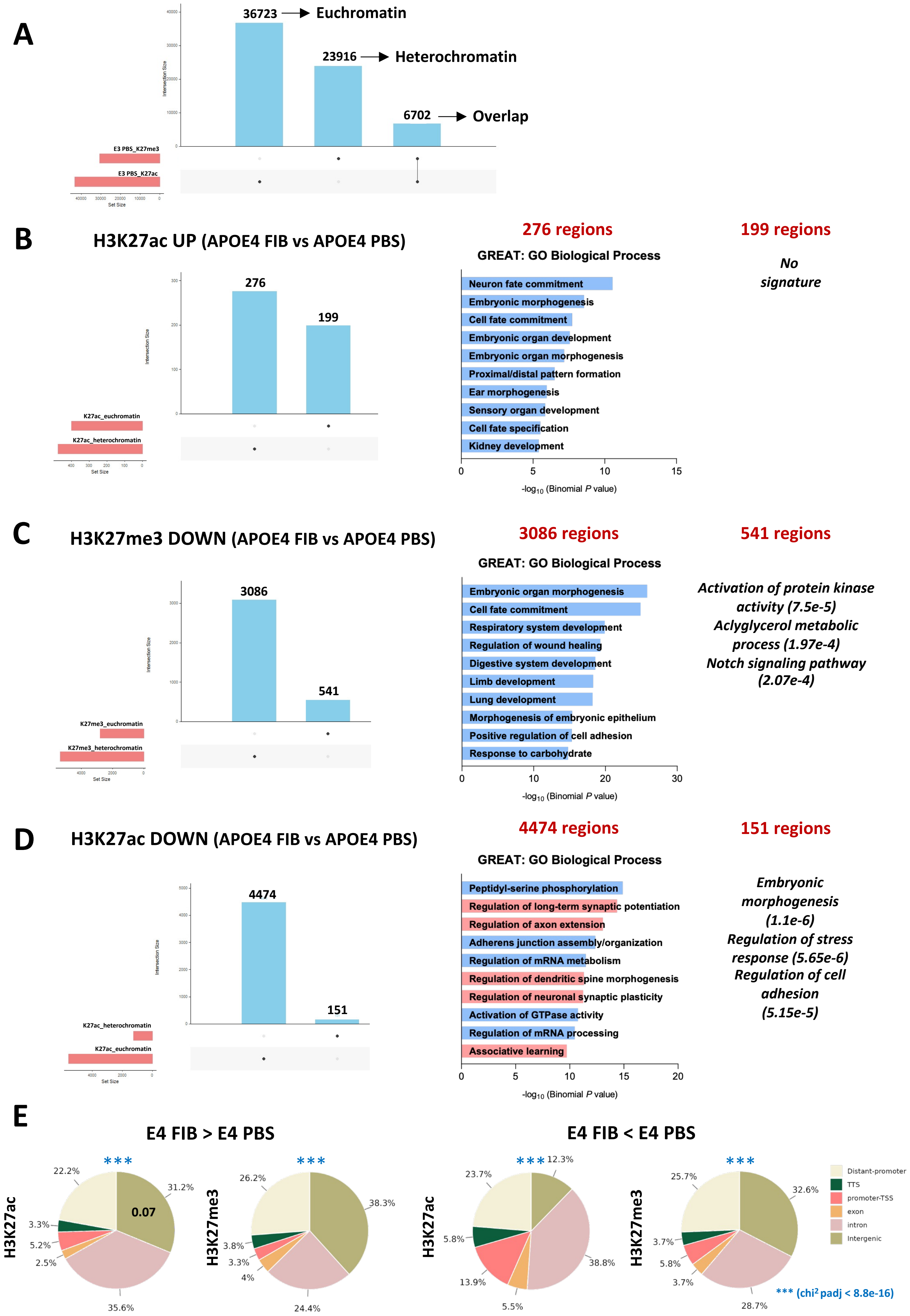

A
36723 → Euchromatin
23916 → Heterochromatin
6702 → Overlap
Intersection Size
40000
30000
20000
10000
0
E3 PBS_K27me3
E3 PBS_K27ac
40000 30000 20000 10000 0
Set Size

B
H3K27ac UP (APOE4 FIB vs APOE4 PBS)
276
199
Intersection Size
300
200
100
0
K27ac_euchromatin
K27ac_heterochromatin
400 300 200 100 0
Set Size
276 regions
GREAT: GO Biological Process
Neuron fate commitment
Embryonic morphogenesis
Cell fate commitment
Embryonic organ development
Embryonic organ morphogenesis
Proximal/distal pattern formation
Ear morphogenesis
Sensory organ development
Cell fate specification
Kidney development
0 5 10 15
$-\log_{10}$ (Binomial *P* value)
199 regions
No signature

C
H3K27me3 DOWN (APOE4 FIB vs APOE4 PBS)
3086
541
Intersection Size
3000
2000
1000
0
K27me3_euchromatin
K27me3_heterochromatin
4000 2000 0
Set Size
3086 regions
GREAT: GO Biological Process
Embryonic organ morphogenesis
Cell fate commitment
Respiratory system development
Regulation of wound healing
Digestive system development
Limb development
Lung development
Morphogenesis of embryonic epithelium
Positive regulation of cell adhesion
Response to carbohydrate
0 10 20 30
$-\log_{10}$ (Binomial *P* value)
541 regions
Activation of protein kinase activity (7.5e-5)
Aclyglycerol metabolic process (1.97e-4)
Notch signaling pathway (2.07e-4)

D
H3K27ac DOWN (APOE4 FIB vs APOE4 PBS)
4474
151
Intersection Size
5000
4000
3000
2000
1000
0
K27ac_heterochromatin
K27ac_euchromatin
4000 2000 0
Set Size
4474 regions
GREAT: GO Biological Process
Peptidyl-serine phosphorylation
Regulation of long-term synaptic potentiation
Regulation of axon extension
Adherens junction assembly/organization
Regulation of mRNA metabolism
Regulation of dendritic spine morphogenesis
Regulation of neuronal synaptic plasticity
Activation of GTPase activity
Regulation of mRNA processing
Associative learning
0 5 10 15 20
$-\log_{10}$ (Binomial *P* value)
151 regions
Embryonic morphogenesis (1.1e-6)
Regulation of stress response (5.65e-6)
Regulation of cell adhesion (5.15e-5)

E
E4 FIB > E4 PBS
H3K27ac
***
22.2%
31.2%
0.07
3.3%
5.2%
2.5%
35.6%
H3K27me3
***
26.2%
38.3%
3.8%
3.3%
4%
24.4%
E4 FIB < E4 PBS
H3K27ac
***
23.7%
12.3%
5.8%
13.9%
5.5%
38.8%
H3K27me3
***
25.7%
32.6%
3.7%
5.8%
3.7%
28.7%
Distant-promoter
TTS
promoter-TSS
exon
intron
Intergenic
*** ($chi^2$ padj < 8.8e-16)

**Figure S11. Loss of epigenomic integrity and increased heterochromatin accessibility at developmental genes in hippocampal neurons of APOE4 FIB mice.**

**(A)** UpSet plot of unique and intersecting genomic regions between total H3K27ac and H3K27me3 peaks called in APOE3 PBS (control) mice. Genomic regions unique to H3K27ac peaks were designated as euchromatin, whereas those unique to H3K27me3 peaks were designated as heterochromatin.

**(B)** UpSet plot of genomic regions associated with H3K27ac-enrichment in neurons of APOE4 FIB mice in the euchromatin (199) and heterochromatin (276). GO BP (GREAT) associated with H3K27ac-enriched genomic regions in the heterochromatin reveal a developmental signature.

**(C)** UpSet plot of genomic regions associated with H3K27me3-depletion in neurons from APOE4 FIB mice in the euchromatin (541) and heterochromatin (3086). GO BP (GREAT) associated with H3K27me3-depleted genomic regions in the heterochromatin reveal a developmental signature, while those in the euchromatin reveal association to protein kinase activity, acylglycerol metabolic process and Notch signaling.

**(D)** UpSet plot of genomic regions associated with H3K27ac-depletion in neurons from APOE4 FIB mice in the euchromatin (4474) and heterochromatin (151). GO BP (GREAT) associated with H3K27ac-depleted genomic regions in euchromatin highlight neuronal function-related pathways (red bars), while those in the heterochromatin reveal association to embryonic morphogenesis, regulation of stress and cell adhesion.

**(E)** Genomic distribution of H3K27ac- and H3K27me3-enriched **(left panel)** and depleted **(right panel)** regions in neurons from APOE4 FIB vs APOE4 PBS mice, compared to the distribution of the unchanged H3K27ac or H3K27me3-associated regions. A significant chi-square result indicates that the global genomic distribution is significantly different from the distribution observed for unchanged regions. H3K27ac enrichment in intergenic regions showed a trend towards significance ($p = 0.07$).

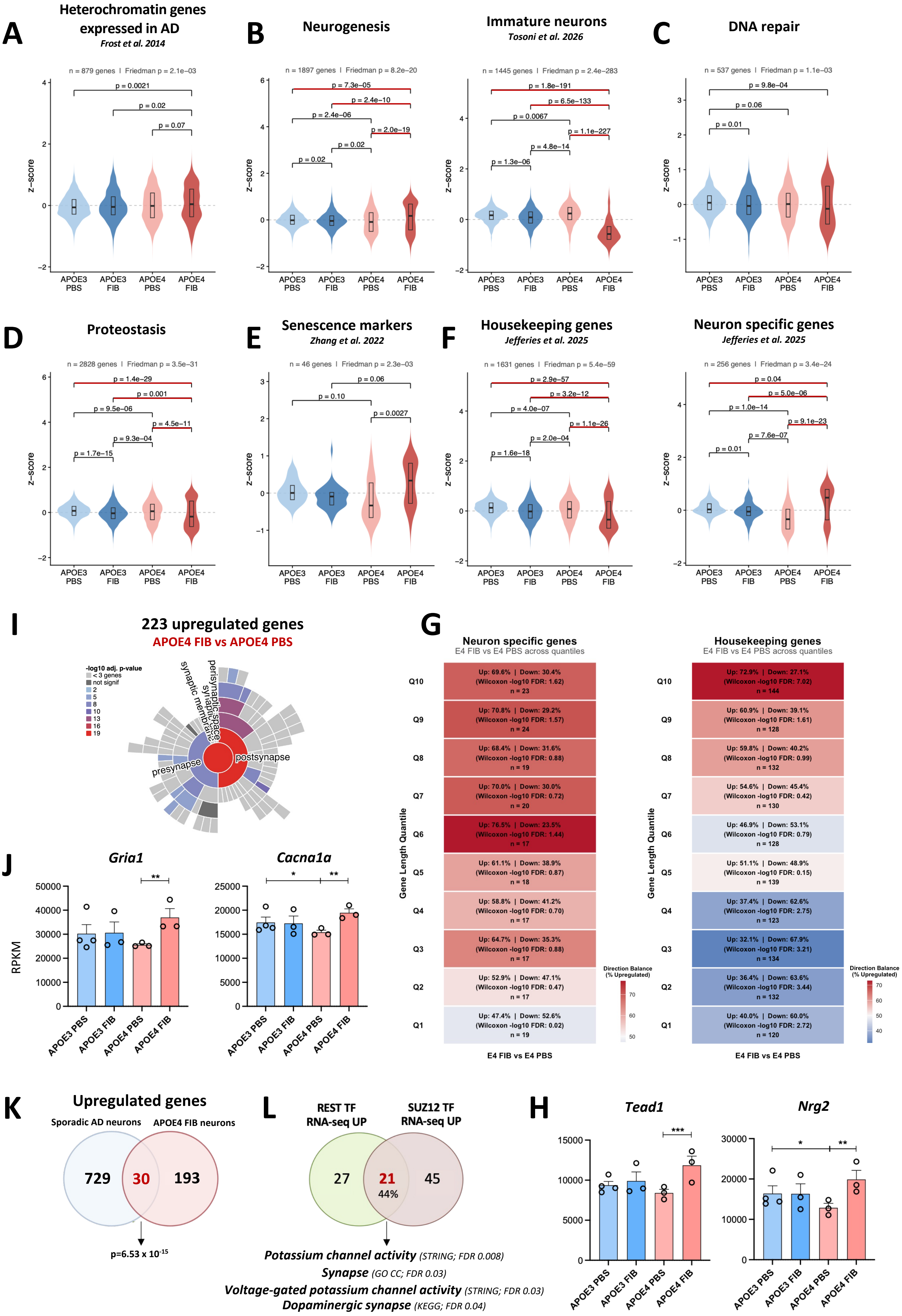

A
Heterochromatin genes expressed in AD
Frost et al. 2014
n = 879 genes | Friedman p = 2.1e−03
p = 0.0021
p = 0.02
p = 0.07
z−score
4
2
0
−2
APOE3 PBS
APOE3 FIB
APOE4 PBS
APOE4 FIB

B
Neurogenesis
n = 1897 genes | Friedman p = 8.2e−20
p = 7.3e−05
p = 2.4e−10
p = 2.4e−06
p = 2.0e−19
p = 0.02
p = 0.02
z−score
6
4
2
0
−2
APOE3 PBS
APOE3 FIB
APOE4 PBS
APOE4 FIB

Immature neurons
Tosoni et al. 2026
n = 1445 genes | Friedman p = 2.4e−283
p = 1.8e−191
p = 6.5e−133
p = 0.0067
p = 1.1e−227
p = 4.8e−14
p = 1.3e−06
z−score
4
2
0
−2
APOE3 PBS
APOE3 FIB
APOE4 PBS
APOE4 FIB

C
DNA repair
n = 537 genes | Friedman p = 1.1e−03
p = 9.8e−04
p = 0.06
p = 0.01
z−score
3
2
1
0
−1
APOE3 PBS
APOE3 FIB
APOE4 PBS
APOE4 FIB

D
Proteostasis
n = 2828 genes | Friedman p = 3.5e−31
p = 1.4e−29
p = 0.001
p = 9.5e−06
p = 4.5e−11
p = 9.3e−04
p = 1.7e−15
z−score
6
4
2
0
−2
APOE3 PBS
APOE3 FIB
APOE4 PBS
APOE4 FIB

E
Senescence markers
Zhang et al. 2022
n = 46 genes | Friedman p = 2.3e−03
p = 0.06
p = 0.10
p = 0.0027
z−score
3
2
1
0
−1
APOE3 PBS
APOE3 FIB
APOE4 PBS
APOE4 FIB

F
Housekeeping genes
Jefferies et al. 2025
n = 1631 genes | Friedman p = 5.4e−59
p = 2.9e−57
p = 3.2e−12
p = 4.0e−07
p = 1.1e−26
p = 2.0e−04
p = 1.6e−18
z−score
4
2
0
−2
APOE3 PBS
APOE3 FIB
APOE4 PBS
APOE4 FIB

Neuron specific genes
Jefferies et al. 2025
n = 256 genes | Friedman p = 3.4e−24
p = 0.04
p = 5.0e−06
p = 1.0e−14
p = 9.1e−23
p = 7.6e−07
p = 0.01
z−score
4
2
0
−2
APOE3 PBS
APOE3 FIB
APOE4 PBS
APOE4 FIB

I
223 upregulated genes
APOE4 FIB vs APOE4 PBS
-log10 adj. p-value
< 3 genes
not signif
2
5
8
10
13
16
19
perisynaptic space
synaptic cleft
synaptic membrane
presynapse
postsynapse

G
Neuron specific genes
E4 FIB vs E4 PBS across quantiles
Gene Length Quantile
Q10 Up: 69.6% | Down: 30.4% (Wilcoxon -log10 FDR: 1.62) n = 23
Q9 Up: 70.8% | Down: 29.2% (Wilcoxon -log10 FDR: 1.57) n = 24
Q8 Up: 68.4% | Down: 31.6% (Wilcoxon -log10 FDR: 0.88) n = 19
Q7 Up: 70.0% | Down: 30.0% (Wilcoxon -log10 FDR: 0.72) n = 20
Q6 Up: 76.5% | Down: 23.5% (Wilcoxon -log10 FDR: 1.44) n = 17
Q5 Up: 61.1% | Down: 38.9% (Wilcoxon -log10 FDR: 0.87) n = 18
Q4 Up: 58.8% | Down: 41.2% (Wilcoxon -log10 FDR: 0.70) n = 17
Q3 Up: 64.7% | Down: 35.3% (Wilcoxon -log10 FDR: 0.88) n = 17
Q2 Up: 52.9% | Down: 47.1% (Wilcoxon -log10 FDR: 0.47) n = 17
Q1 Up: 47.4% | Down: 52.6% (Wilcoxon -log10 FDR: 0.02) n = 19
E4 FIB vs E4 PBS
Direction Balance (% Upregulated)
70
60
50

Housekeeping genes
E4 FIB vs E4 PBS across quantiles
Gene Length Quantile
Q10 Up: 72.9% | Down: 27.1% (Wilcoxon -log10 FDR: 7.02) n = 144
Q9 Up: 60.9% | Down: 39.1% (Wilcoxon -log10 FDR: 1.61) n = 128
Q8 Up: 59.8% | Down: 40.2% (Wilcoxon -log10 FDR: 0.99) n = 132
Q7 Up: 54.6% | Down: 45.4% (Wilcoxon -log10 FDR: 0.42) n = 130
Q6 Up: 46.9% | Down: 53.1% (Wilcoxon -log10 FDR: 0.79) n = 128
Q5 Up: 51.1% | Down: 48.9% (Wilcoxon -log10 FDR: 0.15) n = 139
Q4 Up: 37.4% | Down: 62.6% (Wilcoxon -log10 FDR: 2.75) n = 123
Q3 Up: 32.1% | Down: 67.9% (Wilcoxon -log10 FDR: 3.21) n = 134
Q2 Up: 36.4% | Down: 63.6% (Wilcoxon -log10 FDR: 3.44) n = 132
Q1 Up: 40.0% | Down: 60.0% (Wilcoxon -log10 FDR: 2.72) n = 120
E4 FIB vs E4 PBS
Direction Balance (% Upregulated)
70
60
50
40

J
Gria1
**
RPKM
50000
40000
30000
20000
10000
0
APOE3 PBS
APOE3 FIB
APOE4 PBS
APOE4 FIB

Cacna1a
*
**
25000
20000
15000
10000
5000
0
APOE3 PBS
APOE3 FIB
APOE4 PBS
APOE4 FIB

K
Upregulated genes
Sporadic AD neurons
APOE4 FIB neurons
729
30
193
$p=6.53 \times 10^{-15}$

L
REST TF RNA-seq UP
SUZ12 TF RNA-seq UP
27
21
44%
45
Potassium channel activity (STRING; FDR 0.008)
Synapse (GO CC; FDR 0.03)
Voltage-gated potassium channel activity (STRING; FDR 0.03)
Dopaminergic synapse (KEGG; FDR 0.04)

H
Tead1
***
15000
10000
5000
0
APOE3 PBS
APOE3 FIB
APOE4 PBS
APOE4 FIB

Nrg2
*
**
30000
20000
10000
0
APOE3 PBS
APOE3 FIB
APOE4 PBS
APOE4 FIB

### Figure S12. Transcriptomic profile of hippocampal neurons from APOE4 FIB mice.

**(A)** Violin plot of mean RNA-seq z-score values for 879 genes from *Frost et al. 2014* in neurons from APOE3 and APOE4 mice injected with PBS or FIB. Friedman test with Dunn's post-hoc test (Holm-corrected); adjusted p-values $\leq 0.1$ are shown.

**(B)** Violin plot of the mean RNA-seq z-score values of genes defining neurogenesis **(**GO BP, **left panel**) and immature hippocampal neurons (*Tonsoni et al. 2026*; **right panel**) in neurons from APOE3 and APOE4 mice injected with PBS or FIB. Friedman test with Dunn's post-hoc test (Holm-corrected); adjusted p-values $\leq 0.1$ are shown.

**(C)** Violin plot of mean RNA-seq z-score values of genes defining DNA-repair (GO BP) in neurons from APOE3 and APOE4 mice injected with PBS or FIB. Friedman test with Dunn's post-hoc test (Holm-corrected); adjusted p-values $\leq 0.1$ are shown.

**(D)** Violin plot of mean RNA-seq z-score values of genes defining proteostasis (Proteostasis Consortium) in neurons from APOE3 and APOE4 mice injected with PBS or FIB. Friedman test with Dunn's post-hoc test (Holm-corrected); adjusted p-values $\leq 0.1$ are shown.

**(E)** Violin plot of mean RNA-seq z-score values of 46 marker genes associated with senescence-associated secretory phenotype (*Zhang et al. 2022)* in neurons from APOE3 and APOE4 mice injected with PBS or FIB. Friedman test with Dunn's post-hoc test (Holm-corrected); adjusted p-values $\leq 0.1$ are shown.

**(F)** Violin plot of mean RNA-seq z-score values of housekeeping **(left panel)** and neuron specific **(right panel)** genes (*Jefferies et al. 2025)* in neurons from APOE3 and APOE4 mice injected with PBS or FIB. Friedman test with Dunn's post-hoc test (Holm-corrected); adjusted p-values $\leq 0.1$ are shown.

**(G)** Differential expression of neuron specific and housekeeping genes across length quantiles in neurons from APOE4 PBS and FIB mice. Each tile displays the percentage of up- and downregulated genes, the Wilcoxon $-\log_{10}$FDR value and gene count (n) from Q1 (shortest) to Q10 (longest). Color intensity represents the direction balance of upregulation. Data retrieved from Jeffries et al., 2025 (*https://doi.org/10.1038/s41586-025-09435-8*).

**(H)** Expression levels (RPKM) of representative genes associated with developmental processes *(Tead1, Nrg2)* in hippocampal neurons from APOE3 and APOE4 mice injected with PBS or FIB. * $p \leq 0.05$; ** $p \leq 0.01$; *** $p \leq 0.001$ Wald test on DESeq2 analysed NeuN+ RNA-seq data. *Tead1, TEA domain transcription factor 1; Nrg2, neuregulin 2.*

**(I)** Functional annotation of 223 upregulated genes in neurons from APOE4 FIB (vs APOE4 PBS) mice (SYNGO; GO CC) show a pronounced signature related to postsynapse.

**(J)** Expression levels (RPKM) of representative genes associated with excitability *(Gria, Cacna1a)* in hippocampal neurons from APOE3 and APOE4 mice injected with PBS or FIB show. * $p \leq 0.05$; ** $p \leq 0.01$; Wald test on DESeq2 analysed NeuN+ RNA-seq data. *Gria1, Glutamate ionotropic receptor AMPA type subunit 1; Cacna1a, Calcium voltage-gated channel subunit alpha1 A.*

**(K)** Venn diagram illustrating the overlap of upregulated genes in sporadic AD neurons (vs control) from *Meyer et al. 2019* and APOE4 FIB neurons (vs APOE4 PBS). Significance was determined by hypergeometric test.

**(L)** Overlap between REST- and SUZ12-associated genes upregulated in APOE4 FIB neurons.
